# BAR502 Biotransformation and Six-Month Oral Toxicity and Toxicokinetic in Wistar Rats and Beagle Dogs

**DOI:** 10.64898/2026.11.30.770163

**Authors:** Angela Zampella, Pasquale Rapacciuolo, Chiara Cassiano, Valentina Sepe, Maria Chiara Monti, Stefano Fiorucci

## Abstract

Long-term development of BAR502, a dual agonist of the Farnesoid X receptor (FXR) and G protein-coupled bile acid receptor 1 (GPBAR1), requires characterization of systemic exposure and target-organ toxicity. Biotransformation of BAR502 was thoroughly investigated using human liver microsomes and S9 fractions, synthetic reference compounds, and exploratory mouse and rat plasma profiling. BAR505 (M1), formed by oxidation of the terminal alcohol to carboxylic acid, was identified as the major circulating oxidation product that retained activity at both receptors. Systemic exposure and target-organ toxicity were characterized in Wistar rats and Beagle dogs, the main species used in nonclinical safety assessment studies, in a 180-day oral consecutive treatment. Wistar rats received BAR502 at 25, 50, or 100 mg/kg/day and Beagle dogs at 10, 30, or 100 mg/kg/day by oral gavage both for 180 days, followed by a 28-day recovery period in vehicle control and high-dose groups. Validated liquid chromatography-tandem mass spectrometry methods quantified both analytes in the repeat-dose studies. BAR505 exposure exceeded parent exposure in both species and increased after repeated dosing in dogs, most prominently in high-dose males. In rats, renal tubular casts and basophilic tubules increased in incidence and/or severity at 50 and 100 mg/kg/day and remained evident after recovery at 100 mg/kg/day. Hepatocellular vacuolation occurred in high-dose female rats at the end of treatment. Clinical pathology showed no treatment-related changes in either species. Dogs showed no adverse treatment-related findings. The no-observed-adverse-effect levels (NOAEL) were 25 mg/kg/day in rats and 100 mg/kg/day in dogs, corresponding to the highest dose tested in dogs. These studies characterize the species-specific organ findings and show how measurement of both parent and metabolite informs the interpretation of long-term exposure during nonclinical safety assessment.

**GRAPHICAL ABSTRACT:** 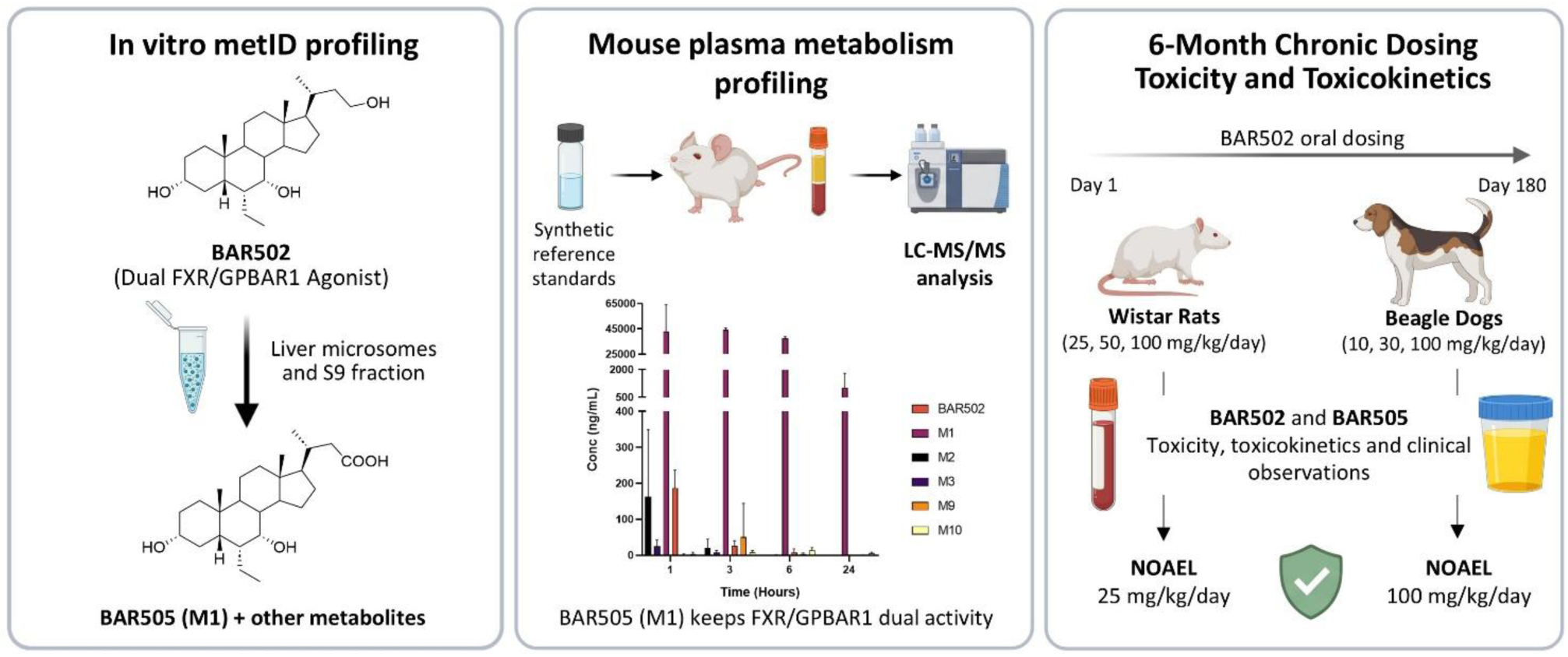

## 1. Introduction

Metabolic dysfunction-associated steatosis liver disease (MASLD), formerly termed non-alcoholic fatty liver disease (NAFLD), is closely associated with obesity, type 2 diabetes and metabolic syndrome and affects approximately 30% of the global adult population (Younossi et al. 2021; Le et al. 2022; Rinella et al. 2023). Its spectrum ranges from isolated steatosis to metabolic dysfunction-associated steatohepatitis (MASH), previously known as non-alcoholic steatohepatitis (NASH), which may progress to fibrosis, cirrhosis and hepatocellular carcinoma (Younossi et al. 2019; Raza 2021). Recent therapeutic advances include the FDA accelerated approvals of resmetirom, a selective thyroid hormone receptor-β agonist, in 2024 (Harrison et al. 2024), and semaglutide, a glucagon-like peptide-1 receptor agonist, in 2025, for adults with non-cirrhotic MASH and moderate-to-advanced fibrosis (F2-F3) (Sanyal et al. 2025 Apr). Resmetirom also received conditional marketing authorization in the European Union in 2025.

The Farnesoid X Receptor (FXR) and the G-protein coupled bile acid receptor 1 (GPBAR1), two bile acid activated receptors, remain relevant therapeutic targets for modulating metabolic and inflammatory pathways. FXR contributes to glucose and lipid homeostasis, and its deficiency increases susceptibility to hepatic steatosis in mice (Marino et al. 2019). At the same time, GPBAR1, also known as Takeda G protein-coupled receptor 5 (TGR5), is a metabotropic membrane receptor with seven transmembrane domains, expressed in the liver, gallbladder, small intestine, central nervous system, and spleen. GPBAR1 agonists reduce high-fat diet-induced liver steatosis in mice and increase glucagon-like peptide 1 (GLP-1) production in intestinal enteroendocrine cells (Maruyama et al. 2002; Maruyama et al. 2006; Keitel and Häussinger 2012; Keitel and Häussinger 2018; Zhang and Yang 2021). Because of these diverse and only partially overlapping functions, the co-activation of FXR and GPBAR1 might hold promise in the treatment of metabolic disorders, including the MASLD/MASH.

In 2014, we reported the discovery of 6α-ethyl-3α,7α-dihydroxy-24-nor-5β-cholan-23-ol (BAR502), a dual FXR and GPBAR1 agonist (Festa et al. 2014), increasing the expression of OSTα (Organic solute transporter α), BSEP (Bile salt export pump) and SHP (Small heterodimer partner), three canonical FXR target genes in HepG2 cells, and triggering the accumulation of cAMP in THP-1 cells and the release of GLP-1 from Glutag cells (a validated test for GPBAR1 agonism). Because the COOH (carboxyl) group in position C23 is substituted by a CH_2_OH (hydroxyl terminal group) compared to conventional BAs, BAR502 represents a prototype of a novel class of steroidal non-bile acids agents, that acts as a dual ligand for GPBAR1 and FXR. A range of in vivo studies have been performed in order to characterize the pharmacodynamics of BAR502. In rodent models of steatohepatitis and insulin resistance induced by diet, BAR502 significantly increases the expression of FGF15 and GLP1 and energy expenditure by white adipose tissues, reshapes the lipid metabolism, and attenuates the development of clinical and liver histopathology features of MASLD (Carino et al. 2017; Carino et al. 2019). Additionally, exposure to BAR502 reduced the liver expression of CD36, a gene encoding for the hepatic fatty acid translocase, a membrane transporter involved in the reverse cholesterol transport toward the liver (Carino et al. 2017). BAR502 reverts liver fibrosis in a model of severe extracellular matrix (ECM) re-modelling induced by treating mice with CCl_4_, preventing parenchymal cell extinction and reducing the liver fibrosis score and expression of genes encoding for known biomarkers of ECM deposition, including α-smooth muscle actin (α-SMA) and α1-collagen (α1-COL) (Carino et al. 2017). At a dose of 15 mg/kg, BAR502 prevented liver injury caused by α-naphthyl-isothiocyanate (ANIT), a model for Drug Induced Liver Injury (DILI) and protected mice against oestrogen-induced cholestasis (Cipriani et al. 2015).

Here, our primary objective was to characterize the toxicity and systemic exposure of BAR502 after six months of oral administration in Wistar rats and Beagle dogs. The studies evaluated whether repeated dosing produced target-organ findings, whether these findings persisted after 28 days without treatment, and whether exposure to BAR502 and its circulating metabolite differed by species or sex. Exploratory metabolism studies in human microsomes and S9 fraction and synthetic reference standards supported metabolite identification and quantification in the repeat-dose studies. Animals received BAR502 by oral gavage once daily for 180 consecutive days at 25, 50 or 100 mg/kg/day in Wistar rats and 10, 30 or 100 mg/kg/day in Beagle dogs. A 28-day post-treatment observation period was included to assess persistence, reversibility, or delayed appearance of findings. This study was intended to generate information on major toxic effects, toxicokinetics, target organs, possibility of cumulative effects and reversibility/progression or delayed appearance of any observed changes following 28-day post-dose observation period and an estimate of the NOAEL.

## 2. Material and methods

BAR502 API Lot was supplied by BAR Pharmaceuticals (99.9%).

BAR504 (internal standard) was produced following a previously reported procedure (compound 25 in Festa et al., 2014). BAR504 and diclofenac were used as internal standards for BAR502 and BAR505 (M**1**), respectively, in the repeated-dose studies. M**1**-M**10** were prepared from BAR502 as detailed in Supplementary. The purity of all final compounds was determined in the range 96.5-99.9% by analytical HPLC. The synthetic routes are summarized in Section 3.2. Solvents and reagents were used as supplied by commercial sources with the following exceptions. Dichloromethane and tetrahydrofuran were distilled from calcium hydride immediately prior to use. Methanol was dried from magnesium methoxide as follows. Magnesium turnings (5 g) and iodine (0.5 g) were refluxed in a small (50-100 mL) quantity of methanol until all the magnesium has reacted. The mixture was diluted (up to 1 L) with reagent-grade methanol, refluxed for 2-3 h, and then distilled under nitrogen. All reactions were carried out under an argon atmosphere using flame-dried glassware unless otherwise stated.

### 2.1. BAR502 *in vitro* metabolite identification

BAR502, 10 µM final concentration, was diluted in 0.5 mL of 50 mM potassium phosphate buffer (pH 7.4) containing 0.15 mg of human liver microsomes (Sigma-Aldrich, St. Louis, MO, USA) 5 mM MgCl_2_, 1 mM NADPH, 5 mM glucose 6-phosphate, 0.4 units/mL glucose 6-phosphate dehydrogenase. BAR502, 10 µM final concentration, was diluted in 0.5 mL of 50 mM potassium phosphate buffer (pH 7.4) containing 0.15 mg of human pooled S9 fraction (0.3 mg/mL final protein concentration, Sigma-Aldrich, St. Louis, MO, USA) and the following cofactors: 5 mM MgCl_2_, 1 mM NADPH, 5 mM glucose-6-phosphate, 0.6 units/mL glucose-6-phosphate dehydrogenase, 0.4 mM UDP-glucuronic acid, 0.4 mM CoA, 0.1 mM 3’-phosphoadenosine 5’-phosphosulfate, 5 mM glutathione, ATP 1 mM, 5 mM glycine, and 5 mM taurine. 100 µL of each incubation mixtures kept at 37 °C were withdrawn at t = 0, 30, 60, 120 min, diluted with ice-cold acetonitrile (ACN), centrifuged and analyzed by LC-MS in data dependent mode using an LTQ-XL, coupled with an Ultimate 3000 UHPLC system (Thermo Fisher Scientific). 6-ECDCA and BAR505 were used as controls and incubated in the same experimental conditions for 180 min. Moreover, thermally inactivated proteins were used as controls, pre-heating enzymatic system before compounds incubation.

### 2.2 BAR502 metabolite identification and quantitation in mouse plasma

50 μL of BAR502-treated mice plasma, obtained at different time points after BAR502 administration at 50 mg/kg by gavage (0, 1, 3, 6, 24 h), was extracted adding 200 μL of MeOH, vortexing and leaving samples 30 min under agitation. Samples were subsequently centrifuged at 15100 g for 10 min and the supernatants were dried and re-solubilized with 50 μL of MeOH for LC-MS analysis. Qualitative profiling was performed employing an LTQ-XL, coupled with an Ultimate 3000 UHPLC system (Thermo Fisher Scientific) whereas for the quantitative analysis an UHPLC-Triple Quadrupole (Agilent 1290 Infinity II coupled with Agilent 6470 TQ) was operated in MRM mode. For untargeted analysis on linear ion trap, mass spectrometer was operated in data dependent acquisition, and the five most intense ions for each scan were fragmented in CID mode with a normalized CE of 35. Chromatographic runs were performed acquiring in both positive and negative ion mode, from 250 to 1000 m/z. For quantitative analysis on triple quadrupole, metabolites separation was achieved on a Kinetex 1.7 um EVO C18 50 x 2.1 mm (Phenomenex) and a linear gradient of B from 10 to 70% (buffer A: H_2_O 5 mM Ammonium Acetate pH 5.2, buffer B: 90% ACN 10% H_2_O 5 mM Ammonium Acetate pH 5.2). Transitions have been optimized for each analyte employing synthesized standards (Table 1). Source conditions were as follows: Gas Temp=350 °C, Gas Flow 10 L/min, Nebulizer 20 psi, Sheath Gas Temp 400 °C, Sheath Gas flow 11 L/min. Polarity switch was operated to quantify both BAR502 and its metabolites in the same run. MRM transitions were reported as in Table 1 below and a representative chromatogram is reported in Figure S3 in the Supplementary Materials.

**Table 1.** MRM transitions and collision energies used for the analysis of BAR502 and its putative metabolites in mouse plasma.

| **Compound** | **Precursor Ion (m/z)** | **Product ion (m/z)** | **Collision Energy** |
|---|---|---|---|
| BAR502 | [M-2H<sub>2</sub>O+H]<sup>+</sup> 357.3 | 106.9, 188.9 | 38, 18 |
| M1 | [M-H]<sup>-</sup> 405.1 | 405.1 | 0 |
| M2, M3 | [M-H]<sup>-</sup> 567.3 | 567.3 | 0 |
| M4 | [M-2H]<sup>2-</sup> 275.1 | 96.8 | 35 |
| M5, M6 | [M-H]<sup>-</sup> 471.3 | 96.8 | 54 |
| M7 | [M-H]<sup>-</sup> 485.4 | 96.8 | 44 |
| M8 | [M-H]<sup>-</sup> 581.3 | 580.7, 404.9 | 10, 50 |
| M9 | [M-H]<sup>-</sup> 462.0 | 462.0, 74.0 | 0, 38 |
| M10 | [M-H]<sup>-</sup> 512.0 | 512.0, 80.0 | 0, 80 |

As reported in literature for bile acids MRM analysis, precursor and product ions of BAR505 were set equal due to its poor fragmentation in negative ion mode. The method was not fully validated, but calibration curves were prepared in extracted matrix. The in-matrix calibration curves were obtained by spiking standards post-extraction. Plasma-Matrix was obtained by subjecting 1 mL of plasma to the extraction procedure described above. Therefore, 4 mL of MeOH were added and sample was vortexed, held for 30 min under agitation at 600 rpm and then centrifuged at room temperature (15100 g, 10 min). The supernatant was dried, and pellet was resuspended with 1 mL of MeOH. Samples diluted in-matrix for calibration curve were prepared. 5 µL of a stock mixture of standards (2 µg/mL) were added to 95 µL of plasma extracted as described above. Serial dilutions were performed employing the same matrix to obtain the following final concentrations: 1.56 ng/mL; 3.12 ng/ml; 6.25 ng/mL; 20 ng/mL; 100 ng/mL.

### 2.3 In vitro BAR502 and BAR505 transactivation assays

FXR-mediated transactivation was carried out in the liver HepG2, and GPBAR1 transactivation was carried out in HEK-293T cells. HepG2 cells were transfected with 200 ng of the reporter vector p(hsp27) TK-Luc containing the FXR response element IR1 cloned from the promoter of heat shock protein 27 (hsp27), plus 100 ng pSG5-FXR, 100 ng pSG5-RXR, and 100 ng pGL4.70 Renilla. To evaluate GPBAR1 mediated transactivation, HEK-293T cells were transfected with 200 ng of human pGL4.29 (Promega), a reporter vector containing a CRE that drives the transcription of the luciferase reporter gene luc2P, with 100 ng of pCMVSPORT6-human GPBAR1, and with 100 ng of pGL4.70. To calculate the EC_50_ on FXR and GPBAR1, dose-response curves were performed treating cells with increasing concentrations of compounds (from 0.1 to 50 µM). After treatments, cells were lysed and assayed for luciferase activity using the Firefly&Renilla Luciferase assay kit. Luminescence was measured using Glomax 20/20 luminometer.

### 2.4 Metabolite Profiling of BAR502 in S-D Rat Plasma

Three male Sprague-Dawley rats were administered a suspension of BAR502 in 0.5% (w/v) sodium carboxymethyl cellulose (CMC-Na) by oral gavage at a dose of 50 mg/kg (dose volume of 10 mL/kg body weight; formulation strength of 5 mg/mL). Blood samples (approximately 0.3 mL per time point) were collected via a cannula implanted in the right jugular vein at pre-dose, 0.5, 1, 2, 4, and 8 h post-dose. Blood was collected in two equal aliquots into separate tubes: one containing ACN and the other containing K_2_EDTA as anticoagulant (20 µL of a 200 mM solution per mL of blood). Samples were placed on wet ice and centrifuged at 4000 rpm for 10 min at 4 °C within 1 h of collection. Supernatants from both aliquots were stored approximately −70 °C until bioanalysis. For sample processing, 50 µL of supernatant from each aliquot was diluted with 200 µL of ACN, vortex-mixed, and centrifuged at 10000 rpm for 5 min at 4 °C. Supernatants were analysed by LC-MS/MS for parent BAR502 and putative Phase I and Phase II metabolites. Metabolite peaks obtained across the linear gradient elution were scanned for Q1 spectra in positive and negative ion mode and putative metabolites were subjected to product ion (MS/MS) scans to obtain fragmentation patterns. Structures were tentatively identified and confirmed by comparing retention times and fragmentation patterns with synthesized metabolite standards. The analysis was performed employing gradient liquid chromatography tandem mass spectrometry (Shimadzu Prominence LC20 series HPLC connected to an Applied Biosystems API 4000 triple quadrupole mass spectrometer). The method was optimized to achieve the adequate separation between BAR502 and all the possible metabolites, and the final chromatographic conditions were as follows: chromatographic separation was achieved employing a Kromasil C18 (150 x 4.6 mm, 5 µm) column, at 40 °C. Buffer A consisted of H_2_O containing 5 mM ammonium formate and 0.1% formic acid whereas buffer B was ACN containing 0.1% formic acid. Flow rate was kept at 1 mL/min, and the injection volume was 15 µL. The elution program (total run time 30 min) comprised an initial 5 min isocratic hold at 50% B, a linear gradient from 50 to 90% B over 17 min (up to 22 min), a 3 min hold at 90% B (up to 25 min), and a 2 min re-equilibration step back to 50% B. For further details see the corresponding paragraph *Metabolite Profiling of BAR-502 in S-D Rat Plasma* in the Supplementary.

### 2.5. Six-month chronic oral toxicity and toxicokinetic studies in Wistar rats and Beagle dogs with a 28-day recovery period

#### 2.5.1. Study design and Animal Allocation

This study was designed to use a minimum number of animals to meet scientific and regulatory requirements.

This study was performed in AAALAC accredited facilities. All procedures were in compliance with the guidelines provided by the Committee for Purpose of Control and Supervision of Experiments on Animals (CPCSEA) India and were approved by the Institutional Animal Ethics Committee at the conducting Test Facility (Proposal Number: 010/May 2022 dated 27 May 2022, rat studies; PAL/IAEC/2022/09/01/07, study plan Amendment 1). BAR502 was administered by oral gavage for a minimum of 180 consecutive days in 6-month chronic toxicity studies in Wistar rats (25, 50, or 100 mg/kg/day; 260 rats total) and Beagle dogs (10, 30, or 100 mg/kg/day; 40 dogs total). BAR502 was formulated as homogeneous suspensions in 0.5% (w/v) sodium carboxymethyl cellulose (NaCMC-medium viscosity) in purified water. The homogeneity of the vehicle/test item dose formulation during dosing/sampling was maintained by continuous stirring using a magnetic stirrer. The dose formulations of BAR502 were prepared fresh daily before dosing or prepared on need basis at test site (Palamur Biosciences Pvt. Ltd.) and used within the prescribed stability period. Stability and homogeneity of test item in vehicle was determined using a GLP validated method as per the Test Facility (Study No.: G20681) at the concentration of 0.505 mg/mL, 29.993 mg/mL and 49.948 mg/mL. The test item was found to be stable and homogeneous in the vehicle for 24 h at room temperature and for 11 d at refrigerated temperature.

##### Animal Housing

Beagle dogs (aged 4 to 7 months; 6.95 to 10.08 kg males, 4.97 to 7.22 kg females) from Palamur Biosciences Private Limited (India), acclimatized for thirteen d before the start of the treatment. Animals were housed individually in clean stainless-steel kennels with Pedigree Adult (Chicken and Vegetables) provided throughout the study period and water ad libitum. Wistar rats (aged 6-7 weeks) from HyLasco Biotechnology (India) Pvt. Ltd., that received the breeder from Charles River Laboratories, acclimatized for 8 d before the start of the treatment. Animals were socially housed in standard polysulfone cages (2 of same sex per cage) with Altromin Rat/Mice Maintenance diets manufactured by Altromin Spezialfutter GmbH & Co. KG, Im Seelenkamp 20, 32791 Lage, Germany and water ad libitum.In the rat study (GLP-compliant; Study No. G20684), the 260 Wistar rats were divided into three distinct functional cohorts: (i) Main Toxicity Groups (G1 vehicle control, G2 low dose, G3 mid dose, and G4 high dose; 20 rats/sex/group, 160 animals) evaluated for chronic systemic toxicity, clinical pathology, and organ histopathology at Day 181; (ii) Toxicity Recovery Groups (G1R vehicle control recovery and G4R high-dose recovery; 10 rats/sex/group, 40 animals) evaluated for a 28-day post-treatment recovery period (sacrificed at Day 209); and (iii) Toxicokinetic Satellite Groups (G1TK [3 rats/sex], G2TK, G3TK, and G4TK [9 rats/sex/group]; 60 animals) utilized exclusively for 24 h sparse plasma sampling on Days 1 and 180 and euthanized on Day 181. In contrast, the Beagle dog study (GLP-compliant; Study No. G20685; 40 dogs total) comprised Main Toxicity Groups (G1-G4; 4 dogs/sex/group, 32 animals) and Recovery Groups (G1R and G4R; 2 dogs/sex/group, 8 animals). No separate satellite TK cohort was used. Serial toxicokinetic blood sampling was performed directly on the same dogs during treatment (n = 4/sex for G2 and G3; n = 6/sex for G1/G1R and G4/G4R). Group allocation is summarized in Table 2. Toxicity endpoints were evaluated in the Main and Recovery groups of both studies. In rats, all toxicity animals were observed for mortality, clinical signs and detailed clinical examination, and ophthalmological examination, body weight and food consumption were recorded. Haematology, coagulation, clinical chemistry and urinalysis were performed at Month 3 (Day 91 males, Day 92 females) and at the end of treatment (Day 181/182) in the Main groups, and at the end of the 28-day recovery period (Day 209) in the Recovery groups. All Main (Day 181/182) and Recovery (Day 209) toxicity rats underwent detailed necropsy with organ weight determination. Histopathology of the complete tissue list was performed on vehicle control (G1) and high-dose (G4) animals and on all gross lesions; because the liver (females) and kidney (males and females) were suspected target organs in G4, these organs were also examined in G2, G3 and in the Recovery groups G1R and G4R. The TK satellite animals were used exclusively for plasma sampling. In dogs, mortality/morbidity and clinical signs were recorded daily, body weight weekly and food consumption daily; physical, neurological and ophthalmological examinations and electrocardiograms were performed, and haematology, coagulation, clinical chemistry and urinalysis were evaluated before treatment (Day −5), during treatment (Days 90 and 181/182) and at the end of recovery (Day 209). All dogs (Main and Recovery groups) were necropsied on Day 181 (males) or 182 (females) or on Day 209 (Recovery groups), organ weights were recorded for all animals, and histopathological examination of the preserved tissues and gross lesions was performed on all animals of all groups. Serial TK sampling was performed on the same dogs.

**Table 2.** Animal allocation and toxicity endpoints in the six-month oral toxicity and toxicokinetic studies.

| **Species** | **Dose (mg/kg/day)** | **Group** | **n/sex<sup>\*</sup>** | **Purpose** | **Clinical signs, body weight, food, ophthalmology** | **Clinical pathology** | **Necropsy and organ weights** | **Histopathology** | **TK sampling** |
|---|---|---|---|---|---|---|---|---|---|
| **Wistar rat** | 0 | G1 | 20 | Main toxicity | Yes | Month 3 and Day 181/182 | Yes (Day 181/182) | Complete tissue list + gross lesions |  |
|  | 0 | G1R | 10 | Recovery (28 d) | Yes | Day 209 | Yes (Day 209) | Kidney (M, F), liver (F) + gross lesions |  |
|  | 0 | G1TK | 3 | TK satellite | Clinical signs and body weight only (no food consumption) |  | Not required (TK only) |  | Days 1, 180 |
|  | 25 | G2 | 20 | Main toxicity | Yes | Month 3 and Day 181/182 | Yes | Kidney (M, F), liver (F) + gross lesions |  |
|  | 25 | G2TK | 9 | TK satellite | Clinical signs and body weight only (no food consumption) |  | Not required (TK only) |  | Days 1, 180 |
|  | 50 | G3 | 20 | Main toxicity | Yes | Month 3 and Day 181/182 | Yes | Kidney (M, F), liver (F) + gross lesions |  |
|  | 50 | G3TK | 9 | TK satellite | Clinical signs and body weight only (no food consumption) |  | Not required (TK only) |  | Days 1, 180 |
|  | 100 | G4 | 20 | Main toxicity | Yes | Month 3 and Day 181/182 | Yes | Complete tissue list + gross lesions |  |
|  | 100 | G4R | 10 | Recovery (28 d) | Yes | Day 209 | Yes (Day 209) | Kidney (M, F), liver (F) + gross lesions |  |
|  | 100 | G4TK | 9 | TK satellite | Clinical signs and body weight only (no food consumption) |  | Not required (TK only) |  | Days 1, 180 |
| **Beagle dog** | 0 | G1 | 4 | Main toxicity | Yes (+ ECG, neurological, physical) | Day -5, 90, 181/182 | Yes (Day 181/182) | All tissues + gross lesions | Days 1, 180 |
|  | 0 | G1R | 2 | Recovery (28 d) | Yes | Day 209 | Yes (Day 209) | All tissues + gross lesions | Days 1, 180 |
|  | 10 | G2 | 4 | Main toxicity | Yes | Day -5, 90, 181/182 | Yes | All tissues + gross lesions | Days 1, 180 |
|  | 30 | G3 | 4 | Main toxicity | Yes | Day -5, 90, 181/182 | Yes | All tissues + gross lesions | Days 1, 180 |
|  | 100 | G4 | 4 | Main toxicity | Yes | Day -5, 90, 181/182 | Yes | All tissues + gross lesions | Days 1, 180 |
|  | 100 | G4R | 2 | Recovery (28 d) | Yes | Day 209 | Yes (Day 209) | All tissues + gross lesions | Days 1, 180 |

\*Both sexes were included in every group; counts are per sex. Rats: 260 animals (160 Main, 40 Recovery, 60 TK satellite). Dogs: 40 animals (32 Main, 8 Recovery).

#### 2.5.2. Plasma sampling and bioanalysis

In rats, blood was collected on Days 1 and 180 at 0 (Day 180 only), 0.5, 1, 2, 4, 6, 8, 12, 16, and 24 h post-dose; control samples were collected pre-dose and 1 h post-dose. In dogs, samples were collected on Days 1 and 180 at pre-dose, 0.5, 1, 2, 4, 6, 8, 16, and 24 h; control samples were collected pre-dose and 1 h post-dose. Rat blood (approximately 0.5 mL) was obtained from the retro-orbital plexus under isoflurane anesthesia, whereas dog blood (approximately 2 mL) was collected from the jugular vein. K_2_EDTA plasma was separated under refrigerated conditions and stored at approximately −70 °C until analysis. BAR502 and BAR505 were quantified using validated LC-MS/MS methods at Eurofins Advinus Biopharma Services India Private Limited. In rats, the LLOQs were 10.0 ng/mL for BAR502 and 100.0 ng/mL for BAR505 (Studies G20682 and BP-G0054). In dogs, the LLOQs were 1.00 ng/mL for BAR502 and 10.05 ng/mL for BAR505 (Studies BP-G0247 and BP-G0248). Analyst® 1.7 data were processed in Watson LIMS 7.5 using linear calibration with 1/x² weighting.

#### 2.5.3. Sample Preparation and LC-MS/MS conditions

BAR502 was extracted by mixed-mode cation-exchange solid-phase extraction using BAR504 as an internal standard. BAR505 was determined after protein precipitation using diclofenac as an internal standard. The same preparation procedures were used for both species. 10 µL of internal standard (IS) working solution (BAR504, 0.3 µg/mL) and 0.1 mL of 0.5% formic acid in water were added to the plasma sample. The mixture was loaded onto a pre-conditioned Oasis MCX 30 mg SPE cartridge (pre-conditioned with 1 mL methanol followed by 1 mL 0.5% formic acid in water). Cartridges were allowed to dry for 2 min, washed with 1 mL of 0.5% formic acid in water and 1 mL of 5% methanol in water, and dried for another 2 min. Elution was performed twice with 0.5 mL of 2% ammonia in ACN. Eluents were evaporated to dryness at 45 °C under nitrogen, reconstituted with 200 µL of 90% MeOH by vortexing for at least 15 sec, and transferred to autosampler vials. For BAR505 analysis, 20 µL of diclofenac (500 ng/mL) were added to all tubes except standard blanks. A volume of precipitation solution was added and vortexed to mix. Samples were centrifuged for 5 min at 12000 rpm (4 °C), and an aliquot of the supernatant was transferred into autosampler vials for LC-MS/MS injection.

#### 2.5.4 Chromatographic Conditions for BAR502 and BAR505

For the analysis of BAR502, Puritas C18 (50 x 4.6 mm, 5 µm) column was used. 1 mM ammonium formate in H_2_O was used as mobile phase A and MeOH as mobile phase B. Separation was achieved by means of a 1.5 min isocratic step at 50% of B, followed by a linear gradient of B from 50 to 90% of B in 0.5 min, and a 4.0 min holding step at 90% of B. The flow rate was kept at 0.750 mL/minute for rats’ plasma analysis and 0.600 mL/minute for beagle dogs, and the column was thermostated at 40 °C. The autosampler was kept at 5 °C, and the injection volume was 5 µL. The approximate retention time of BAR502 was ∼6.8-7.1 min and the IS (BAR504) was ∼7.7 min. For the analysis of BAR505, Puritas C18 (50 x 4.6 mm, 5 µm) column was used. 2 mM ammonium formate with 0.05% formic acid was used as mobile phase A and MeOH as mobile phase B. Separation was achieved by means of a 1.5 min isocratic step at 50% of B, followed by a linear gradient of B from 50 to 90% of B in 0.5 min, and a 3.5 min holding step at 90% of B. The flow rate was kept at 0.600 mL/min, and the column was kept at 40 °C. The autosampler was kept at 5 °C, and the injection volume was 10 µL. The approximate retention time of BAR505 was ∼6.5 min and the IS (diclofenac) was ∼5.5 min.

**2.5.5. Mass Spectrometer Conditions for BAR502 and BAR505 Multiple Reaction Monitoring** Analysis was performed in ESI mode on LC-MS/MS systems in MRM mode. BAR502 and BAR504 were analysed in positive ion mode, whereas BAR505 and diclofenac were analysed in negative ion mode. The MRM transitions were 357.10 / 189.20 for BAR502, 371.20 / 189.30 for BAR504, 294.100 / 249.900 for diclofenac, and 405.200 / 405.200 for BAR505.

#### 2.5.6. Toxicokinetic Data Analysis and incurred sample reanalysis

Non-compartmental analysis (NCA, extravascular) was performed with validated Phoenix® WinNonlin® software, version 8.0 (Certara L.P.). Rat TK parameters were derived from mean composite plasma concentration-time profiles (three rats per sex, dose and sampling time), whereas dog TK parameters were calculated from individual serial profiles and summarized by dose, sex and study day. Parameters included maximum plasma concentration (C_max_), time to C_max_ (T_max_), time and concentration of the last quantifiable sample (T_last_ and C_last_), terminal elimination half-life (t_½_), mean residence time (MRT_last_) and plasma exposure. In rats, the area under the concentration-time curve from time zero to 24 h (AUC_0-24h_) and to infinity (AUC_inf_) was calculated by the linear trapezoidal rule; in dogs, AUC_last_ and AUC_inf_ were calculated by the linear-log up-and-down rule. Terminal-phase parameters (t_½_, AUC_inf_, MRT) were not reported when the terminal elimination phase was non-linear (r² < 0.80 and extrapolation > 20%); the number of animals contributing to each value is shown in the tables 3 and 4, and values from a single animal are properly marked. BLQ concentrations, including pre-dose samples, were set to zero for descriptive statistics (both species) and for TK analysis (rats); T_last_ and C_last_ refer to the last quantifiable sample. Dose-exposure relationships, sex-related differences, accumulation and metabolite-to-parent ratios were also derived (Tables S5 and S9). Accumulation ratios were calculated within each analyte, sex and dose as exposure on Day 180 divided by exposure on Day 1 (AUC_0-24h_ in rats; AUC_last_ in dogs). Sex ratios were male divided by female exposure at the same dose and study day, and metabolite-to-parent ratios were BAR505 AUC divided by BAR502 AUC. All ratios were based on mass concentrations, without molecular-weight correction or conversion to molar units. In dogs, ratios were calculated from arithmetic group-mean TK parameters, not by averaging individual-animal ratios. Incurred sample reanalysis (ISR) included 10% of study samples and met the acceptance criteria for BAR502 and BAR505 in both species.

**Table 3.** Toxicokinetic parameters of BAR502 and BAR505 in Wistar rats after once-daily oral gavage administration of BAR502 on days 1 and 180.

| **BAR502 at DAY1** |  |  |  |  |  |  |  |  |  |  |
| **Sex** | **Dose<br>(mg/kg/day)** | **T<sub>max</sub><br>(h)** | **C<sub>max</sub><br>(ng/mL)** | **AUC<sub>last</sub><br>(h\*ng/mL)** | **T<sub>last</sub><br>(h)** | **C<sub>last</sub><br>(ng/mL)** | **AUC<sub>0-24h</sub><br>(h\*ng/mL)** | **MRT<sub>last</sub><br>(h)** | **T<sub>1/2</sub><br>(h)** | **AUC<sub>inf</sub><br>(h\*ng/mL)** |
|---|---|---|---|---|---|---|---|---|---|---|
| M | 25 | 2.0 | 171.72 | 933.02 | 12.0 | 16.92 | 966.85 | 3.74 | 3.36 | 1012.40 |
|  | 50 | 1.0 | 282.87 | 1581.85 | 16.0 | 12.59 | 1632.21 | 4.21 | 4.73 | 1675.49 |
|  | 100 | 2.0 | 349.76 | 2648.60 | 16.0 | 21.43 | 2734.33 | 5.16 | 2.6 | 2727.16 |
| F | 25 | 1.0 | 153.55 | 661.90 | 12.0 | 7.17 | 676.23 | 3.36 | 2.41 | 686.35 |
|  | 50 | 1.0 | 245.00 | 1168.53 | 12.0 | 42.10 | 1252.74 | 4.20 | NR | NR |
|  | 100 | 2.0 | 305.06 | 1911.26 | 24.0 | 8.20 | 1911.26 | 5.33 | 6.09 | 1980.36 |
| **BAR502 at DAY180** |  |  |  |  |  |  |  |  |  |  |
| M | 25 | 2.0 | 132.82 | 835.78 | 16.0 | 4.42 | 853.45 | 4.60 | 2.52 | 849.56 |
|  | 50 | 0.5 | 182.09 | 1525.93 | 24.0 | 13.43 | 1525.93 | 7.29 | 3.50 | 1539.27 |
|  | 100 | 2.0 | 238.31 | 2406.30 | 16.0 | 34.25 | 2543.30 | 7.16 | NR | NR |
| F | 25 | 0.5 | 155.84 | 699.07 | 16.0 | 9.84 | 738.41 | 4.68 | 4.74 | 769.82 |
|  | 50 | 2.0 | 216.25 | 1045.71 | 12.0 | 16.23 | 1078.17 | 4.19 | NR | NR |
|  | 100 | 1.0 | 302.15 | 1731.51 | 16.0 | 10.46 | 1773.34 | 5.41 | NR | NR |
| **BAR505 at DAY1** |  |  |  |  |  |  |  |  |  |  |
| **Sex** | **Dose<br>(mg/kg/day)** | **T<sub>max</sub><br>(h)** | **C<sub>max</sub><br>(ng/mL)** | **AUC<sub>last</sub><br>(h\*ng/mL)** | **T<sub>last</sub><br>(h)** | **C<sub>last</sub><br>(ng/mL)** | **AUC<sub>0-24h</sub><br>(h\*ng/mL)** | **MRT<sub>last</sub><br>(h)** | **T<sub>1/2</sub><br>(h)** | **AUC<sub>inf</sub><br>(h\*ng/mL)** |
| M | 25 | 6.0 | 25476.81 | 348764.28 | 24.0 | 5474.24 | 348764.28 | 10.43 | NR | NR |
|  | 50 | 6.0 | 41352.10 | 514051.61 | 24.0 | 8446.67 | 514051.61 | 9.69 | 9.48 | 632167.09 |
|  | 100 | 4.0 | 81130.83 | 968121.97 | 24.0 | 23348.95 | 968121.97 | 9.87 | NR | NR |
| F | 25 | 8.0 | 20235.32 | 306893.04 | 24.0 | 10004.56 | 306893.04 | 11.08 | NR | NR |
|  | 50 | 4.0 | 34123.45 | 424258.62 | 24.0 | 5883.34 | 424258.62 | 10.21 | 5.39 | 468845.89 |
|  | 100 | 12.0 | 72127.33 | 1205072.05 | 24.0 | 23438.26 | 1205072.05 | 11.13 | 7.38 | 1455374.7 |
| **BAR505 at DAY180** |  |  |  |  |  |  |  |  |  |  |
| M | 25 | 6.0 | 20569.00 | 248413.18 | 24.0 | 5132.97 | 248413.18 | 10.06 | NR | NR |
|  | 50 | 6.0 | 35312.67 | 436392.78 | 24.0 | 5471.16 | 436392.78 | 10.23 | 5.51 | 482128.62 |
|  | 100 | 8.0 | 116773.56 | 936096.42 | 24.0 | 39761.64 | 936096.42 | 10.81 | 2.16 | 938286.22 |
| F | 25 | 12.0 | 44659.20 | 467934.07 | 24.0 | 7900.72 | 467934.07 | 11.24 | 5.08 | 520599.70 |
|  | 50 | 8.0 | 58785.73 | 570408.64 | 24.0 | 44994.07 | 570408.64 | 13.19 | NR | NR |
|  | 100 | 12.0 | 123235.37 | 1080816.60 | 24.0 | 31830.22 | 1080816.60 | 11.38 | NR | NR |

Toxicokinetic parameters were estimated by non-compartmental analysis (NCA) using mean composite plasma concentration-time profiles (n = 3 rats/sex/dose/time point). Each estimate was derived from one composite profile per group. Standard deviations (SD) are not applicable as measured parameters were derived from a single composite curve per group. M = male; F = female. NR = Not Reported due to non-linear terminal elimination kinetics (r^2^ < 0.80) and/or AUC extrapolation > 20%.

**Table 4.** Toxicokinetic parameters of BAR502 and BAR505 in Beagle dogs after once-daily oral gavage on Days 1, and 180.

| **BAR502 at DAY1** |  |  |  |  |  |  |  |  |  |  |
| **Sex** | **Dose<br>(mg/kg/day)** | **T<sub>max</sub><br>(h)** | **C<sub>max</sub><br>(ng/mL)** | **AUC<sub>last</sub><br>(h\*ng/mL)** | **T<sub>last</sub> (h)** | **C<sub>last</sub><br>(ng/mL)** | **AUC<sub>0-24h</sub><br>(h\*ng/mL)** | **MRT<sub>last</sub><br>(h)** | **T<sub>1/2</sub> (h)** | **AUC<sub>inf</sub><br>(h\*ng/mL)** |
|---|---|---|---|---|---|---|---|---|---|---|
| M | 10 | 1.00-16.0 | 59.5 ± 22.2 | 413 ± 198 | 16.0-24.0 | 13.6 ± 14.9 | 445 ± 168 | 7.20 ± 0.04 | 3.77 ± 0.57 | 393 ± 162 |
|  | 30 | 1.00-16.0 | 132 ± 60.7 | 1030 ± 508 | 24.0 | 11.6 ± 11.5 | 1030 ± 508 | NR | NR | NR |
|  | 100 | 8.00-16.0 | 341 ± 297 | 2930 ± 2110 | 24.0 | 21.7 ± 15.3 | 2930 ± 2110 | NR | NR | NR |
| F | 10 | 0.50-8.00 | 107 ± 44.4 | 631 ± 286 | 16.0-24.0 | 9.33 ± 6.72 | 636 ± 278 | NR | NR | NR |
|  | 30 | 1.00-4.00 | 88.1 ± 71.9 | 464 ± 252 | 24.0 | 2.65 ± 1.90 | 464 ± 252 | NR | NR | NR |
|  | 100 | 0.50-16.0 | 261 ± 131 | 1540 ± 882 | 24.0 | 11.0 ± 10.1 | 1540 ± 882 | 5.82 ± 0.34 | 4.24 ± 0.23 | 1120 ± 933 |
| **BAR502 at DAY180** |  |  |  |  |  |  |  |  |  |  |
| M | 10 | 0.50-16.0 | 68.9 ± 38.5 | 492 ± 265 | 24.0 | 4.85 ± 4.67 | 492 ± 265 | 8.22* | 5.02* | 471* |
|  | 30 | 0.50-16.0 | 113 ± 29.3 | 853 ± 483 | 24.0 | 14.7 ± 8.92 | 853 ± 483 | NR | NR | NR |
|  | 100 | 0.50-16.0 | 715 ± 578 | 5530 ± 4650 | 24.0 | 102 ± 106 | 5530 ± 4650 | 10.1* | 5.01* | 6770* |
| F | 10 | 1.00-16.0 | 73.3 ± 37.0 | 548 ± 371 | 24.0 | 3.36 ± 1.59 | 548 ± 371 | 4.95* | 5.44* | 271* |
|  | 30 | 0.50-16.0 | 80.3 ± 21.4 | 749 ± 259 | 24.0 | 5.17 ± 1.44 | 749 ± 259 | NR | NR | NR |
|  | 100 | 0.50-16.0 | 261 ± 189 | 1790 ± 944 | 24.0 | 37.7 ± 36.1 | 1790 ± 944 | NR | NR | NR |
| **BAR505 at DAY1** |  |  |  |  |  |  |  |  |  |  |
| **Sex** | **Dose<br>(mg/kg/day)** | **T<sub>max</sub><br>(h)** | **C<sub>max</sub><br>(ng/mL)** | **AUC<sub>last</sub><br>(h\*ng/mL)** | **T<sub>last</sub><br>(h)** | **C<sub>last</sub><br>(ng/mL)** | **AUC<sub>0-24h</sub><br>(h\*ng/mL)** | **MRT<sub>last</sub><br>(h)** | **T<sub>1/2</sub> (h)** | **AUC<sub>inf</sub><br>(h\*ng/mL)** |
| M | 10 | 0.50-24.0 | 270 ± 178 | 2490 ± 1430 | 24.0 | 46.8 ± 31.1 | 2490 ± 1430 | NR | NR | NR |
|  | 30 | 1.00-16.0 | 588 ± 406 | 6400 ± 5160 | 24.0 | 201 ± 204 | 6400 ± 5160 | NR | NR | NR |
|  | 100 | 8.00-16.0 | 1160 ± 789 | 11600 ± 7090 | 24.0 | 342 ± 285 | 11600 ± 7090 | NR | NR | NR |
| F | 10 | 2.00-16.0 | 629 ± 625 | 3680 ± 2940 | 16.0-24.0 | 177 ± 228 | 3690 ± 2910 | NR | NR | NR |
|  | 30 | 2.00-24.0 | 313 ± 232 | 2870 ± 2030 | 24.0 | 25.2 ± 8.71 | 2870 ± 2030 | NR | NR | NR |
|  | 100 | 0.50-16.0 | 552 ± 227 | 4610 ± 2200 | 24.0 | 86.6 ± 82.4 | 4610 ± 2200 | 7.88* | 4.39* | 5250* |
| **BAR505 at DAY180** |  |  |  |  |  |  |  |  |  |  |
| M | 10 | 0.50-16.0 | 499 ± 305 | 3910 ± 2120 | 24.0 | 40.2 ± 18.9 | 3910 ± 2120 | 8.45* | 3.29* | 6940* |
|  | 30 | 0.00†-16.0 | 1760 ± 1180 | 15600 ± 11500 | 24.0 | 815 ± 1100 | 15600 ± 11500 | NR | NR | NR |
|  | 100 | 0.50-24.0 | 8100 ± 6090 | 88500 ± 89800 | 24.0 | 2940 ± 3450 | 88500 ± 89800 | NR | NR | NR |
| F | 10 | 1.00-16.0 | 743 ± 540 | 6550 ± 5090 | 16.0-24.0 | 92.7 ± 56.4 | 6570 ± 5060 | 5.74* | 5.02* | 1280* |
|  | 30 | 0.50-1.00 | 845 ± 454 | 7360 ± 4770 | 16.0-24.0 | 65.1 ± 46.3 | 7390 ± 4720 | 4.93* | 4.38* | 2630* |
|  | 100 | 0.00†-16.0 | 1700 ± 1170 | 13100 ± 9160 | 24.0 | 233 ± 173 | 13100 ± 9160 | NR | NR | NR |

Data are expressed as Mean ± Standard Deviation (n=4 per sex at 10 and 30 mg/kg/day; 6 per sex at 100 mg/kg/day), except for T<sub>max</sub> and T<sub>last</sub> which are reported as Range (Min - Max). A group mean was calculated only from animals with an acceptable terminal fit. \*Indicates single-animal estimates (n = 1) that met terminal regression acceptance criteria, for which standard deviation cannot be calculated. NR = not reported: the terminal elimination phase did not meet the acceptance criteria (r<sup>2</sup> < 0.80 or extrapolation > 20%), so t<sub>½</sub>, MRT<sub>last</sub> and AUC<sub>inf</sub> were not derived. †Quantifiable pre-dose concentration.

#### 2.5.7. In-life observations

**Rats**. Animals were observed twice daily (before and after dosing; once daily on weekends and, during recovery, once daily) for mortality, morbidity and general clinical signs. A detailed clinical examination (skin, fur, eyes, mucous membranes, secretions and excretions, autonomic activity, gait, posture, response to handling, clonic or tonic movements, stereotypies and bizarre behaviour) was performed once before treatment and then weekly. Body weight was recorded on Day 1 before dosing and then weekly for all groups, plus a fasted body weight before necropsy; body-weight gain was calculated for each interval. Food consumption was measured at least weekly (g/rat/day, cage-wise) in the Main and Recovery groups but not in the TK satellite groups. Ophthalmological examination (indirect ophthalmoscopy after 1% tropicamide mydriasis) was performed in all animals before treatment, in Main animals at the end of treatment and in Recovery animals at the end of recovery. TK satellite animals (G1TK-G4TK; 60 rats) received the same daily oral gavage for 180 days, were observed for clinical signs and weighed, and were euthanised after the last blood collection on Day 180; they were not part of the end-of-treatment ophthalmological, food-consumption, clinical pathology or histopathology evaluations. Blood for TK was collected from the retro-orbital plexus under isoflurane anaesthesia.

**Dogs**. Cage-side observations for mortality, morbidity and clinical signs were made daily before dosing and 1-4 h after dosing (mortality/morbidity twice daily on weekdays and at least once on weekends and holidays; once daily during recovery). Physical (veterinary) and detailed clinical examinations (external surfaces and palpation for masses, orifices, posture, respiration, excretory products, piloerection, involuntary motor movements, stereotypy, bizarre behaviour, gait and vocalisation) were done before treatment (Day −1) and weekly (±3 days) during treatment and recovery. Neurological examination (mental status, behaviour, posture, gait, cranial-nerve and spinal reflexes, scored on a graded scale) was performed on Days −3, 26, 86 and 177 and at the end of recovery (Day 208). Ophthalmological examination (ophthalmoscope, 1% tropicamide) was performed on Day −7, Day 180 and Day 208. Body weight was recorded at least weekly (and fasted before necropsy) and body-weight gain calculated per week. Food consumption was measured daily (about 300 g of diet offered 2-3 h after dosing for 3-4 h; consumption = offered -remaining -spilt). Electrocardiograms (Lead I, II or III; heart rate, RR, QT and QTc by Fridericia) were recorded 1-2 h after dosing before treatment (Day −9), on Days 2/3, 89/90 and 175/176 (males/females) and before the recovery necropsy (Day 208). Animals were compared with vehicle controls by ANOVA with Dunnett’s test (p < 0.05); recovery groups (n = 2 per sex in dogs) were not tested statistically.

#### 2.5.7. Clinical Pathology and Anatomic Pathology

**Clinical pathology**. Haematology, coagulation, clinical chemistry and urinalysis were assessed at Month 3 and at the end of treatment and recovery (rats: Days 91/92, 181/182 and 209; dogs: before treatment, Day −5, and on Days 90, 181/182 and 209). Standard automated methods were used, including ADVIA 2120i haematology and Beckman Coulter AU480 clinical chemistry analysers.

**Pathology**. At the end of treatment (Day 181/182) and recovery (Day 209) animals were fasted, weighed and euthanised (rats: isoflurane inhalation followed by exsanguination; dogs: intravenous thiopentone sodium followed by exsanguination), and a detailed gross necropsy was performed.

The following organs were weighed (paired organs together) and expressed relative to terminal fasting body weight and to brain weight: adrenals, brain, epididymides, heart, kidneys, liver (dogs: with drained gallbladder), ovaries, pituitary, prostate, spleen, testes, thymus, thyroid with parathyroids and uterus with cervix (rats additionally seminal vesicles with coagulating glands). A comprehensive list of tissues was collected and fixed in 10% neutral buffered formalin (eyes and optic nerve in Davidson’s fluid, testes in modified Davidson’s fluid; lungs and, in rats, urinary bladder inflated with fixative), processed for paraffin embedding, cut at 4-5 µm and stained with haematoxylin and eosin. In rats, the complete tissue list was examined microscopically in the control (G1) and high-dose (G4) groups, whereas kidney (both sexes), liver (females) and all gross lesions were examined in G2, G3 and the recovery groups (G1R, G4R); in dogs, all tissues and gross lesions were examined in all animals. A veterinary pathologist graded the findings. TK sampling is described in 2.4.6.

### 2.6 Statistical analysis

2.6.1. **Beagle dogs (Study No. G20685)**

Statistical analysis of parameters captured in Provantis, such as body weight and food consumption, organ weights and their ratios were performed at the Test Facility using Provantis^TM^ built-in statistical tests. The integrated decision tree of Provantis^TM^ is as follows: (i) variance homogeneity is tested using Levene’s method. When variances are heterogeneous, a suitable transformation is performed automatically by the software; (ii) next, one-way analysis of variance (ANOVA) is performed. If ANOVA is significant, Dunnett’s mean comparison (vehicle control versus treatment group) is performed.

Data captured outside of Provantis™ (haematology, coagulation, clinical chemistry and ECG): The clinical pathology and ECG data received in Excel sheet was imported to Provantis, verified and analysed statistically as mentioned above. During the treatment period, Main and Recovery Groups were combined as appropriate and analysed. Statistical analysis has not been performed for the Recovery Groups due to the limited number of animals; the individual data are presented along with mean and SD. Statistically significant differences identified by the aforementioned tests are flagged as follows throughout the article: \**p* < 0.05 versus the vehicle control group.

#### 2.6.2. Wistar rats (Study No. G20684)

Data was captured using the Provantis_TM_ laboratory information management system (LIMS): Parameters such as body weight, organ weights, laboratory investigations (haematology, coagulation tests and clinical chemistry), derived data (body weight change, food consumption and organ weight ratios: organ to body weight and organ to brain weight) and transferred data (coagulation tests) were analysed using Provantis^TM^ built-in statistical tests.

For comparative statistics, data was evaluated using the Levene Test for homogeneity of variances and the Shapiro-Wilks Test for normality of distributions. When data were found homogeneous and of normal distribution, data were analysed by analysis of variance (ANOVA). When data were found nonhomogeneous or of non-normal, data were subjected for transformation and ANOVA was done using the transformed data. When ANOVA was found significant, pairwise comparisons of treated groups to the vehicle control group were made using a parametric test, Dunnett, to identify statistical differences. For two groups, the comparison of mean between treatment and vehicle control group was done using student’s t-test. Descriptive statistics (Mean, SD and Numbers) were presented by Treatment group and Day. Statistical analysis was performed with the following comparisons: G1 (Vehicle control) with G2, G3 and G4 (Treatment groups); G1R with G4R. All hypothesis testing was carried out at the 5% (2-sided) significance level unless otherwise specified. Statistically significant differences are designated throughout the article as below: \**p* < 0.05 versus the vehicle control group. For any further detail, see the corresponding section in the Supplementary.

## 3. Results

### 3.1. *In vitro* Metabolite Profiling of BAR502

BAR502 is a triol with three hydroxyl groups that represent potential sites of phase I and phase II biotransformation. Candidate pathways include O-glucuronidation and O-sulfation. The ethyl substituent at C6 may influence accessibility of the C7 hydroxyl group, although chemical reactivity under synthetic conditions does not establish enzymatic selectivity. In addition, the hydroxyl methylene group at C23 position could be oxidized to the corresponding carboxylic acid, which could in turn be conjugated with taurine or glycine (common amino acid conjugation pathways for bile acids). Furthermore, combinations of these metabolic pathways are also possible, such as C23 oxidation and/or sulfation and glucuronidation at C3. Based on these considerations, BAR502 biotransformation was proposed as reported in Figure 2 and M**1**-M**10** putative BAR502 metabolites were synthesized, characterized and purified.

**Figure 1.**
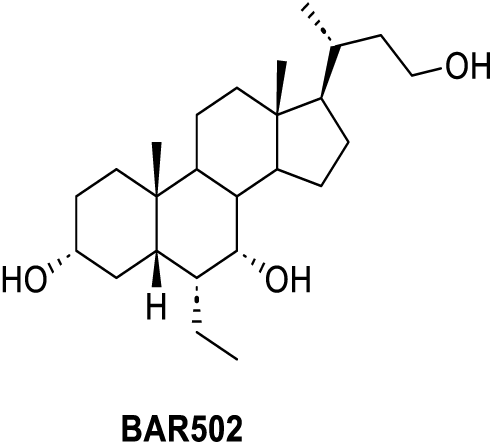
Chemical structure of BAR502

**Figure 2.**
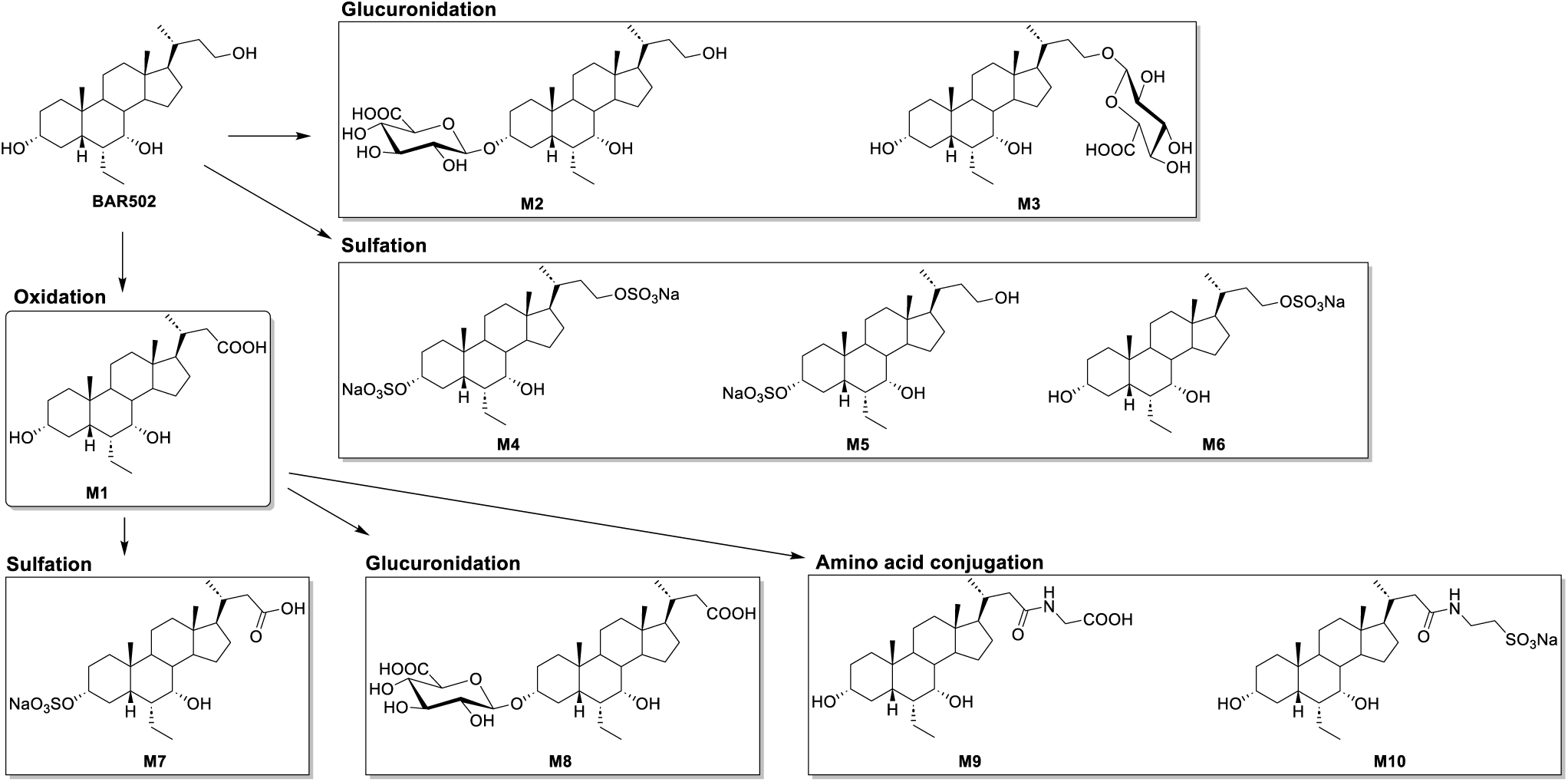
BAR502 postulated metabolism.

First, to gather information on its metabolic profile, BAR502 (M.W. 392.62 Da) was incubated in two well-known enzymatic systems, human-pooled microsomes and S9 fraction at 10 μM and aliquots have been withdrawn at different times and analysed by LC-MS/MS. Microsomes contain the enzymes responsible for oxidative metabolism, such as cytochrome P450s (CYPs), whereas the S9 fraction contains both microsomal and cytosolic enzymes, including phase II enzymes such as transferases, and therefore allows a more accurate and complete investigation of metabolism. Control experiments were run in parallel using heat-inactivated enzymes, and the LC-MS/MS results of these controls allowed us to exclude artifacts and thus confirm the identification of bona fide metabolites. The only metabolite detected upon microsomes incubation was consistent with the oxidation of the terminal alcohol of BAR502 into the carboxylic acid M1, named BAR505 (Fig. 3, blue box). Its negative-ion signal at m/z 405.3 corresponded to an approximately 14 Da increase in neutral molecular mass. MS/MS data further supported this assignment (Fig. S1A and B). In the S9 fraction samples (Fig. 3, orange box), two plausible BAR502 metabolites were observed, since two peaks were detected at m/z 567.4 and 471.3 with mass increase of 176 Da and 80 Da, respectively, relative to BAR502, suggesting mono-O-glucuronidation and mono-O-sulfation (Fig. 3 and Fig. S1C and D). Also, BAR505 was detected at the final time point of the experiment.

**Figure 3.**
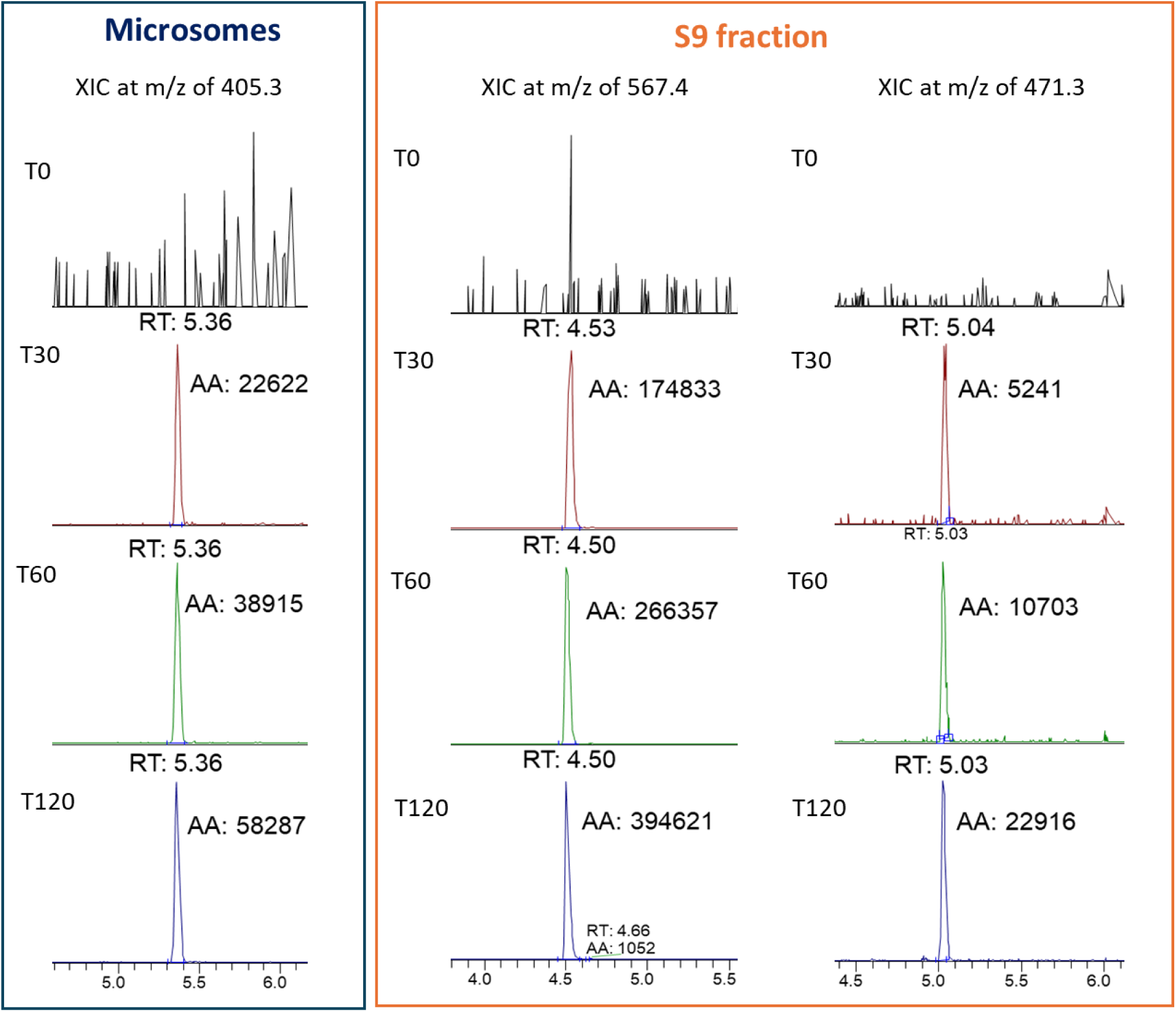
XIC (extracted ion chromatogram) of BAR502 metabolites found upon microsomes (in blue) and S9 fraction (in orange) treatments. In microsomes, the species ionizing in negative ion mode at m/z 405.3 corresponding to BAR502 oxidation product (M1, named BAR505) increased during incubation time. In S9 fraction, the species ionizing in negative ion mode at m/z 567.4 corresponding to BAR502 mono-glucuronidation products increased during incubation time as well as the species ionizing in negative ion mode at m/z 471.3 corresponding to BAR502 mono-sulfation products.

Although conjugation with glycine and taurine is the main endogenous metabolic pathway of BAs, the less proneness for amino acids coupling on shorter-side chain BA derivatives, such as *nor*UDCA (Hofmann et al. 2005), is a well-known phenomenon due to the steric hindrance operated by the methyl group substituent at C20. Lack of detection of BAR505 adducts with either glycine or taurine does not exclude the possibility of their presence below the limit of detection. At this stage of the metabolite identification (MetID) study, no standards are available to investigate the overall assay sensitivity. Therefore, some control experiments were performed to investigate the assay as deep as possible. To assess the capacity of the incubation system to form amino acid conjugates, the same experiment was carried out employing 6-ECDCA (BAR505 homologue with one additional methylene group on the side chain). As expected, both glyco- and tauro-6-ECDCA conjugates were detected proving the integrity of the enzymatic systems (Fig. S2). Moreover, the S9 fraction incubation of BAR505 was performed to investigate direct formation of the putative conjugates. Interestingly, even after 180 min, no BAR505-derived amidated-products were detected under the conditions used.

### 3.2 Synthesis of putative BAR502 metabolites

Synthesis of BAR502 O-glucuronides (M**2** and M**3**) was carried out by direct glucuronidation of BAR502 with 2,3,4-tri-O-acetyl-α-D-glucopyranuronic acid methyl ester trichloroacetimidate (**11**), whose synthesis was performed following literature procedures (Engstrom et al. 2006; Cheallaigh 2016).

The resulting mixture of regioisomeric tri-*O*-acetyl-*O*-glucuronide methyl esters was then subjected to basic hydrolysis followed by HPLC separation to afford pure M**2** and M**3** (Scheme 1). Sulfation (Scheme 1) was a single-step synthesis employing sulphur trioxide complexed with triethylamine as a sulphating agent. HPLC separation of the reaction mixture afforded pure C3-C23-disulfate M**4**, C3-sulfate M**5** and the C23-sulfate M**6**. Due to the presence of the ethyl substituent at C-6, O-glucuronidation and O-sulfation at C-7 was not observed under the synthetic conditions used. BAR505 (M**1**), also required as a precursor for conjugate synthesis, was initially prepared using the previously reported ten-step route (Festa et al. 2014). A shorter route was developed by Jones oxidation of BAR502 to the 3,7-dioxocarboxylic acid **12**, followed by stereoselective reduction at C3 and C7 with LiBH_4_ (Scheme 2). Crude ¹H NMR analysis and subsequent HPLC purification identified BAR505 as the major product. This shorter route was successfully performed on a 3 g scale.

**Scheme 1.**
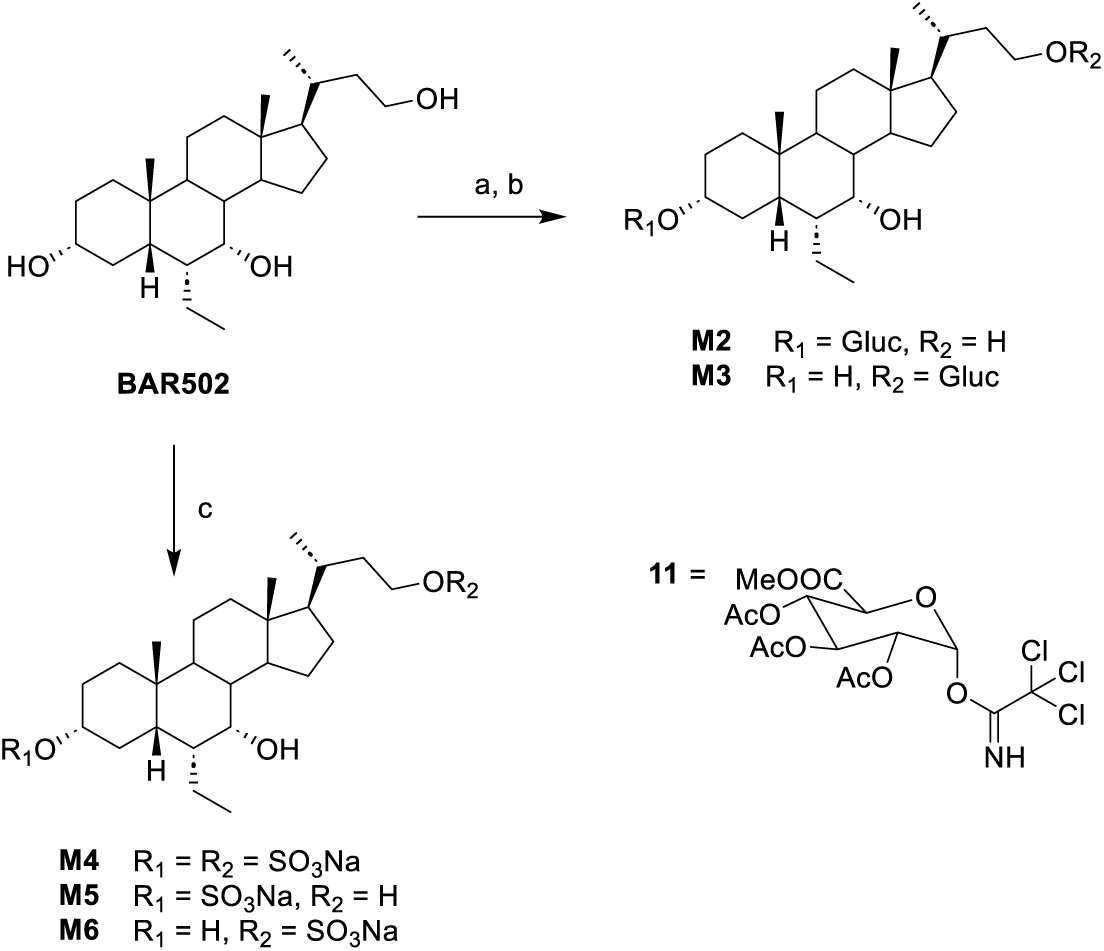
*Reagents and conditions*: a) **11**, BF_3_·OEt_2_, MS 4Å, dry DCM, 0°C to rt; b) NaOH 26% w/w in MeOH, rt.; c) SO_3_·NEt_3_, DMF, 50°C

Sulfation of BAR505 was carried out following the protocol used for BAR502 affording the C-3 sulfate M**7** whereas to obtain M**8**, the methyl ester of BAR505 was reacted with **11** followed by basic hydrolysis (Scheme 2). BAR505 reaction with taurine or glycine methyl ester in presence of coupling reagents, followed by basic hydrolysis of the glyco methyl ester (**13**), afforded the corresponding compounds M**9** and M**10** (Scheme 2). As for BAR502, also for BAR505, O-glucuronidation and O-sulfation at C-7 was not observed under the synthetic conditions used.

**Scheme 2.**
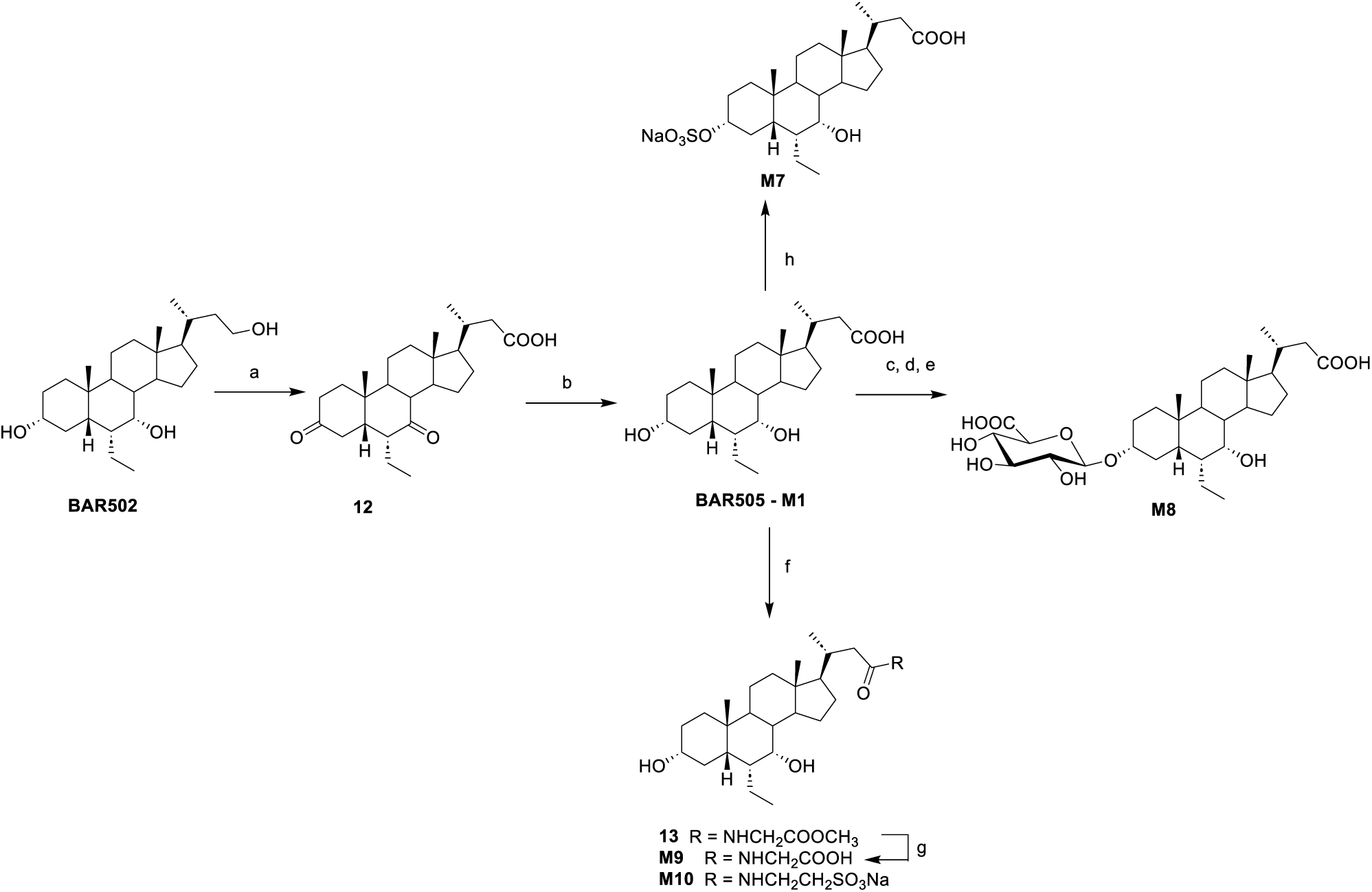
*Reagents and conditions*: a) CrO_3_, H_2_SO_4_, acetone, 0 °C to rt; b) LiBH_4_, MeOH, THF dry, 0 °C; c) p-TSA, dry MeOH, reflux; d) **11**, BF_3_·OEt_2_, MS 4Å, dry DCM, 0 °C to rt; e) NaOH 26% w/w in MeOH, rt; f) glycine methyl ester or taurine, EDC·HCl, HOBt, DIPEA, dry DMF; g) NaOH, MeOH/H_2_O 1:1, reflux; h) SO_3_·NEt_3_, DMF, 50 °C.

### 3.3 Exploratory Profiling in Mouse Plasma and Receptor Transactivation

To obtain a snapshot of *in vivo* biotransformation of BAR502 even though not in a validated context, plasma from mice treated with BAR502 was withdrawn at different time points and analysed both in a qualitative analysis, performed employing a linear ion trap capable of information-rich MS^3^ fragmentations, and in a quantitative-oriented setting, employing a triple quadrupole mass analyser in Multiple Reaction Monitoring (MRM) mode. To this end, synthesized metabolites, both identified in our enzymatic assays or hypothesized as plausible by rational biotransformation prevision, were used as analytical standards. As shown in Figure 4, the qualitative analysis confirmed the formation of BAR505 (M**1**). The metabolite with m/z 405.3 in negative ion mode was eluted at the same retention time as the BAR505 authentic standard. Moreover, the analysis in positive ion mode confirmed the identity of M**1**. In fact, the positive ion spectrum underlying the peak at 5.55 min showed two main ions with m/z of 389.2 and 371.4, ascribable to BAR505 considering the in-source loss of one and two water molecules, respectively. These fragmentations are indeed part of the ionization mechanism of the parent compound, BAR502. Furthermore, the MS^3^ spectrum obtained from the fragmentation of the ion at m/z 371.3, generated from the fragmentation of the ion at m/z 389.3, was highly diagnostic, showing a typical breaking of the carbon skeleton of the molecule. Remarkably, this fragmentation perfectly overlaps with the authentic standard one, assuring high confidence in the identification. Although ionization efficiencies may differ among analytes, based on relative signal intensities, BAR505 appeared to be the predominant metabolite detected in mouse plasma, a finding that was subsequently verified by quantitative analysis.

**Figure 4.**
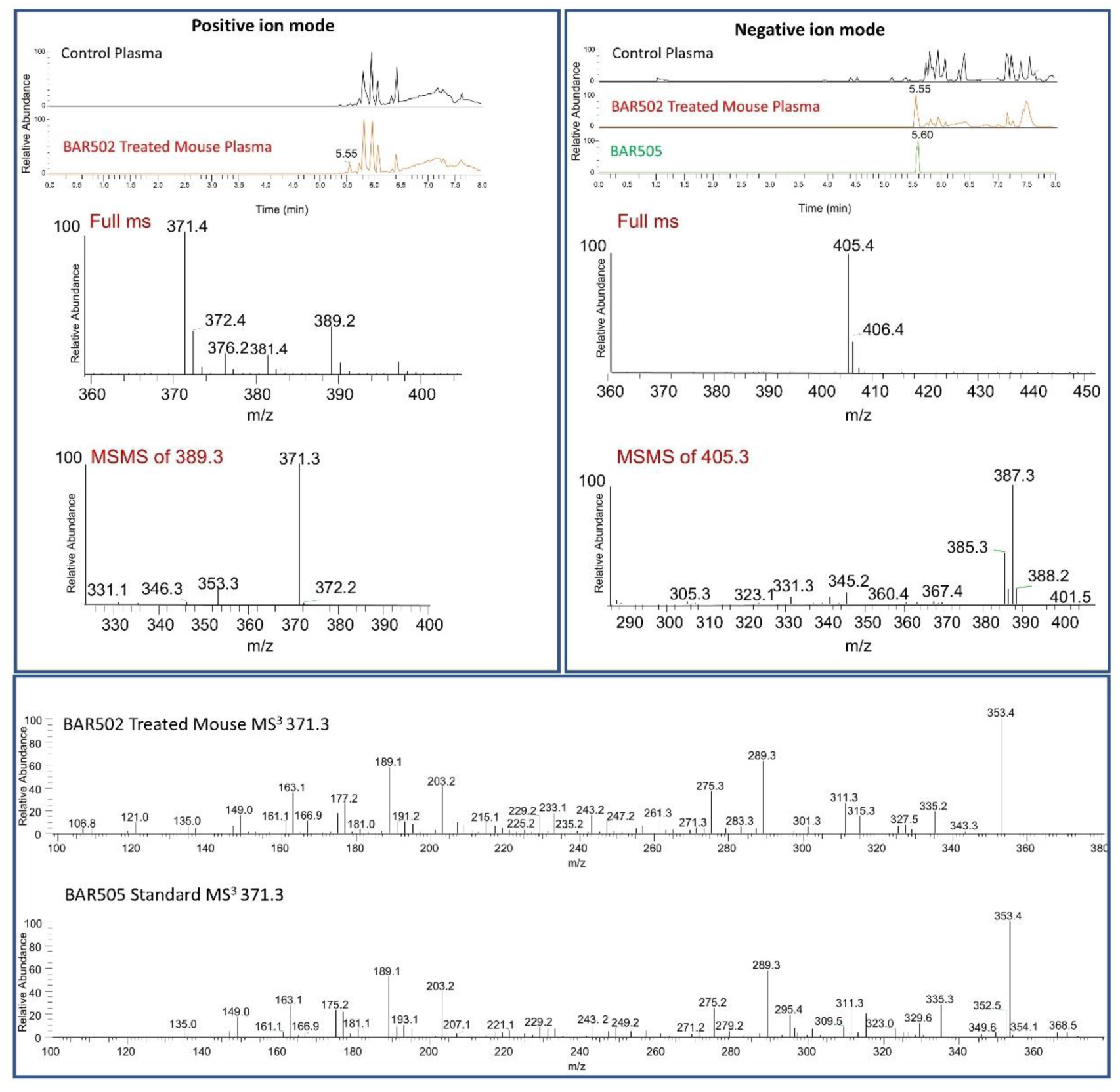
Positive and negative LC-MS/MS BPC trace of plasma of control and BAR502 treated mice: panel A shows the positive LC-MS/MS trace together with the full MS and MS/MS spectra of BAR505 which loses one and two molecules of water. Panel B shows the negative LC-MS/MS trace together with the full MS and MS/MS spectra of BAR505 which loses one molecule of water. Panel C shows the MS^3^ spectra of BAR505 in BAR 502 treated mouse and the corresponding synthesized standard.

Quantitative LC-MS/MS analysis supported BAR505 as the predominant measured circulating metabolite in mouse plasma, with concentrations exceeding those of BAR502 and the other measured metabolites at the sampled time points (Figure 5).

**Figure 5.**
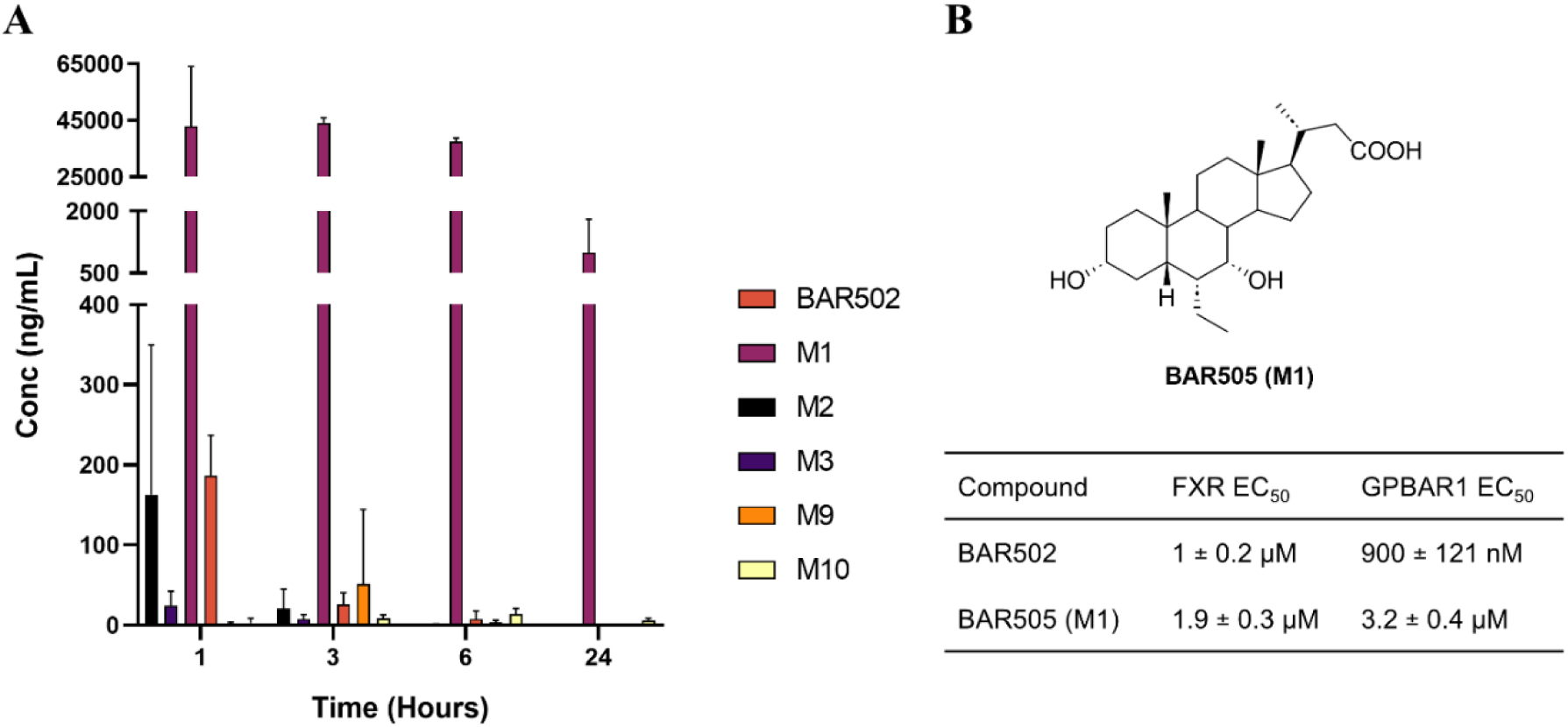
A) Quantitative analysis of metabolites in mice plasma obtained by LC-MS/MS. Data are expressed as mean ± SD. B) FXR and GPBAR1 efficacies of BAR502 and BAR505 obtained in transactivation assays on HepG2 and HEK293T, respectively.

Given its abundance in mouse plasma, BAR505 ability to activate FXR and GPBAR1 was also evaluated in cell-based transactivation assays and compared to that of the parent compound. BAR505 transactivated both receptors with EC_50_ values of 1.9 ± 0.3 µM on FXR) and 3.2 ± 0.4 µM on GPBAR1), compared with 1 ± 0.2 µM on FXR and 900 ± 121 nM on GPBAR1 for BAR502, indicating that BAR505 is a pharmacologically active metabolite.

### 3.4 Exploratory Profiling in Sprague–Dawley Rat Plasma

A non-GLP exploratory metabolite profiling study performed in male Sprague-Dawley rats gave further evidence of BAR505 as the main BAR502 metabolite. Plasma samples of rats treated orally by gavage with a single dose of 50 mg/kg BAR502 were assessed for the presence of potential Phase I and Phase II metabolites by LC-MS/MS analysis. Possible biotransformations, including alcohol-to-acid oxidation, glucuronidation, sulfation, glutathione conjugation, as well as taurine and glycine conjugations, were screened using full-scan (Q1) and product ion (MS/MS), in both positive and negative ionization modes. Only one metabolite was detected in rat plasma, corresponding to the oxidation of alcohol to acid (M**1**), which was structurally consistent with the BAR505 metabolite standard (Figure 6 and S4). Lack of detection of BAR502 itself does not exclude the possibility of its presence below the limit of detection.

**Figure 6.**
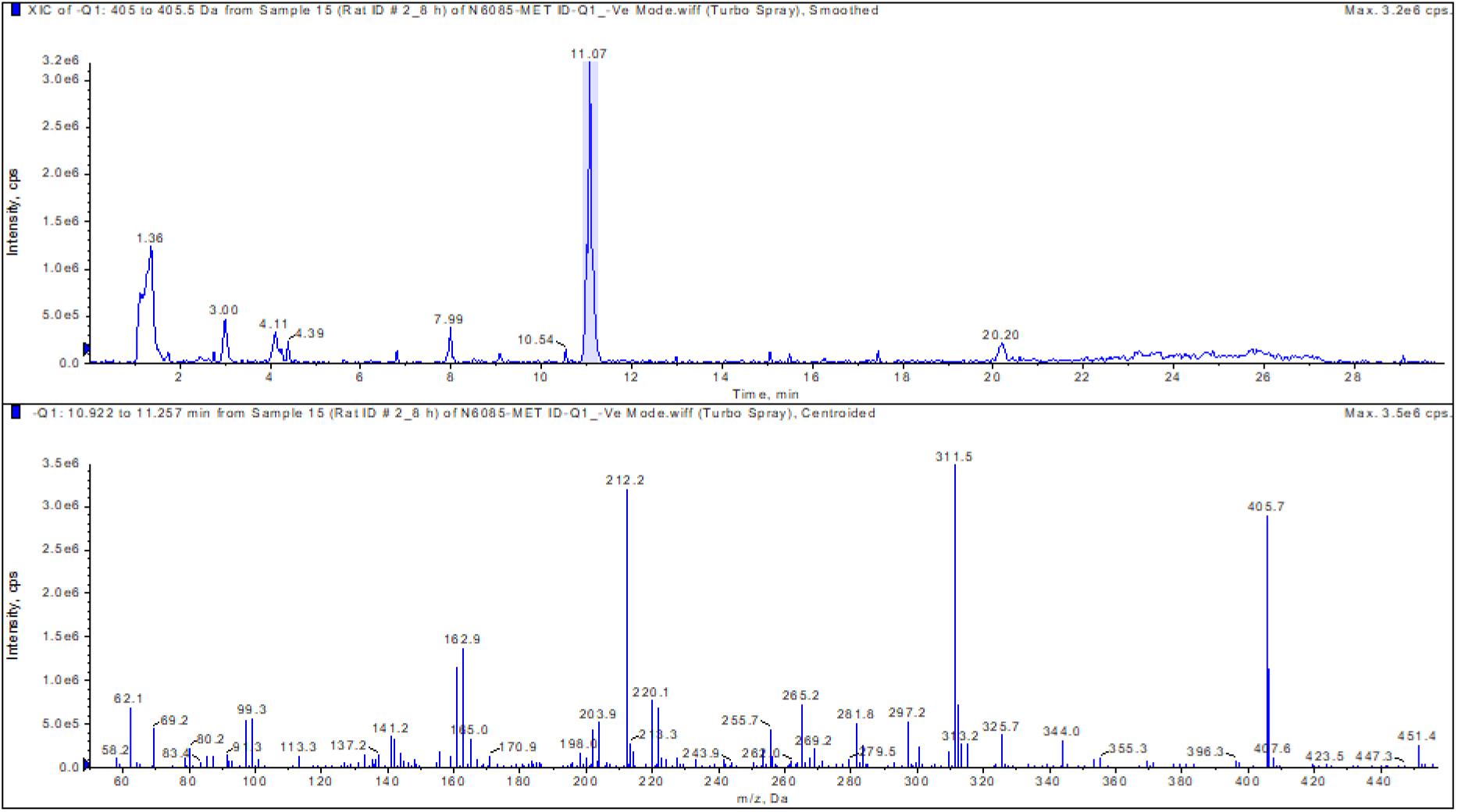
Representative XIC chromatogram and Q1 spectrum of the metabolite BAR505 (M-H^-^: 405.7), formed by the oxidation of alcohol to acid of BAR502 in Rat #2, 8 h, plasma sample.

### 3.5 Toxicokinetic of BAR502 and BAR505

Systemic exposure to BAR502 and its major metabolite BAR505 was evaluated at species-specific dose levels on Days 1 and 180 in Wistar rats and Beagle dogs. The design of each study presented species-specific dose levels and sampling schemes, as summarized below. Wistar rats received BAR502 at 25, 50, or 100 mg/kg/day and toxicokinetic profiles were evaluated on Days 1 and 180; Beagle dogs received BAR502 at 10, 30, or 100 mg/kg/day and toxicokinetic profiles were evaluated on Days 1 and 180. Plasma concentrations of both analytes were determined using validated LC-MS/MS methods, and toxicokinetic parameters were calculated by non-compartmental analysis (NCA). Rat toxicokinetic parameters were obtained by sparse-sampling with rotating satellite sub-cohorts and derived from composite concentration-time profiles, whereas in dogs, serial sampling was performed on the same individual subjects. The studies therefore provided information on parent and metabolite exposure, although differences in dose levels and sampling design should be considered when comparing the two species. TK was assessed in 60 satellite Wistar rats (3 or 9 per sex per group) and in the 40 Beagle dogs of the main/recovery study. The whole experimental design for TK of BAR502 is shown in Figure 7.

**Figure 7.**
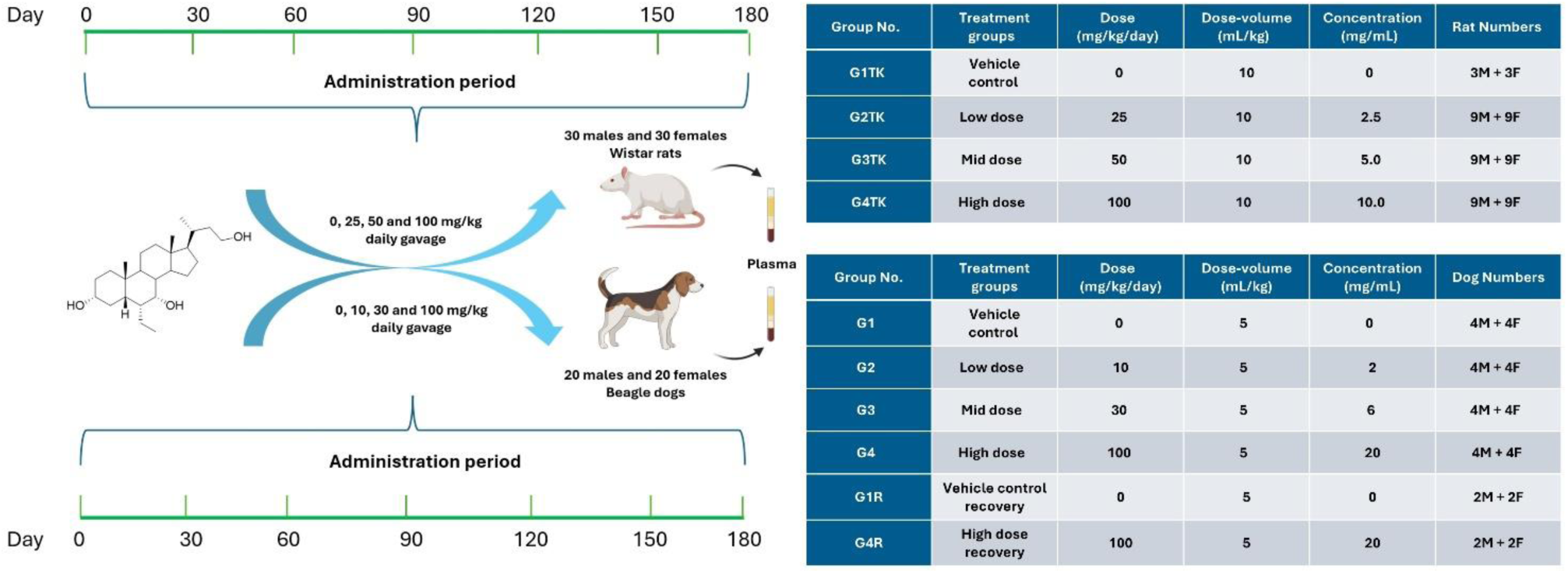
Experimental design for TK of BAR502.

#### 3.5.1 Wistar rats

In Wistar rats, BAR502 and BAR505 were quantified using validated methods G20682 and BP-G0054, respectively as detailed in SI (Table S2). Mean plasma concentration-time profiles after administration of 25, 50, and 100 mg/kg/day on Days 1 and 180 are shown in Figure 8.

**Figure 8.**
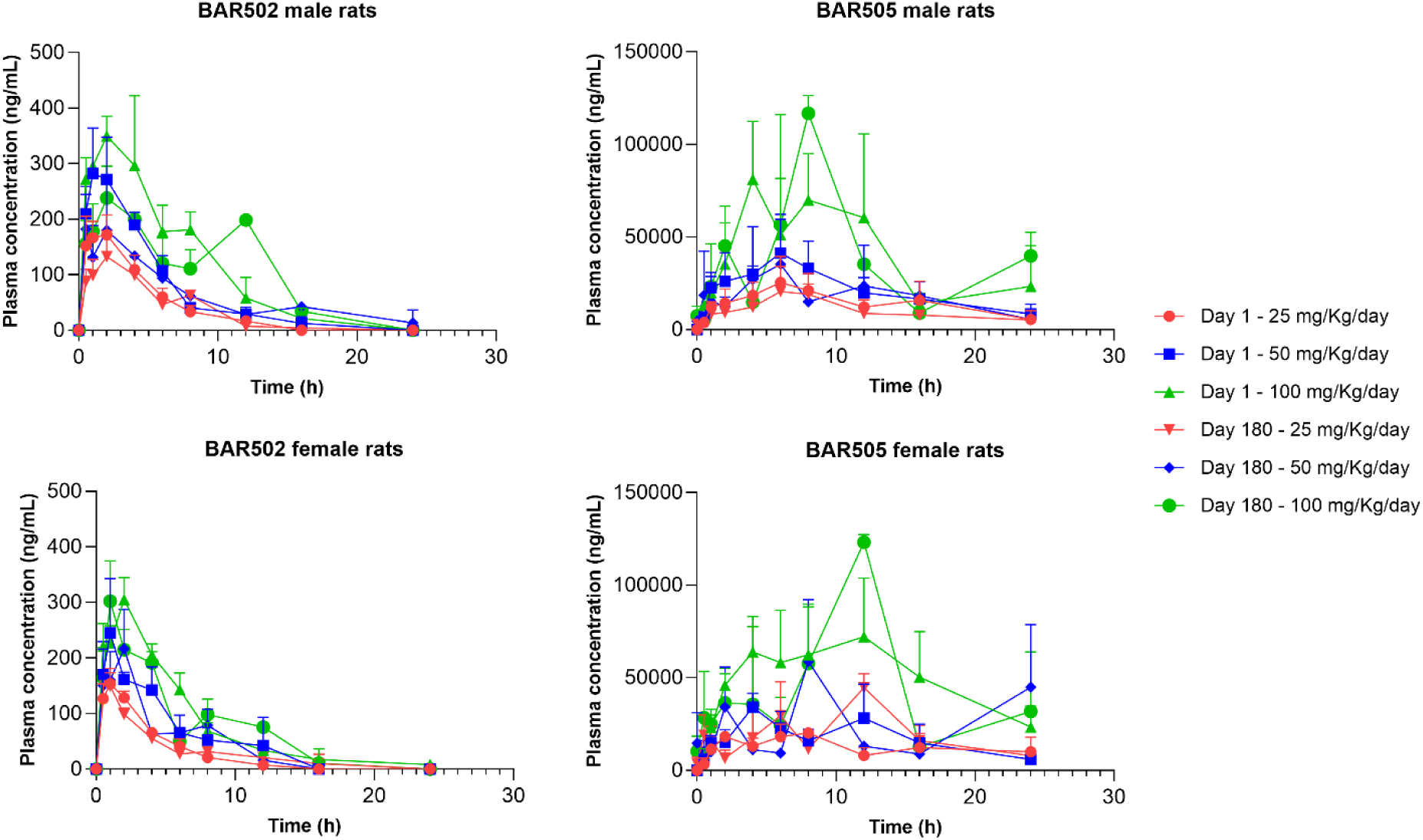
Mean plasma concentration-time profiles of BAR502 and BAR505 in Wistar rats. Data points are mean ± SD (n = 3 per sex and time point).

BAR502 exhibited rapid absorption with T_max_ ranging from 0.5 to 2.0 h post-dose and quantified from 12.0 to 24.0 h post-dose (T_last_) in both sexes at the tested dose levels, whereas T_max_ of BAR505 ranged from 4.0 to 12.0 h post-dose exhibiting slow metabolism and plasma concentrations were quantified till 24.0 h (T_last_) post dose in both sexes at the tested dose levels. As the dose of BAR502 increased, the increase in peak plasma concentration (C_max_) and plasma exposure (AUC_0-24h_) of BAR502 was in a less than dose proportional manner across all the dose levels in both sexes. The male to female exposure (AUC_0-24h_) ratios of BAR502 ranged from 1.16 to 1.43, suggesting that there was no apparent sex-related difference in exposures of BAR502 observed at the tested dose levels. On repeated daily oral gavage administration of BAR502, no propensity of accumulation was observed in both sexes at the tested dose levels. As the dose of BAR502 increased, the increase in peak plasma concentration (C_max_) of BAR505 was in a less than dose proportional manner from 25 to 50 mg/kg/day and in a more than dose proportional manner from 50 to 100 mg/kg in both sexes, except on Day 1 male rats at 50 to 100 mg/kg/day showed close to dose proportional increase. Following dose escalation of BAR502, the increase in plasma exposure (AUC_0-24h_) of BAR505 was in a less than dose proportional from 25 to 100 mg/kg/day in both sexes, except at 50 to 100 mg/kg/day females on Day 1 and males on Day 180 showing more than dose proportional increase. The male to female plasma exposure (AUC_0-24h_) ratios of BAR505 ranged from 0.53 to 1.21, suggesting that there were no apparent sex-related differences in exposures of BAR505 observed at the tested dose levels. On repeated daily oral gavage administration of BAR502, no propensity of accumulation of BAR505 was observed in both sexes at the tested dose levels. Nevertheless, group-specific increases were observed. For example, in female rats receiving 25 mg/kg/day, the Day 180/Day 1 ratios for BAR505 AUC_0-24h_ and C_max_ were 1.52 and 2.21, respectively (Table S5). These findings indicate increased exposure in selected groups rather than a consistent accumulation pattern across all groups. BAR505-to-BAR502 AUC_0-24h_ ratios ranged from 285.98 to 633.70 (Table S5).

3.5.2. Beagle Dogs

Forty Beagle dogs received BAR502 at 10, 30, or 100 mg/kg/day for 180 days, and toxicokinetic profiles were evaluated on Days 1 and 180. BAR502 and BAR505 were quantified using validated methods BP-G0247 and BP-G0248, respectively as detailed in SI (Table S3). The plasma concentration-time profiles of BAR502 and BAR505, following once-daily oral gavage administration of BAR502 at three dose levels to Beagle dogs on Days 1 and 180, are presented in Figure 9.

**Figure 9.**
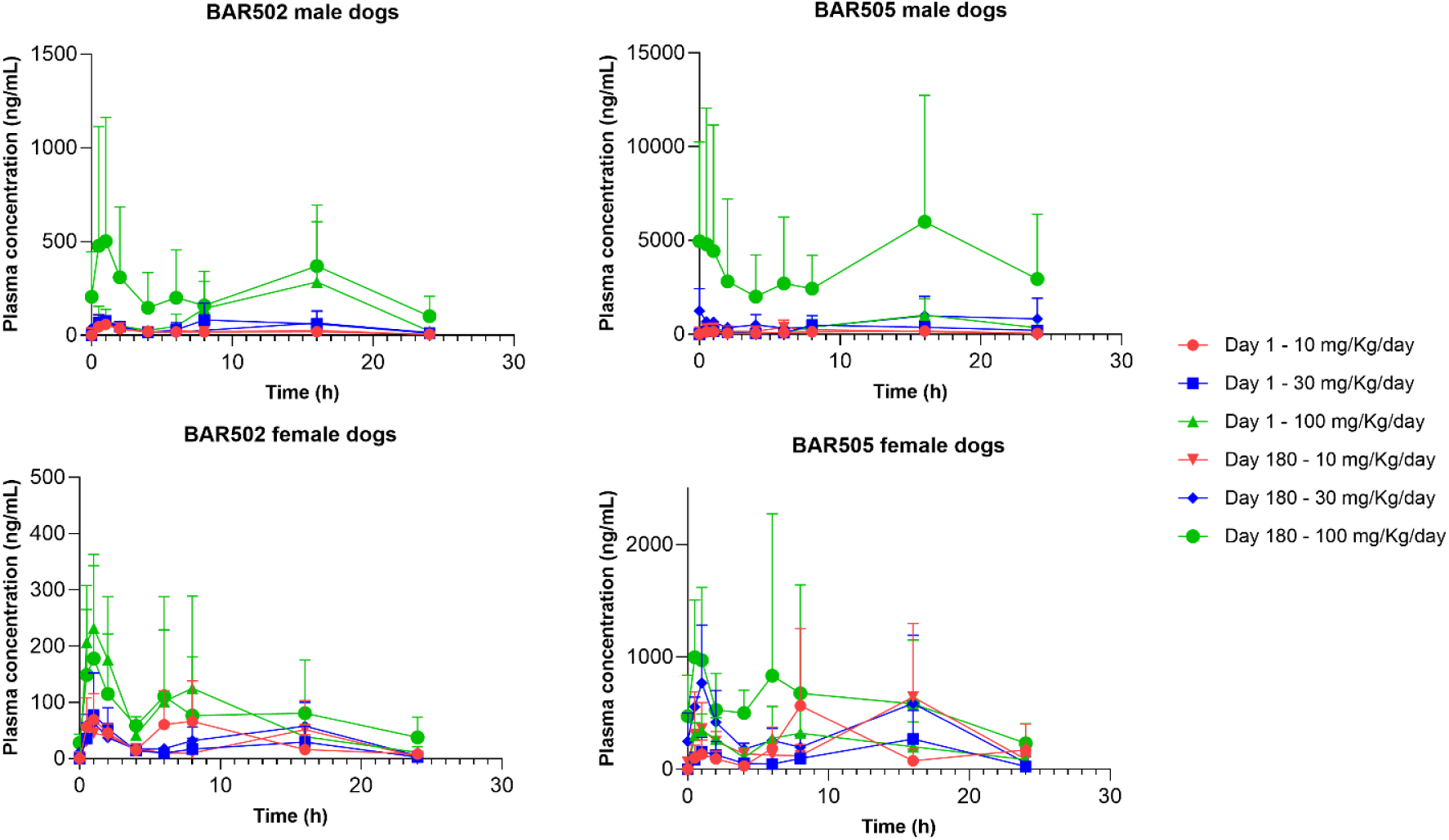
Mean plasma concentration-time profiles of BAR502 and BAR505 in Beagle dogs. Data points are mean ± SD (mean; for day 1 and 180 −10 and 30 mg/kg/day n=4/sex/time point, for day 1 and 180 −100 mg/kg/day n=6/sex/time point).

In Beagle dogs, the time for peak plasma concentration (T_max_) of BAR 502 ranged from 0.50 to16.00 h post dose in both sexes on Day 1, and from 0.00 (Predose) to 16.0 h post dose in both genders on Day 180. For BAR505, T_max_ ranged from 0.50 to 24.0 h on Day 1, in both genders across the tested dose levels. On Day 180, it ranged from 0.00 (pre-dose) to 24.0 h in males and from 0.00 (pre-dose) to 16.0 h in females. BAR 502 was quantified in the plasma samples till 16.0 to 24.0 h post-dose (T_last_) on Day1 and till 24.0 across the tested dose levels on Day 180. BAR505 was quantified till 24.0 h post dose in males and 16.0 to 24.0 h in females across the tested dose levels on Day 1 and T_last_ was quantified till 24.0 h in males and 16.0 to 24.0 h in females across the tested dose levels on Day 180. Both analytes remained quantifiable for up to 24 h, and their reported C_max_ ranges were 59.5-715 ng/mL and 270-8100 ng/mL, respectively (Table 4). C_max_ and AUC_last_ generally increased less than dose proportionally for both analytes, with exceptions for BAR502 in males on Day 180 and BAR505 in males on Day 180 (Table S9).

Sex differences and repeated-dose changes in exposure varied with dose. At 30 and 100 mg/kg/day, males generally had higher exposure than females, particularly for BAR505 on Day 180. BAR502 showed no consistent increase across dose and sex groups, although male exposure at 100 mg/kg/day increased approximately 1.89-fold by AUC_last_ (equal to AUC_0-24h_ only when T_last_ = 24 h). AUC_last_. BAR505 Day 180/Day 1 AUC_last_ ratios calculated from the displayed group means ranged from approximately 1.57 to 7.63, with the largest increase in males at 100 mg/kg/day. At 10 mg/kg/day, these ratios were approximately 1.57 in males and 1.78 in females. Metabolite (BAR505) to parent (BAR502) exposure (AUC_last_) ratios ranged from approximately 2.99 to 18.29 across Days 1 and 180 (Table S9).

#### 3.5.3 Comparison of Exposures After Repeated Dosing

Toxicokinetic studies demonstrated that in rats, BAR505-to-BAR502 AUC_0-24h_ ratios ranged from 286 to 634 across doses, sexes, and sampling days (Table S5). On day 180, BAR505 AUC_0-24h_ at 25, 50, and 100 mg/kg/day was 248413, 436393, and 936096 ng*h/mL in males and 467934, 570409, and 1080817 ng*h/mL in females, respectively. Neither analyte showed a consistent increase in AUC_0-24h_ with repeated dosing across rat dose groups. For BAR505, the day 180-to-day 1 ratios ranged from 0.71 to 0.97 in males and from 0.90 to 1.52 in females. On the other hand, for dogs, the day 180-to-day 1 AUC_last_ ratios for BAR505 were 1.57, 2.44, and 7.63 in males and 1.78, 2.56, and 2.84 in females at 10, 30, and 100 mg/kg/day, respectively. The greatest increase in BAR505 exposure occurred in male dogs at 100 mg/kg/day.

Comparison of Days 1 and 180 did not reveal consistent accumulation of BAR502 in either species. In rats, parent exposure at the end of treatment did not show a systematic increase across doses and sexes. Similarly, the dog results did not indicate consistent parent accumulation following prolonged administration. The behaviour of BAR505 differed between the two species. In rats, metabolite exposure on Day 180 varied with dose and sex, without a uniform increase across all treatment groups. Some groups showed higher exposure after repeated administration, whereas others showed comparable or lower exposure relative to Day 1. The rat findings therefore did not support a general pattern of metabolite accumulation. In dogs, BAR505 accumulation was reported on Day 180, although its extent differed among dose and sex groups (Day 180/Day 1 AUC_last_ ratios of group means = 1.57-7.63 for BAR505, all groups >1; 0.83-1.89 for BAR502). This contrasted with the absence of consistent accumulation of the parent compound and demonstrated that repeated-dose changes in BAR502 exposure did not fully describe those of its major metabolite. Overall, the toxicokinetic studies established systemic exposure to both BAR502 and BAR505 after the initial dose and following six months of treatment. BAR505 was a major contributor to circulating exposure in both species, while its relative abundance and repeated-dose behaviour differed between rats and dogs. These findings provide the exposure context for interpreting the accompanying toxicological and clinical pathology results and support monitoring both the parent compound and its major metabolite during the clinical development of BAR502.

### 3.6. Comparative clinical pathology

Clinical pathology was evaluated throughout the six-month treatment period and after recovery (Fig. 10). Across the endpoints assessed, no treatment-related changes were reported in either species. The findings are presented together below to distinguish the shared outcome from species-specific observations and sampling schedules.

**Figure 10.**
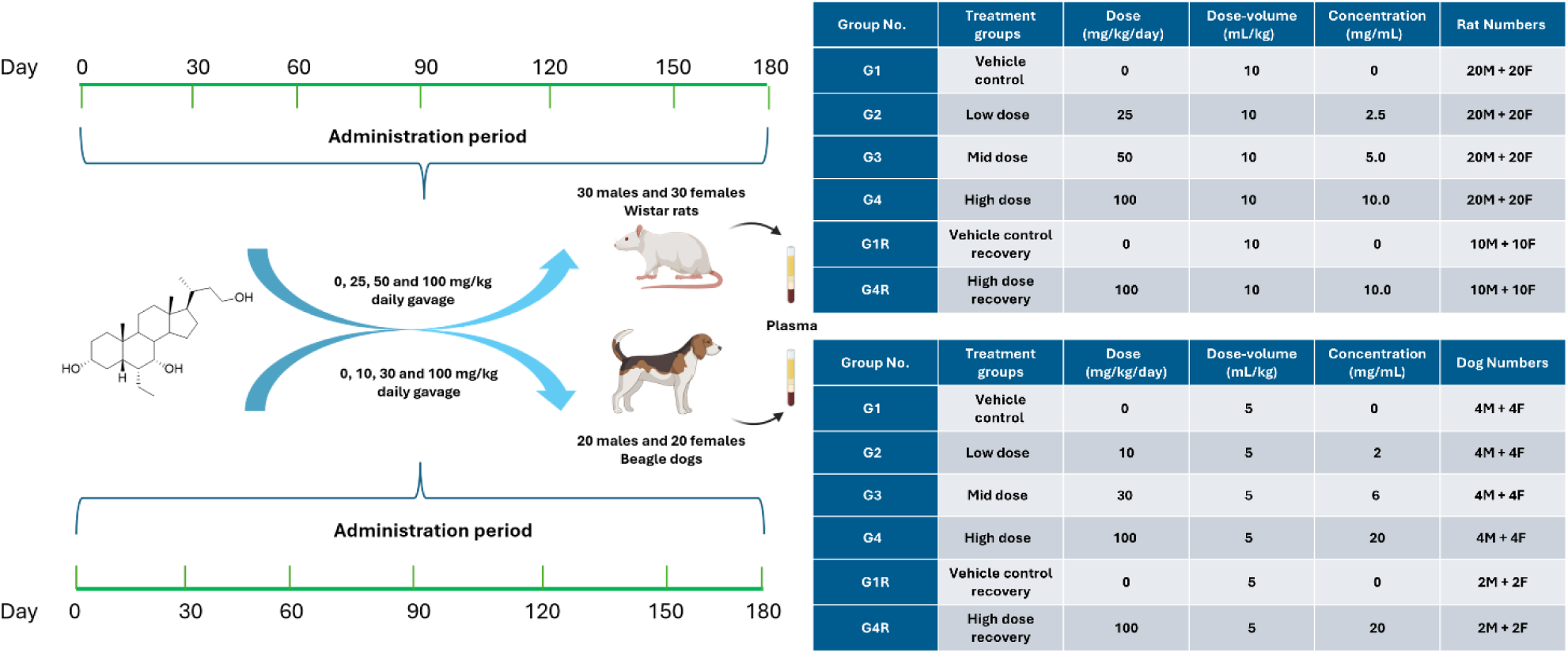
Experimental design for toxicity and clinical investigations of BAR502.

#### 3.6.1 Haematology and coagulation

Haematological assessments included Red Blood Cell count (RBC), Haemoglobin (HGB), Haematocrit (HCT), Mean Corpuscular Volume (MCV) and the additional parameters reported in the study tables (Tables S6 (rats) and S10 (dogs) in Supplementary). In Wistar rats, no treatment-related changes were observed in either sex at Month 3, terminal assessment or the end of recovery. Beagle dogs likewise showed no treatment-related haematological changes relative to the study controls at the scheduled assessments, which also included a pre-treatment evaluation. The findings did not indicate a treatment-related alteration in the measured erythrocyte parameters during repeated administration. Coagulation assessments supported the same overall conclusion. Prothrombin time and activated partial thromboplastin time showed no treatment-related changes in male or female rats or dogs during the main study or recovery period. Thus, the available haematological and coagulation findings were concordant between species, despite their different dose ranges and sampling schedules.

#### 3.6.2 Clinical chemistry

Clinical chemistry parameters including Alanine Aminotransferase (ALT), Alkaline Phosphatase (ALP), Albumin (ALB), and Albumin/Globulin ratio (A/G), together with the other parameters in the study panels are shown in SI (see Tables S7 (rats) and S11(dogs)). No treatment-related changes were reported in either species at the end of treatment or recovery.

In female Wistar rats, glucose on Day 92 was 6.72 ± 0.69 (control), 7.06 ± 0.60 (25), 7.92 ± 0.91 (50 mg/kg/day) and 8.06 ± 0.79 (100 mg/kg/day), i.e. +5%, +18% and +20%; the difference was absent on Day 182 (7.14 vs 7.39/7.25/7.37) and at recovery (6.65 vs 6.91). The female findings were considered incidental because it occurred at ≥50 mg/kg/day at Day 92 only, without associated findings at terminal collection. Total cholesterol in males at Day 91 was 2.03 ± 0.34 mmol/L in controls vs 2.54 ± 0.62, 2.40 ± 0.51 and 2.67 ± 0.53 (+25%, +18%, +32%), and at Day 181 2.25 ± 0.46 vs 2.58 ± 0.56, 2.41 ± 0.40 and 2.57 ± 0.43. In females, Day 92 triglycerides were 0.76 ± 0.37 vs 0.64 ± 0.26, 0.56 ± 0.20 and 0.60 ± 0.16 (−16% to −26%). These lipid differences showed no dose progression, and the remaining inter-group differences were attributed to normal biological variation. In Beagle dogs, inter-group differences were sporadic, lacked dose progression or fell within normal biological variation and were considered toxicologically insignificant. Taken together, the clinical chemistry findings did not reveal a consistent treatment-related pattern across species. Total cholesterol was higher in low-dose males (Day 90) and low-dose females (Day 181), triglycerides were lower in mid-dose males (Day 181) and lactate dehydrogenase (LDH) was higher in mid-dose females (Day 181); none of these differences showed dose progression. This interpretation refers to the measured clinical chemistry endpoints and does not replace evaluation of other toxicological outcomes. Cholesterol, triglyceride and LDH changes were rated toxicologically insignificant because they showed no dose progression (the highest-dose groups were not affected), and considered all other changes, including those reaching statistical significance, unrelated to treatment because they were sporadic, present pre-treatment or in vehicle controls, or within biological variation. Thus, statistical significance was limited to isolated dog comparisons, none was considered test item-related, so dog findings were classified as “toxicologically insignificant” and the rat glucose finding as “incidental”; no changes were reported as adverse.

#### 3.6.3 Urinalysis

Urinalysis included specific gravity, pH, protein, glucose, ketones, nitrite, urobilinogen, bilirubin, erythrocytes and leukocytes, together with urine volume and appearance. Sediment examination included crystals, epithelial cells and casts. Rat urine was collected at Month 3 (Day 91 for males and Day 92 for females) and at termination of treatment on Days 181 (males) and 182 (females) from all toxicity main group rats, as well as at the end of the recovery period on Day 209 from all toxicity recovery group rats. Dog assessments included a pre-treatment collection (Day −5) and the corresponding on-treatment and recovery evaluations. No treatment-related alterations were reported in the urinary parameters or sediment findings in either species. This outcome was consistent with the absence of treatment-related changes in the other clinical pathology panels (see Tables S8 (rats) and S12 (dogs) in SI).

### 3.7. Six-Month Toxicity in Wistar Rats

All animals survived to scheduled necropsy. No clinical sign was attributed to BAR502 at 25, 50 or 100 mg/kg/day: isolated findings (hair loss, corneal opacity, eye swelling) occurred in a few animals, including controls and TK satellite animals, without dose relationship. Ophthalmological examinations were normal at the end of treatment and recovery, apart from one incidental corneal opacity in a low-dose male (Days 176-181). Body weights and weekly body-weight gains were not affected by treatment in either sex; the few statistically significant differences versus control were sporadic and not dose-related. (Table S13 in Supplementary Materials) Food consumption was unaffected (differences of about 1-2 g/rat/day, incidental) (Table S14 in Supplementary Materials). No in-life finding was observed that could define a target organ, so the NOAEL was determined by the clinical pathology and histopathology findings described in 3.8.

#### 3.7.1 Anatomic pathology

There were no test item-related changes in terminal fasting body weight in either sex at the end of terminal or recovery phase. The females showed test item-attributed organ weight alterations involving kidney and liver with no such effect in males. The increased kidney weight, noted in the 100 mg/kg/day recovery females, was associated with tubular cast/basophilic tubules, microscopically and was considered test item related. However, the kidney weight change was not evident in 100 mg/kg/day females. Further, the higher liver weight noted in the ≥ 50 mg/kg/day females (including recovery) did not show any microscopic correlations and was completely reversible upon recovery. As for the histopathologic point of view, administration of the test item was associated with alterations in kidney (males and females) and liver (females). The incidences and severity of the significant findings are presented in table 5.

**Table 5.**
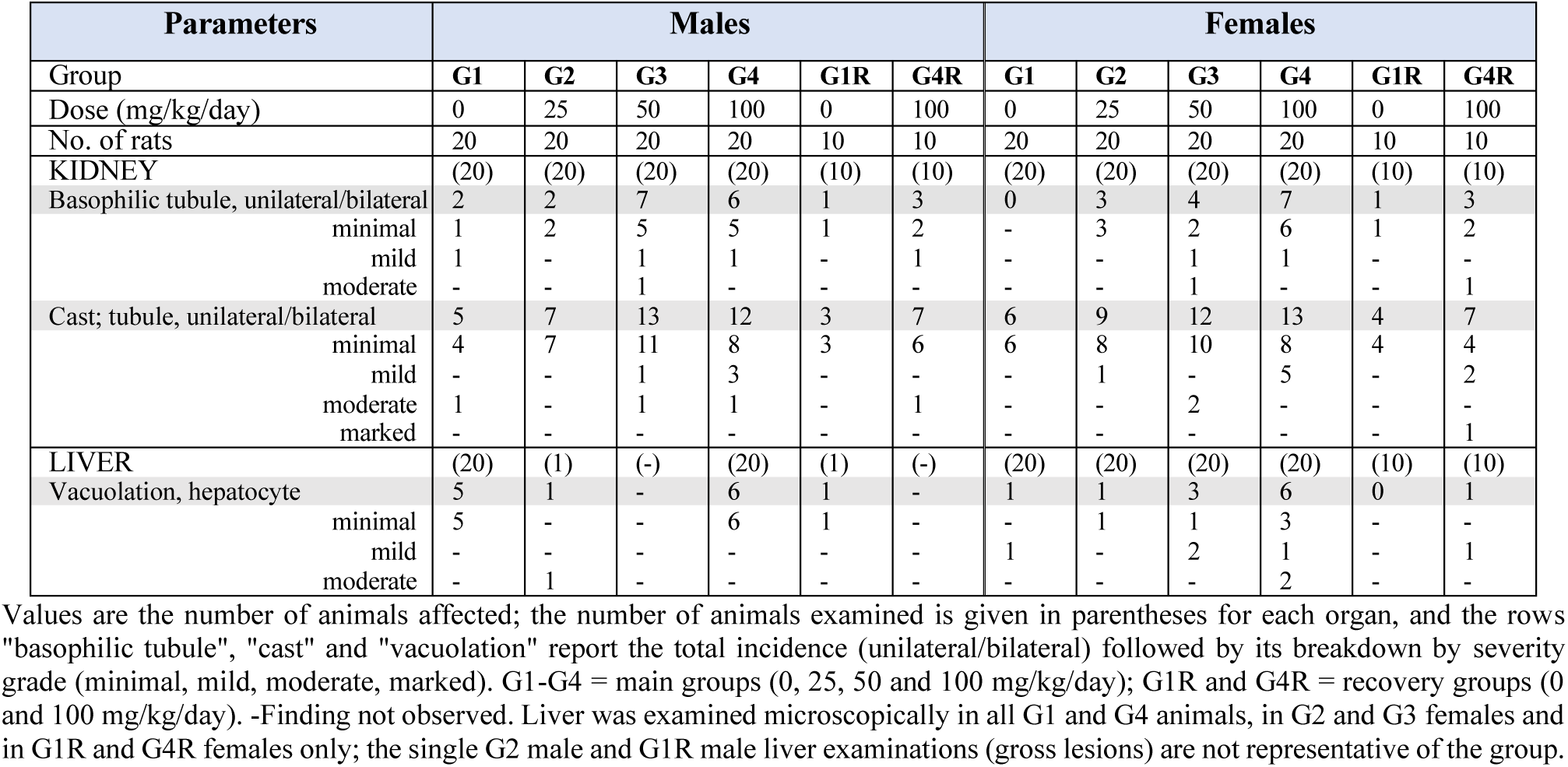
Incidence and severity of renal and hepatic histopathological findings in Wistar rats treated orally with BAR502 for 180 days, followed by a 28-day recovery period.

| **Parameters** | **Males** |  |  |  |  |  | **Females** |  |  |  |  |  |
|---|---|---|---|---|---|---|---|---|---|---|---|---|
| Group | **G1** | **G2** | **G3** | **G4** | **G1R** | **G4R** | **G1** | **G2** | **G3** | **G4** | **G1R** | **G4R** |
| Dose (mg/kg/day) | 0 | 25 | 50 | 100 | 0 | 100 | 0 | 25 | 50 | 100 | 0 | 100 |
| No. of rats | 20 | 20 | 20 | 20 | 10 | 10 | 20 | 20 | 20 | 20 | 10 | 10 |
| KIDNEY | (20) | (20) | (20) | (20) | (10) | (10) | (20) | (20) | (20) | (20) | (10) | (10) |
| Basophilic tubule, unilateral/bilateral | 2 | 2 | 7 | 6 | 1 | 3 | 0 | 3 | 4 | 7 | 1 | 3 |
| minimal | 1 | 2 | 5 | 5 | 1 | 2 | - | 3 | 2 | 6 | 1 | 2 |
| mild | 1 | - | 1 | 1 | - | 1 | - | - | 1 | 1 | - | - |
| moderate | - | - | 1 | - | - | - | - | - | 1 | - | - | 1 |
| Cast; tubule, unilateral/bilateral | 5 | 7 | 13 | 12 | 3 | 7 | 6 | 9 | 12 | 13 | 4 | 7 |
| minimal | 4 | 7 | 11 | 8 | 3 | 6 | 6 | 8 | 10 | 8 | 4 | 4 |
| mild | - | - | 1 | 3 | - | - | - | 1 | - | 5 | - | 2 |
| moderate | 1 | - | 1 | 1 | - | 1 | - | - | 2 | - | - | - |
| marked | - | - | - | - | - | - | - | - | - | - | - | 1 |
| LIVER | (20) | (1) | (-) | (20) | (1) | (-) | (20) | (20) | (20) | (20) | (10) | (10) |
| Vacuolation, hepatocyte | 5 | 1 | - | 6 | 1 | - | 1 | 1 | 3 | 6 | 0 | 1 |
| minimal | 5 | - | - | 6 | 1 | - | - | 1 | 1 | 3 | - | - |
| mild | - | - | - | - | - | - | 1 | - | 2 | 1 | - | 1 |
| moderate | - | 1 | - | - | - | - | - | - | - | 2 | - | - |

Values are the number of animals affected; the number of animals examined is given in parentheses for each organ, and the rows "basophilic tubule", "cast" and "vacuolation" report the total incidence (unilateral/bilateral) followed by its breakdown by severity grade (minimal, mild, moderate, marked). G1-G4 = main groups (0, 25, 50 and 100 mg/kg/day); G1R and G4R = recovery groups (0 and 100 mg/kg/day). -Finding not observed. Liver was examined microscopically in all G1 and G4 animals, in G2 and G3 females and in G1R and G4R females only; the single G2 male and G1R male liver examinations (gross lesions) are not representative of the group.

An increased incidence and severity of basophilic tubules and tubular cast was noted in male and female at 50 mg and 100 mg/kg/day, and a similar pattern remained evident at the end of recovery in the high-dose group. Hepatocellular vacuolation occurred in 6/20 females at 100 mg/kg/day and 1/20 concurrent controls at the end of treatment. It was observed in 1/10 treated females and 0/10 controls after recovery (Table 5). There was no accompanying degeneration or inflammation. Findings noted in liver at 100 mg/kg/day treated males or 50 mg/kg/day treated females were comparable to concurrent controls and hence were considered incidental.

In detail, the kidney tubular cast appeared as eosinophilic material (hyaline type) in the lumen of renal tubules. Some of the tubules showed accumulation of eosinophilic variably sized droplets in the cytoplasm of tubular cells. These tubular findings were accompanied by regeneration of the tubular epithelium (manifested as basophilic tubules). Occasional cystic and/or dilated tubules with eosinophilic intratubular casts were also noted. There was no evidence of any significant inflammatory response, interstitial fibrosis, or glomerular changes.

Tubular casts were observed in 5/20 (25%) control males and 6/20 (30%) control females. Their incidence was higher at 25 (7/20 male and 9/20 female) and 50 (13/20 male and 12/20 female) mg/kg/day in both sexes, with a statistically significant increase only in males at 50 mg/kg/day (13/20, 65%). At 25 mg/kg/day in both sexes and at 50 mg/kg/day only in females, comparisons with controls yielded p **>** 0.05.

The renal microscopic findings at 50 and 100 mg/kg/day were considered adverse. The rat NOAEL was 25 mg/kg/day.

### 3.8. Six-Month Toxicity in Beagle Dogs

No mortalities and no test item-related clinical signs were observed during the treatment and recovery periods. However, prolapse of the third-eyelid gland was observed in one 10 mg/kg/day female (a common finding in young dogs) with transient convulsions on Days 92, 93 and 124 in the same animal, without dose relationship; a biting injury of the left eye in one 100 mg/kg/day male and sparse hair loss in one control female. Physical, detailed clinical, neurological and ophthalmological examinations showed no abnormality attributable to treatment at any dose, in treatment or recovery groups. Body weights and body-weight gains were not significantly affected. Sporadic reductions in weekly gain were observed on single intervals (males at 10, 30 and 100 mg/kg/day on Days 169-176 and, at 30 and 100 mg/kg/day, on Days 85-92, 92-99, 99-106 and 120-127; females at 30 and 100 mg/kg/day on Days 120-127 and 148-155), together with an isolated increase at 100 mg/kg/day on Days 22-29; all were considered incidental (Table S16). Food consumption showed sporadic statistically significant decreases (more frequent in 30 and 100 mg/kg/day females, e.g. 12 and 10 days respectively, fewer in males) without parallel body-weight loss and were not considered test item-related; consumption was comparable to controls during recovery (Table S16). ECG heart rate, RR, QT and QTc were not affected, except for a QT increase in 100 mg/kg/day females on Day 3 considered incidental (single sex, no dose relationship) (Table S15).

#### 3.8.1 Anatomic pathology

Terminal body weights, organ weights, gross pathology, and histopathology showed no test item-related findings (Tables S17 (rats) and S18 (dogs)); the higher relative kidney weight in treated males at Day 181 was considered toxicologically insignificant because it was not associated with microscopic changes, and all other isolated findings were incidental. The Beagle NOAEL was 100 mg/kg/day, the highest dose tested.

### 3.9. Comparative Toxicity and Systemic Exposure at the NOAELs

Table 6 summarizes the in-life, clinical pathology and anatomic pathology evaluations in the two species. Table 7 reports the Day 180 systemic exposures at the respective NOAELs for BAR502 and BAR505.

**Table 6.** Summary of toxicity findings and NOAEL in the 180-day oral toxicity studies of BAR502 in Wistar rats and Beagle dogs.

| **Parameter** | **Wistar rats (G20684)** | **Beagle dogs (G20685)** |
|---|---|---|
| Treatment duration | 180 days, followed by a 28-day recovery (control and 100 mg/kg/day) | 180 days, followed by a 28-day recovery (control and 100 mg/kg/day) |
| Doses (mg/kg/day) | 25, 50, 100 | 10, 30, 100 |
| Mortality, clinical signs | None | None |
| Body weight, food consumption | No treatment-related effect | Sporadic decreases in food consumption. No persistent effect on body weight. |
| Ophthalmology, ECG, neurological examination | No treatment-related ocular findings (ECG and neurological examination not performed) | No treatment-related findings |
| Haematology, coagulation | No treatment-related changes | No treatment-related changes |
| Clinical chemistry | No toxicologically relevant changes | No toxicologically relevant changes (isolated cholesterol, triglyceride and LDH variations without dose progression) |
| Urinalysis | No treatment-related changes | No treatment-related changes |
| Organ weights | Kidney: higher absolute weight in G4R females only; liver: +10-15% in females at ≥50 mg/kg/day (reversible)<br>Kidney: increased weight in high-dose recovery females.<br>Liver: increased weight (+10-15%) in females at ≥50 mg/kg/day (reversible). | Higher relative kidney weight in treated males at Day 181; not toxicologically significant |
| Gross pathology | No treatment-related findings | No treatment-related findings |
| Renal tubular casts | Increased incidence/severity at 50 and 100 mg/kg/day; not fully reversed after recovery | No treatment-related findings |
| Basophilic renal tubules | Increased incidence/severity at 50 and 100 mg/kg/day; not fully reversed after recovery | No treatment-related findings |
| Liver histopathology | Non-adverse hepatocellular vacuolation in high-dose females. Incidence decreased after recovery. | No treatment-related findings |
| Sexes affected | Both males and females (kidney) | None |
| Target organ | Kidney | None |
| NOAEL | NOAEL: 25 mg/kg/day | NOAEL: 100 mg/kg/day (highest dose tested; no adverse effect at any dose) |

Doses in mg/kg/day. NOAEL = no-observed-adverse-effect level; G4R = 100 mg/kg/day recovery group.

**Table 7.** Systemic exposure to BAR502 and BAR505 at the NOAEL in rats and in dogs on Day 180.

| **Species** | **Dose<br>(mg/kg/day)** | **Sex** | **BAR502 C<sub>max</sub><br>(ng/mL)** | **BAR502 AUC<br>(ng\*h/mL)** | **BAR505 C<sub>max</sub><br>(ng/mL)** | **BAR505 AUC<br>(ng\*h/mL)** |
|---|---|---|---|---|---|---|
| Wistar rat | 25 (NOAEL) | Male | 133 | 853 | 20569 | 248413 |
|  |  | Female | 156 | 738 | 44659 | 467934 |
| Beagle dog | 100 (NOAEL) | Male | 715 | 5530 | 8100 | 88500 |
|  |  | Female | 261 | 1790 | 1700 | 13100 |

Values are group means (rat: composite profile, n = 3 per time point; dog: n = 6 per sex). AUC = AUC<sub>0-24h</sub> in rats and AUC<sub>last</sub> in dogs. C<sub>max</sub> = maximum observed plasma concentration.

## 4. Discussion and Conclusion

BAR502 was administered once daily by oral gavage for six months to Wistar rats at 25, 50, or 100 mg/kg/day and to Beagle dogs at 10, 30, or 100 mg/kg/day. The preceding in vitro metabolism studies with microsomal and S9 fractions, together with the synthesis of authentic reference standards, supported the identification and LC-MS/MS quantification of BAR505 (M**1**) as the major circulating metabolite of BAR502.

The toxicokinetic results show why BAR505 should be considered when interpreting repeated-dose exposure. Its AUC_0-24h_ was approximately 286-634 times that of BAR502 in rats. In dogs, the Day 180-to-Day 1 BAR505 AUCₗₐₛₜ ratio reached 7.63 in males at 100 mg/kg/day, the largest change observed. BAR502 showed no consistent increase after repeated dosing in either species. The high relative exposure to BAR505 in rats and its increase after repeated administration in dogs support quantification of both analytes in clinical pharmacokinetic studies.

In Wistar rats’ toxicity study, no deaths, treatment-related clinical signs, or ophthalmological abnormalities were observed. Body weight, body weight gain, and food consumption were unaffected during treatment and recovery. No treatment-related changes were observed in haematology, coagulation, clinical chemistry, urinalysis, terminal fasting body weight, or gross pathology. Treatment-related microscopic findings were confined to the kidneys in both sexes and the liver in females. At 50 and 100 mg/kg/day, the incidence and/or severity of renal tubular casts and basophilic tubules increased in both sexes. The multifocal tubular changes included eosinophilic hyaline casts, variably sized eosinophilic droplets in the cytoplasm of some tubular epithelial cells, and occasional tubular dilatation. Basophilic tubules reflected epithelial regeneration. There was no significant inflammation, interstitial fibrosis, or glomerular injury. At the end of recovery, tubular casts and basophilic tubules remained more frequent in both sexes at 100 mg/kg/day than in concurrent recovery controls. Females in this group also had increased kidney weight. The renal microscopic findings at 50 and 100 mg/kg/day were considered adverse, whereas those at 25 mg/kg/day were comparable to concurrent controls and were considered incidental. Accordingly, the rat NOAEL was 25 mg/kg/day. Liver weights were increased in females at 50 and 100 mg/kg/day and in females at 100 mg/kg/day at the end of recovery, without a consistent histopathological correlate. Treatment-related hepatocellular vacuolation was observed in females at 100 mg/kg/day at the end of treatment, without accompanying degeneration or inflammation, and resolved completely by the end of recovery. The 180-day repeated dose study in Beagle dogs demonstrated no deaths or treatment-related clinical signs during the treatment or recovery period. Occasional decreases in food consumption and associated reductions in body weight gain were considered treatment-related and non-adverse. Physical, neurological, and ophthalmological examinations and ECG assessments revealed no treatment-related abnormalities. No treatment-related changes were observed in clinical pathology, including liver enzyme activities, terminal fasting body weight, organ weights, gross or microscopic pathology. The dog NOAEL was 100 mg/kg/day, the highest dose tested.

Overall, the kidney was the principal target organ for toxicity in rats after six months of oral BAR502 administration. The lesions were characterised by multifocal tubular cast formation and epithelial regeneration and remained evident at the end of recovery at 100 mg/kg/day. The presence of tubular casts and basophilic tubules in concurrent controls raises the possibility that treatment exacerbated background tubular lesions. The involvement of both sexes and the hyaline morphology of the casts argue against classical α_2_u-globulin nephropathy as a common explanation for the renal findings. No treatment-related renal lesions were observed in dogs up to 100 mg/kg/day.

At the respective NOAELs on Day 180, systemic exposure to BAR502 was higher in Beagle dogs. Peak BAR505 concentrations were approximately 2.5-fold higher in male Wistar rats and 26-fold higher in female Wistar rats than in dogs of the corresponding sex (Table 7). This interspecies differences in the relative exposure to the parent compound and its metabolite support measuring both analytes in clinical pharmacokinetic studies. Within the rat study, Day 180 BAR505 AUC₀–₂₄ in females at 25 mg/kg/day exceeded that in males at 50 mg/kg/day, the lowest dose with adverse renal findings. The group-level data therefore provide no clear common plasma exposure threshold across sexes. Because BAR502 exposure also rose with dose, the data cannot distinguish the contribution of the parent compound from that of BAR505.

Indeed, the tubular lesions were unaccompanied by treatment-related changes in the measured renal clinical chemistry endpoints or urinalysis.

Published clinical safety data for chenodeoxycholic acid (CDCA),(Kisanuki et al. 2025) an endogenous bile acid FXR agonist, have not identified a clear renal safety signal. In the phase 3 REGENERATE trial,({U.S. Food and Drug Administration}. 2023; Sanyal et al. 2023) adjudicated acute kidney injury was numerically more frequent with 6-ECDCA (obeticholic acid, OCA, the semisynthetic 6α-ethyl derivative of CDCA) than with placebo (1.5% with placebo, 2.5% with OCA 10 mg, and 2.9% with OCA 25 mg), although direct nephrotoxicity was not established. Experimental models of obstructive cholestasis show that accumulation of bile acids in renal tubular epithelial cells can contribute to tubular injury. Whether a similar mechanism contributed to tubular cast formation in BAR502-treated rats remains uncertain, and the available evidence does not establish an FXR-mediated class effect.(Fickert et al. 2013; Ghallab et al. 2024).

The reported findings characterize long-term nonclinical safety and provide exposure data for clinical interpretation. BAR502 has entered clinical evaluation in a first-in-human, single-centre, two-part Phase I study conducted in healthy subjects (NCT06705998) ({BAR Pharmaceuticals s.r.l.} 2024) to investigate safety, tolerability, pharmacokinetics, and pharmacodynamics in healthy subjects following single and multiple ascending oral doses. The study includes a randomized, double-blind, placebo-controlled single ascending dose (SAD) phase, from 3 to 60 mg/day, followed by a multiple ascending dose (MAD) phase at 20 mg/day for 12 days.

## CRediT authorship contribution statement

Chiara Cassiano: pharmacokinetics, and MS experiments, Conceptualization. Pasquale Rapacciuolo: Synthesis, Conceptualization. Maria Chiara Monti: Conceptualization, writing, Data curation. Valentina Sepe: Data curation. Angela Zampella: Review & editing, Supervision, Resources. Stefano Fiorucci: Review & editing, Supervision, Resources.

All the authors contributed to manuscript writing and approved the final version.

## Data availability

The data underlying this article are contained within proprietary GLP study reports held by BAR Pharmaceuticals, SRL, Italy (Study Nos. G20682, BP-G0054, BP-G0247, BP-G0248, G20684, G20685, AD-N0103). Data will be shared on reasonable request to the corresponding author subject to applicable confidentiality and data sharing agreements.

## Ethics approval

The six-month oral studies in Wistar rats and Beagle dogs were conducted at Adgyl Lifesciences Private Limited, Bengaluru, India (CPCSEA registration no. 2/PO/RcBi/SL/1999/CCSEA). For the dog study, the in-life phase was performed at Palamur Biosciences Private Limited, Mahabubnagar, Telangana, India (CPCSEA registration no. 1312/RO/RcBiBt-S/RcBiBt-L/09/CPCSEA). Bioanalysis was conducted at Eurofins Advinus Biopharma Services India Private Limited, Bengaluru, India. The reported compliance framework included the following:

- OECD Principles of Good Laboratory Practice [C(97) 186/Final].
- US FDA Good Laboratory Practice for Nonclinical Laboratory Studies (21 CFR Part 58)
- Standard Operating Procedures of test site.

**Animal ethics.** All studies were conducted at test facilities accredited by AAALAC International and in compliance with the guidelines of the Committee for Control and Supervision of Experiments on Animals (CPCSEA, India) and with the *Guide for the Care and Use of Laboratory Animals* (NRC, 2011), as stated in the AAALAC accreditation of the dog test site. The six-month rat study (G20684) was approved by Institutional Animal Ethics Committee (IAEC; proposal no. 010/May 2022, 27 May 2022). The six-month dog study (G20685) was approved by IAEC of Palamur Biosciences (proposal no. PAL/IAEC/2022/09/01/07, as corrected by study plan Amendment 1). The in-life phase of the study was performed at Palamur Biosciences Private Limited (Telangana, India). The single-dose pharmacokinetic study in male Sprague-Dawley rats (AD-N0103) was performed at Adgyl Lifesciences under a protocol approved by IAEC (proposal no. 010/May 2022, 27 May 2022). Raw data, authorized copy of the Study Plan, Study Plan amendment, draft and final phase reports are archived at the archiving facility, Adgyl Lifesciences Private Limited.

## Supplementary materials

Supplementary material associated with this article can be found, in the online version.

