## Supplementary Material for "BAR502 Biotransformation and Six-Month Oral Toxicity and Toxicokinetic in Wistar Rats and Beagle Dogs"

E-mail address: valentina.sepe@unina.it




| | |
|---|---|
| Table of contents | S1 |
| Figure S1 | S2 |
| Figure S2 | S3 |
| 1. Chemistry | S4 |
| Figure S3 | S9 |
| 2. Metabolite Profiling of BAR502 in S-D Rat Plasma | S10 |
| Table S1 | S10 |
| 3. Validation of analytical methods in Wistar rats and Beagle dogs plasma | S11 |
| Table S2 | S15 |
| Table S3 | S16 |
| Table S4 | S17 |
| Table S5 | S19 |
| Table S6 | S21 |
| Table S7 | S25 |
| Table S8 | S28 |
| Table S9 | S30 |
| Table S10 | S31 |
| Table S11 | S35 |
| Table S12 | S38 |
| Table S13 | S40 |
| Table S14 | S41 |
| Table S15 | S42 |
| Table S16 | S43 |
| Table S17 | S44 |
| Table S18 | S45 |

Methodological Notes & Compliance Summary S45

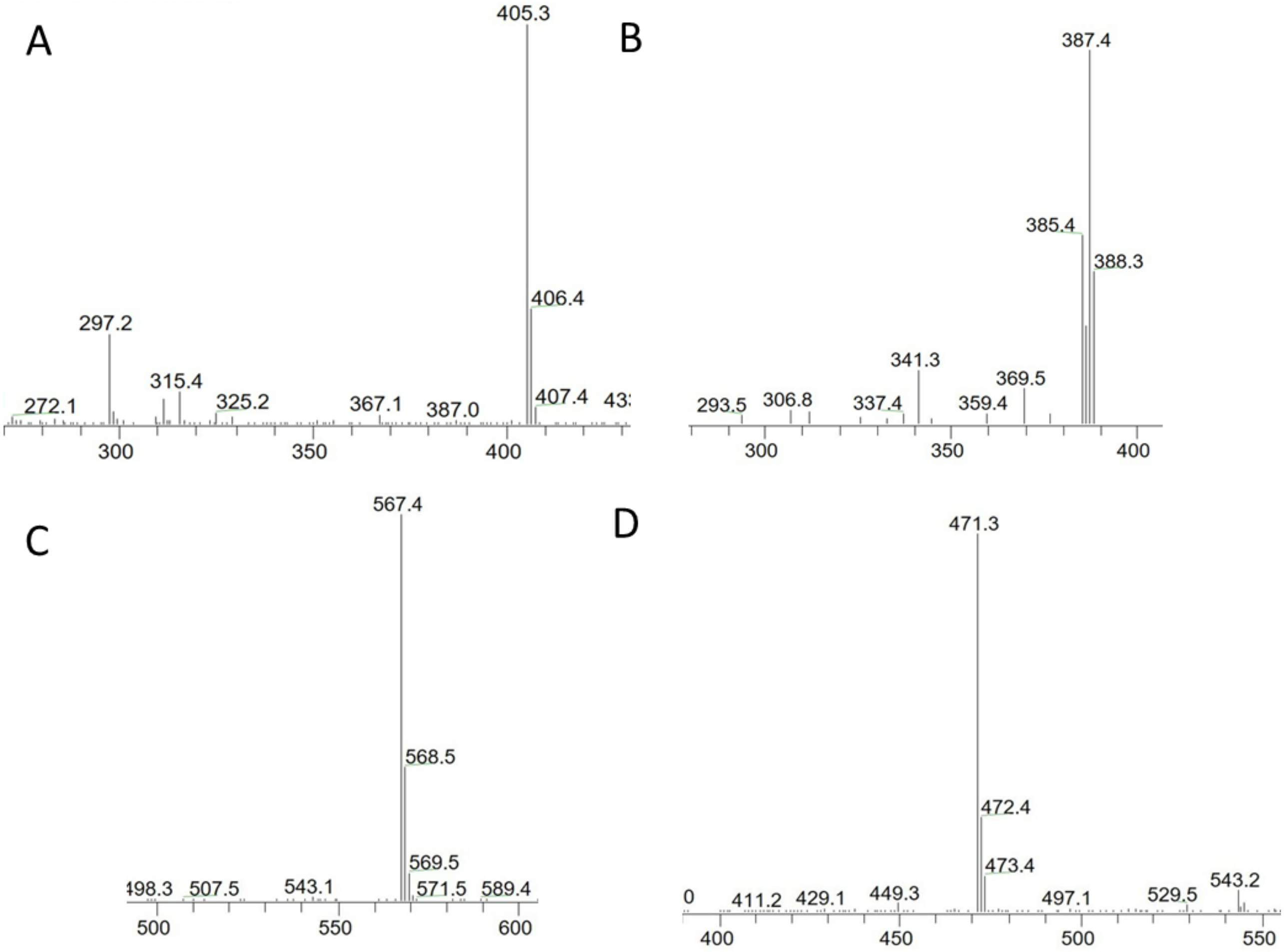


**Figure S1**. *In vitro* BAR502 metabolism profiling. Panel A shows the negative full MS of the chromatographic peak at 5.36 min of Figure 2 and Panel B shows the MSMS spectrum of the precursor ion at m/z 405.3. Panel C shows the negative full MS of the chromatographic peak at 4.50 min of Figure 2 and Panel D shows the negative full MS of the chromatographic peak at 5.03 min of Figure 2.

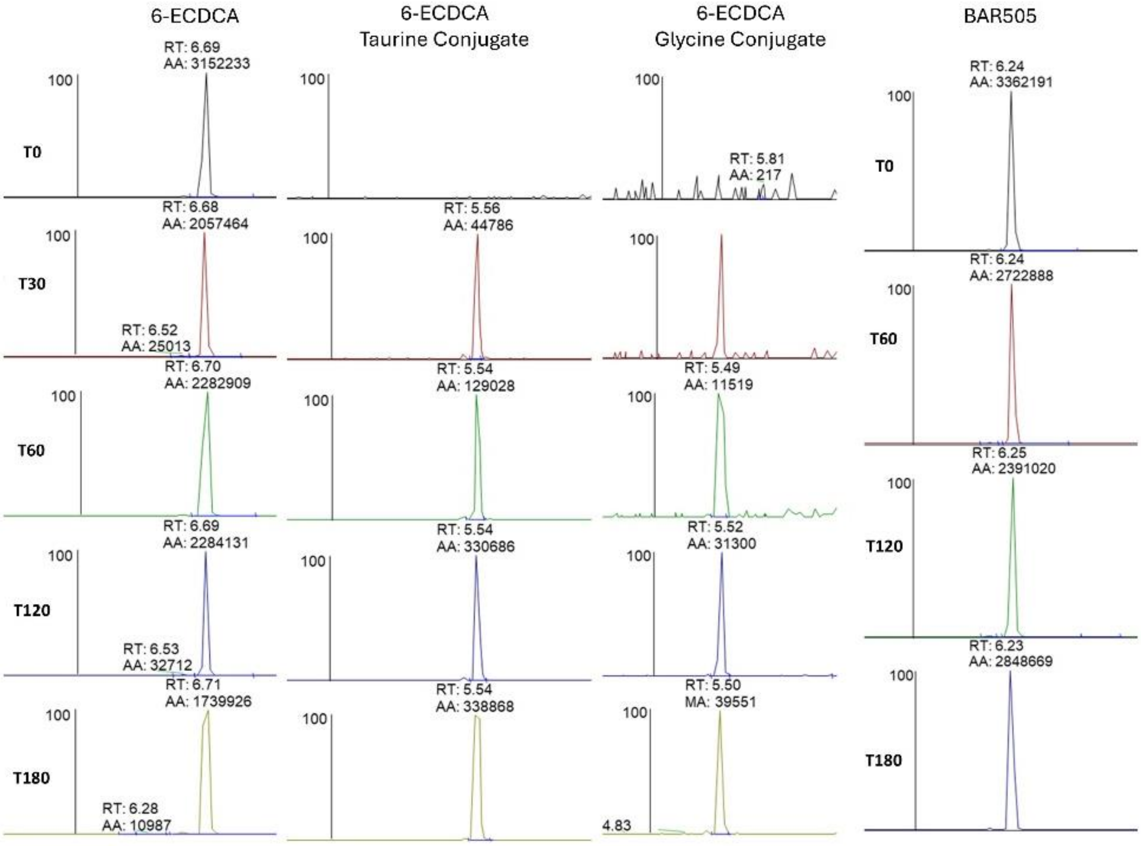


**Figure S2**. 6-ECDCA metabolism analysis upon S9 fraction treatment to prove the integrity of the enzymatic systems. The extracted ion chromatograms show the decrease of the amount of 6-ECDCA during time and the corresponding increase of its tauro and glyco-conjugates. The S9 fraction incubation of BAR505 showing that BAR505 remained unmodified up to 180 min.

**1. Chemistry**. High-resolution electrospray ionization mass spectrometry (ESI-MS) spectra were performed with an LTQ-XL equipped with an Ultimate 3000 HPLC system (Thermo Fisher Scientific) mass spectrometer. NMR spectra were obtained on a Bruker 400 spectrometer ($^1H$ at 400, $^{13}C$ at 100 MHz), recorded in $CDCl_3$ ($\delta_H = 7.26$ and $\delta_C = 77.0$ ppm) and $CD_3OD$ ($\delta_H = 3.30$ and $\delta_C = 49.0$ ppm). Detected signals were in accordance with the proposed structures. Coupling constants (J values) are given in hertz (Hz), and chemical shifts ($\delta$) are reported in ppm and referred to $CHD_2OD$ and $CHCl_3$ as internal standards. Spin multiplicities are given as s (singlet), br s (broad singlet), d (doublet), t (triplet), or m (multiplet).

High-Performance Liquid Chromatograph (HPLC) with differential refractometer detector was used for the purity valuation of each standard. High-Performance Liquid Chromatography was equipped with isocratic pump Azura Knauer (pump P6.1L), Differential Refractometer (Waters R401) and PC based data system with Clarity version 8.3. Reaction progress was monitored by thin-layer chromatography (TLC) on Alugram silica gel G/UV254 plates. Silica gel MN Kieselgel 60 (70-230 mesh) from Macherey-Nagel Company was used for column chromatography. All chemicals were obtained from Zentek, Inc. Silica gel (200-400 mesh) from Macherey-Nagel Company was used for flash chromatography. All chemicals were obtained from Sigma-Aldrich, Inc. BAR502 was supplied by BAR Pharmaceuticals s.r.l. (99.9% purity). Solvents and reagents were used as supplied by commercial sources with the following exceptions. Dichloromethane and tetrahydrofuran were distilled from calcium hydride immediately prior to use. $CH_3OH$ was dried from magnesium methoxide as follows. Mg turnings (5 g) and iodine (0.5 g) were refluxed in $CH_3OH$ (50-100 mL) until all the Mg reacted. The mixture was diluted (up to 1 L) with reagent-grade $CH_3OH$, refluxed for 2-3 h, and then distilled under $N_2$.

All reactions were carried out under argon atmosphere using flame-dried glassware. The purity of all final compounds was determined in the range 96.5-99.9% by analytical HPLC as detailed below.

#### 1.1. Organic Synthesis

**2,3,4-tri-O-acetyl-α-D-glucopyranuronic acid methyl ester trichloroacetimidate (11)**. To a solution of D-glucurono-γ-lactone in $CH_3OH$, $CH_3ONa$ (2.5 mol %) was added at rt. Upon addition, the solution went rapidly from uncolored to clear yellow and was left to stir for 5 h. The reaction mixture was then evaporated under *vacuum* and subjected to the next step without further purification. Acetic anhydride (6.5 eq) was added to the crude residue at 0 °C followed by $HClO_4$ (0.1 eq). The reaction mixture was left stirring for 2 h and then left standing at -18 °C overnight. The crystals formed were filtered off and washed with $CH_3OH$. The filtered solution was neutralized with saturated aqueous $NaHCO_3$ solution, extracted with $CHCl_3$, dried over anhydrous $Na_2SO_4$ and concentrated. Both the filtered solid and the extracted residue were recrystallized in EtOH to afford methyl 1,2,3,4-tetra-O-acetyl-β-D-glucuronate. The selective C-1 deacetylation was carried out as follows. Tributyltin methoxide (1.12 eq) was added to a $CH_2Cl_2$ solution of the tetraacetyl intermediate. The reaction was stirred and refluxed overnight. The mixture was washed twice with HCl 10% v/v and then with $H_2O$. The organic phase was dried over anhydrous $Na_2SO_4$, filtered and concentrated. Crude flash silica column purification with hexanes/EtOAc 1:1 v/v to afford methyl 1-hydroxy-2,3,4-tri-O-acetyl-β-D-glucuronate. To a $CH_2Cl_2$ solution of methyl 1-hydroxy-2,3,4-tri-O-acetyl-β-D-glucuronate, trichloroacetonitrile (5 eq) was added at 0 °C. After 30 min, 1,5-diazabiciclo(5.4.0)undec-7-ene (DBU) (0.3 eq) was also added dropwise. Upon DBU addition, the reaction colour darkened progressively. After 8 h, the reaction was simply concentrated under *vacuum* and purified by flash silica column purification in hexanes/EtOAc 7:3 v/v to afford pure 2,3,4-tri-O-acetyl-α-D-glucopyranuronic acid methyl ester trichloroacetimidate (**11**) as a slightly yellow crystal (82% yield). $^1H$ NMR ($CDCl_3$, 400 MHz): δ 8.73 (s, 1H, NH), 6.64 (d, 1H, *J* = 3.6 Hz, H-1), 5.63 (t, 1H, *J* = 10 Hz, H-3), 5.27 (t, 1H, *J* =10 Hz, H-4), 5.16 (dd, 1H, *J* = 3.6 Hz, 10 Hz, H-2), 4.49 (d, 1H, *J* =10 Hz, H-5), 3.75 (s, 3H, $CO_2CH_3$), 2.05 (s, 3H, OAc), 2.04 (s, 3H, OAc), 2.02 (s, 3H, OAc). $^{13}C$ NMR ($CDCl_3$, 100 MHz): δ 169.78 (C═O), 169.72 (C═O), 169.47 (C═O), 167.14 (C═O), 160.58 (C═N), 92.64 (C-H), 70.49 (C-H), 69.47 (C-H), 69.10 (C-H), 68.96 (C-H), 53.04 ($CO_2$ $CH_3$), 21.04, 20.66, 20.48, 20.39 (3 × OAc and 1 × $CCl_3$). HRMS-ESI *m/z* 478.0075 $[M+H]^+$, $C_{15}H_{19}Cl_3NO_{10}^+$ requires 478.0035.

**6α-ethyl-7α-hydroxy-24-*nor*-5β-cholan-23-ol-3α-O-glucuronide (**M**2) and 6α-ethyl-3α,7α-dihydroxy-24-*nor*-5β-cholan-23-O-glucuronide (**M**3)**. To a dry $CH_2Cl_2$ solution of BAR502, molecular sieves 4Å (10 mg/0.1 mmol) were added together with compound **11** (1.5 eq) at 0 °C. After 30 min, $BF_3·OEt_2$ (0.8 eq) was added, and the reaction was left to stir overnight. After starting material consumption, the reaction mixture is filtered through a paper filter. The filtered solution is washed with saturated aqueous $Na_2CO_3$ solution twice and then with $H_2O$. The organics were dried over anhydrous $Na_2SO_4$, filtered and concentrated. Crude purification of flash silica gel with $CH_2Cl_2$/$CH_3OH$ 95:5 v/v afforded a mixture of 2’,3’,4’-tri-O-acetyl-BAR502-3-O-glucuronide methyl ester and 2’,3’,4’-tri-O-acetyl-BAR502-23-O-glucuronide methyl ester. The mixture was then hydrolyzed with NaOH 1% w/v in $CH_3OH$. The mixture was left stirring at rt overnight and then simply concentrated. The crude was purified through RP18 octadecyl silica with $CH_3OH/H_2O$ 7:3 v/v affording a mixture of the deprotected metabolites, followed by HPLC purification on a Phenomenex Luna C18 column (5 μm; 10 mm i.d. x 250 mm) with $CH_3OH/H_2O$ 80:20 v/v as eluent (flow rate 3 mL/min) giving compound M**2** (35% yield, $t_R$= 7.72 min, purity 99.9%) and compound M**3** (20% yield, $t_R$= 7.30 min, purity 99.0%).

**6α-ethyl-7α-hydroxy-24-*nor*-5β-cholan-23-ol-3α-O-glucuronide (**M**2)**. Selected $^1H$ NMR ($CD_3OD$, 400 MHz): δ 4.25 (d, 1H, *J* = 8.23 Hz, H-1’), 4.10 (m, 1H, H-3), 3.66 (s, 1H, H-7), 3.53 (ovl, 2H, $H_2$-23), 3.41 (m, 3H, H-5’,4’and 3’), 3.21 (t, 1H, *J* =8.25 Hz, H-2’), 0.99 (d, 3H, *J* =6.68 Hz, $H_3$-21), 0.91 (s, 3H, $H_3$-19), 0.90 (ovl, 3H, $H_3$-25), 0.70 (s, 3H, $H_3$-18). $^{13}C$ NMR ($CD_3OD$, 100 MHz) δ 177.5, 101.1, 78.8, 77.9, 76.5, 75.0, 73.3, 71.2, 61.8, 57.9, 51.8, 46.9, 43.8, 43.3, 41.5, 41.1, 39.9, 36.8, 36.4, 34.5, 34.2, 32.3, 29.5, 27.2, 24.6, 23.7, 23.5, 21.7, 19.5, 12.3, 12.0. HRMS-ESI *m/z* 567.3611 $[M-H]^-$ $C_{31}H_{51}O_9^-$ requires 567.3539.

**6α-ethyl-3α,7α-dihydroxy-24-*nor*-5β-cholan-23-O-glucuronide (**M**3)**. Selected $^1H$ NMR ($CD_3OD$, 400 MHz): δ 4.41 (d, 1H, *J* = 7.88 Hz, H-1’), 3.66 (s, 1H, H-7), 3.63 (ovl, 1H, H-3), 3.54 (ovl, 2H, $H_2$-23), 3.39 (m, 3H, H-5’,4’and 3’), 3.18 (t, 1H, *J* =7.88 Hz, H-2’), 0.97 (d, 3H, *J* =6.27 Hz, $H_3$-21), 0.91 (s, 3H, $H_3$-19), 0.90 (ovl, 3H, $H_3$-25), 0.71 (s, 3H, $H_3$-18). $^{13}C$ NMR ($CD_3OD$, 100 MHz) δ 177.0, 101.0, 78.9, 77.8, 76.2, 75.0, 73.8, 71.2, 60.8, 57.9, 51.8, 46.9, 43.8, 43.3, 41.5, 41.1, 39.9, 36.8, 36.4, 34.5, 34.2, 32.3, 29.5, 27.2, 24.6, 23.7, 23.5, 21.9, 19.3, 12.2, 12.1. HRMS-ESI *m/z* 567.3611 $[M-H]^-$, $C_{31}H_{51}O_9^-$ requires 567.3598.

**Disodium 6α-ethyl-7α-hydroxy-24-*nor*-5β-cholan-3α,23-di-O-sulfate (**M**4), sodium 6α-ethyl-7α-hydroxy-24-*nor*-5β-cholan-23-ol-3α-O-sulfate (**M**5) and sodium 6α-ethyl-3α,7α-dihydroxy-24-*nor*-5β-cholan-23-O-sulfate (**M**6)**. To a N,N-dimethylformamide solution of BAR502, $SO_3$-$NEt_3$ complex (1.5 eq) was added. The reaction was left to stir at 50 °C for 4 h and then concentrated under *vacuum*. Crude purification through RP18 octadecyl silica with $CH_3OH/H_2O$ 7:3 v/v afforded a mixture of 3,23-disulfate (M**4**), 23-sulfate (M**5**) and 3-sulfate (M**6**). Purification by HPLC on a Phenomenex Luna C18 column (5 μm; 10 mm i.d. x 250 mm) with $CH_3OH/H_2O$ 60:40 v/v as eluent (flow rate 3 mL/min) gave compound M**4** (15% yield, $t_R$= 7.70 min, purity 99.9%), M**5** (35% yield, $t_R$= 23.5 min, purity 96.9%) and M**6** (20% yield, $t_R$= 27.5 min, purity 98.1%).

**Disodium 6α-ethyl-7α-hydroxy-24-*nor*-5β-cholan-3α,23-di-O-sulfate (**M**4)**. Selected $^1H$ NMR ($CD_3OD$, 400 MHz): δ 4.06 (ovl, 1H, H-3), 4.05 (ovl, 2H, $H_2$-23), 3.65 (s, 1H, H-7), 1.00 (d, 3H, *J* =6.65 Hz, $H_3$-21), 0.92 (s, 3H, $H_3$-19), 0.90 (ovl, 3H, $H_3$-25), 0.70 (s, 3H, $H_3$-18). $^{13}C$ NMR ($CD_3OD$, 100 MHz): δ 78.9, 71.3, 67.5, 57.9, 51.8, 46.7, 43.9, 43.2, 41.6, 41.3, 36.7, 36.6, 36.5, 34.6, 34.5, 34.3, 31.3, 29.3, 24.7, 23.8, 23.5, 21.9, 19.3, 12.4, 12.1. HRMS-ESI *m/z* 275.1102 $[M-2Na]^{2-}$, $C_{25}H_{42}O_9S_2^-$ requires 275.1135.

**Sodium 6α-ethyl-7α-hydroxy-24-*nor*-5β-cholan-23-ol-3α-O-sulfate (**M**5)**. Selected $^1H$ NMR ($CD_3OD$, 400 MHz): δ 4.10 (m, 1H, H-3), 3.65 (s, 1H, H-7), 3.61 (ovl, 1H, H-23a), 3.55 (ovl, 1H, H-23b), 0.97 (d, 3H, *J* =6.58 Hz, $H_3$-21), 0.92 (s, 3H, $H_3$-19), 0.90 (ovl, 3H, $H_3$-25), 0.70 (s, 3H, $H_3$-18). $^{13}C$ NMR ($CD_3OD$, 100 MHz): δ 79.8, 71.1, 60.2, 57.8, 51.7, 46.8, 43.8, 43.2, 41.6, 41.0, 36.7, 36.7,

36.6, 34.5, 34.4, 34.2, 31.3, 29.3, 24.7, 23.7, 23.3, 21.7, 19.2, 12.5, 12.0. HRMS-ESI *m/z* 471.2634 $[M-Na]^-$, $C_{25}H_{43}O_6S^-$ requires 471.2786.

**Sodium 6α-ethyl-3α,7α-dihydroxy-24-*nor*-5β-cholan-23-O-sulfate (M6)**. Selected $^1H$ NMR ($CD_3OD$, 400 MHz): δ 4.04 (m, 2H, $H_2$-23), 3.65 (s, 1H, H-7), 3.31 (ovl, 1H, H-3), 1.00 (d, 3H, *J* =7.47 Hz, $H_3$-21), 0.91 (s, 3H, $H_3$-19), 0.90 (ovl, 3H, $H_3$-25), 0.70 (s, 3H, $H_3$-18). $^{13}C$ NMR ($CD_3OD$, 100 MHz): δ 73.2, 71.2, 67.2, 57.8, 51.7, 46.9, 43.8, 43.1, 41.5, 41.0, 36.8, 36.6, 36.5, 34.5, 34.4, 34.2, 31.2, 29.3, 24.6, 23.7, 23.5, 21.9, 19.1, 12.2, 12.0. HRMS-ESI *m/z* 471.2654 $[M-Na]^-$, $C_{25}H_{43}O_6S^-$ requires 471.2786.

**BAR505 or 6α-ethyl-3α,7α-dihydroxy-24-nor-5β-cholan-23-oic acid (M1)**. BAR502 was dissolved in acetone and a solution of Jones reagent ($CrO_3$ 1.33g, $H_2SO_4$ 1.15 mL in $H_2O$ 5 mL) was then added (0.9 mL/mmol) at 0 °C. After 8 h, the reaction was quenched with few mL of saturated aqueous $NH_4Cl$ solution, acetone was evaporated, and the residue was extracted with $CH_2Cl_2$ (3 x 30 mL). The organics were washed once with saturated aqueous $NH_4Cl$ solution, once with $H_2O$, dried over anhydrous $Na_2SO_4$, filtered, and concentrated to afford 3,7-dioxo-6α-ethyl-24-*nor*-5β-cholan-23-oic acid (**18**). Compound **18** was then dissolved in dry THF followed by the addition of dry $CH_3OH$ (5 eq) and $LiBH_4$ (2M in THF, 5 eq) at 0 °C. The reaction was left to stir overnight. The mixture was quenched by stirring with the addition of aq. NaOH (1 N, 2 eq) at 0 °C for 1 h. The mixture was then acidified with HCl 6N and extracted with $CH_2Cl_2$ (3 x 30 mL). The organics were washed with $H_2O$, dried over anhydrous $Na_2SO_4$, filtered, and concentrated to give crude BAR505 (85% yield over two steps). Purification by HPLC on a Phenomenex Luna C18 column (5 μm; 10 mm i.d. x 250 mm) with $CH_3OH/H_2O$ 90:10 v/v as eluent (flow rate 3 mL/min) afforded BAR505 (M**1**, $t_R$= 11.1 min, purity 96.5%). Selected $^1H$ NMR ($CD_3OD$, 400 MHz): δ 3.65 (s, 1H, H-7), 3.31 (ovl, 1H, H-3), 2.42 (d, 1H, *J* =11.37 Hz, H-23a), 2.00 (d, 1H, *J* =12.7 Hz, H-23b), 1.02 (d, 3H, *J* =6.12 Hz, $H_3$-21), 0.92 (s, 3H, $H_3$-19), 0.90 (ovl, 3H, $H_3$-25), 0.73 (s, 3H, $H_3$-18). $^{13}C$ NMR ($CD_3OD$, 100 MHz): δ 177.6, 73.2, 71.1, 57.4, 51.7, 46.9, 43.8, 43.1, 41.5, 42.6, 40.9, 36.8, 36.6, 35.1, 34.5, 34.4, 31.2, 29.4, 24.5, 23.7, 23.5, 21.9, 20.0, 12.2, 12.0. HRMS-ESI *m/z* 405.3083 $[M-H]^-$, $C_{25}H_{41}O_4^-$ requires 405.3110.

**Sodium 6α-ethyl-3α-O-sulfate-7α-dihydroxy-24-*nor*-5β-cholan-23-oic acid (M7)**. BAR505 was sulfated under the same experimental conditions described before. Direct HPLC purification on a Phenomenex Luna C18 column (5 μm; 10 mm i.d. x 250 mm) with $CH_3OH/H_2O$ 55:45 v/v as eluent (flow rate 3 mL/min) afforded compound M**7** (70% yield, $t_R$= 25.1 min, purity 99.9%). Selected $^1H$ NMR ($CD_3OD$, 400 MHz): δ 4.09 (m, 1H, H-3), 3.65 (s, 1H, H-7), 2.42 (d, 1H, *J* = 12.64, H-23a), 2.04 (ovl, 1H, H-23b), 1.02 (d, 3H, *J* =5.67 Hz, $H_3$-21), 0.92 (s, 3H, $H_3$-19), 0.90 (t, 3H, *J* = 7.04, $H_3$-25), 0.73 (s, 3H, $H_3$-18). $^{13}C$ NMR ($CD_3OD$, 100 MHz): δ 177.6, 78.8, 71.1, 57.4, 51.7, 46.9, 43.8,

43.1, 41.5, 42.6, 40.9, 36.8, 36.6, 35.5, 35.1, 34.4, 32.2, 29.4, 24.5, 23.7, 23.5, 21.9, 20.0, 12.2, 12.0. HRMS-ESI *m/z* 485.2364 $[M-Na]^-$, $C_{25}H_{41}O_7S^-$ requires 485.2578.

**6α-ethyl-3α-O-glucuronide-7α-hydroxy-24-*nor*-5β-cholan-23-oic acid (**M**8).** To a solution of BAR505 in dry $CH_3OH$, p-toluene sulfonic acid (1 eq) was added. The reaction was left to stir reflux overnight. After TLC control, the reaction was cooled to rt, neutralized with saturated aqueous solution of $NaHCO_3$ and $CH_3OH$ was then evaporated under *vacuum*. The $H_2O$ residue was extracted with EtOAc (3 x 30 mL). The combined organics were dried anhydrous $Na_2SO_4$, filtered, and concentrated to afford crude methyl 6α-ethyl-3α,7α-dihydroxy-24-*nor*-5β-cholan-23-oate with 97% yield, which was subjected to the glucuronidation step in the same experimental conditions described before. Purification on flash silica gel in $CH_2Cl_2/CH_3OH$ 99.5:0.5 v/v afforded the 2’,3’,4’-tri-O-acetyl-3-O-glucuronide methyl ester, then subjected to a basic hydrolysis with a NaOH 26% w/v solution in $CH_3OH$. After 5 h, the reaction was carefully neutralized with saturated aqueous solution of $NaHCO_3$, and the $CH_3OH$ was then evaporated under *vacuum*. Purification by RP18 octadecyl silica with $CH_3OH/H_2O$ 8:2 v/v followed by HPLC on a Phenomenex Luna C18 column (5 μm; 10 mm i.d. x 250 mm) with $CH_3OH/H_2O$ 55:45 v/v as eluent (flow rate 3 mL/min) gave compound M**8** **(**$t_R$= 6.16 min, purity 99.9%). Selected $^1H$ NMR ($CD_3OD$, 400 MHz): δ 4.41 (d, 1H, *J* = 8.02 Hz, H-1’), 3.66 (ovl, 1H, H-7), 3.65 (ovl, 1H, H-3), 3.51 (d, 1H, H-5’), 3.40 (m, 2H, H-4’ and 3’), 3.18 (t, 1H, *J* =7.94 Hz, H-2’), 2.36 (dd, 1H, *J* =13.38, 2.98 Hz, H-23a), 2.01 (m, 1H, H-23b), 1.00 (d, 3H, *J* =6.42 Hz, $H_3$-21), 0.91 (s, 3H, $H_3$-19), 0.90 (ovl, 3H, $H_3$-25), 0.73 (s, 3H, $H_3$-18). $^{13}C$ NMR ($CD_3OD$, 100 MHz): δ 181.9, 177.0, 101.0, 79.2, 77.7, 76.2, 74.9, 73.7, 71.2, 58.1, 51.8, 46.9, 46.1, 43.8, 43.2, 41.5, 41.0, 36.8, 36.4, 35.6, 34.5, 32.2, 29.3, 27.3, 24.5, 21.9, 20.2, 12.3, 12.1. HRMS-ESI *m/z* 582.3202 $[M-H]^-$, $C_{31}H_{49}O_{10}^-$ requires 581.3404.

**6α-ethyl-3α,7α-dihydroxy-24-nor-5β-cholan-23-oyl glycine (**M**9)**. To a stirred solution of BAR505 in dry N,N-dimethylformamide, 1-ethyl-3-(3-dimethylaminopropyl)carbodiimide hydrochloride (4 eq), 1-hydroxybenzotriazole (4 eq), and N,N-diisopropylethylamine (8 eq) were added in sequence. After 10 min, glycine methyl ester (2 eq) was also added. The mixture was stirred at rt for 6 h and then diluted with $H_2O$. The mixture was extracted with EtOAc (3 x 25 mL). The organics were dried over anhydrous $Na_2SO_4$, filtered, and concentrated to afford compound **13** (80% yield) that in turn was refluxed in $CH_3OH/H_2O$ 1:1 v/v and NaOH (2 eq) for 5 h and then cooled to rt and acidified with HCl 6 N. $CH_3OH$was evaporated, and the $H_2O$ was extracted with EtOAc (3 x 25 mL). The organics were washed with brine, dried over anhydrous $Na_2SO_4$, filtered, and concentrated, followed by HPLC on a Phenomenex Luna C18 column (5 μm; 10 mm i.d. x 250 mm) with $CH_3OH/H_2O$ 80:20 v/v as eluent (flow rate 3 mL/min) with to afford compound M**9** (75% yield, $t_R$= 18.7 min, purity 99.9%). Selected $^1H$ NMR ($CD_3OD$, 400 MHz): δ 3.88 (s, 2H, $CH_2$-gly), 3.65 (s, 1H, H-7), 3.30 (ovl, 1H, H-

3), 2.40 (d, 1H, *J* =12.9 Hz, H-23a), 2.01 (m, 1H, H-23b), 1.00 (d, 3H, *J* =6.23 Hz, $H_3$-21), 0.92 (s, 3H, $H_3$-19), 0.90 (ovl, 3H, $H_3$-25), 0.73 (s, 3H, $H_3$-18). $^{13}C$ NMR ($CD_3OD$, 100 MHz): δ 176.4, 173.3, 73.2, 71.2, 57.8, 51.7, 46.9, 44.2, 43.9, 43.1, 41.9, 41.5, 41.0, 36.8, 36.6, 35.5, 34.5, 34.4, 31.3, 29.4, 24.5, 23.5, 21.9, 19.6, 12.3, 12.0. HRMS-ESI *m/z* 462.6590 $[M-H]^-$, $C_{27}H_{44}NO_5^-$ requires 462.3298.

**Sodium 6α-ethyl-3α,7α-dihydroxy-24-nor-5β-cholan-23-oyl taurine (M10)**. BAR505 was treated as described for M9 but employing taurine (2 eq) instead. The mixture was left stirring at rt for 6 h and then concentrated. Crude purification through RP18 octadecyl silica with $CH_3OH/H_2O$ 7:3 v/v followed by HPLC purification on a Phenomenex Luna C18 column (5 μm; 10 mm i.d. x 250 mm) with $CH_3OH/H_2O$ 77:33 v/v as eluent (flow rate 3 mL/min) afforded compound **10** (74% yield, $t_R$= 9.5 min, purity 99.9%). Selected $^1H$ NMR ($CD_3OD$, 400 MHz): δ 3.65 (s, 1H, H-7), 3.59 (t, 2H, *J* = 6.01, $NCH_2\mathbf{CH_2}S$), 3.32 (ovl, 1H, H-3), 2.97 (t, 2H, *J* = 6.01, $N\mathbf{CH_2}CH_2S$), 2.36 (dd, 1H, *J* =13.51, 3.38 Hz, H-23a), 1.99 (m, 1H, H-23b), 0.96 (d, 3H, *J* =6.02 Hz, $H_3$-21), 0.91 (s, 3H, $H_3$-19), 0.90 (ovl, 3H, $H_3$-25), 0.72 (s, 3H, $H_3$-18). $^{13}C$ NMR ($CD_3OD$, 100 MHz): δ 176.1, 73.2, 71.1, 66.9, 57.9, 51.7, 46.9, 43.9, 43.1, 41.5, 40.9, 36.7, 36.6, 35.5, 34.5, 34.4, 31.2, 29.3, 24.5, 23.7, 23.5, 21.9, 19.6, 15.4, 12.2, 12.0. HRMS-ESI *m/z* 512.7265 $[M-Na]^-$, $C_{27}H_{46}NO_6S^-$ requires 512.3051.

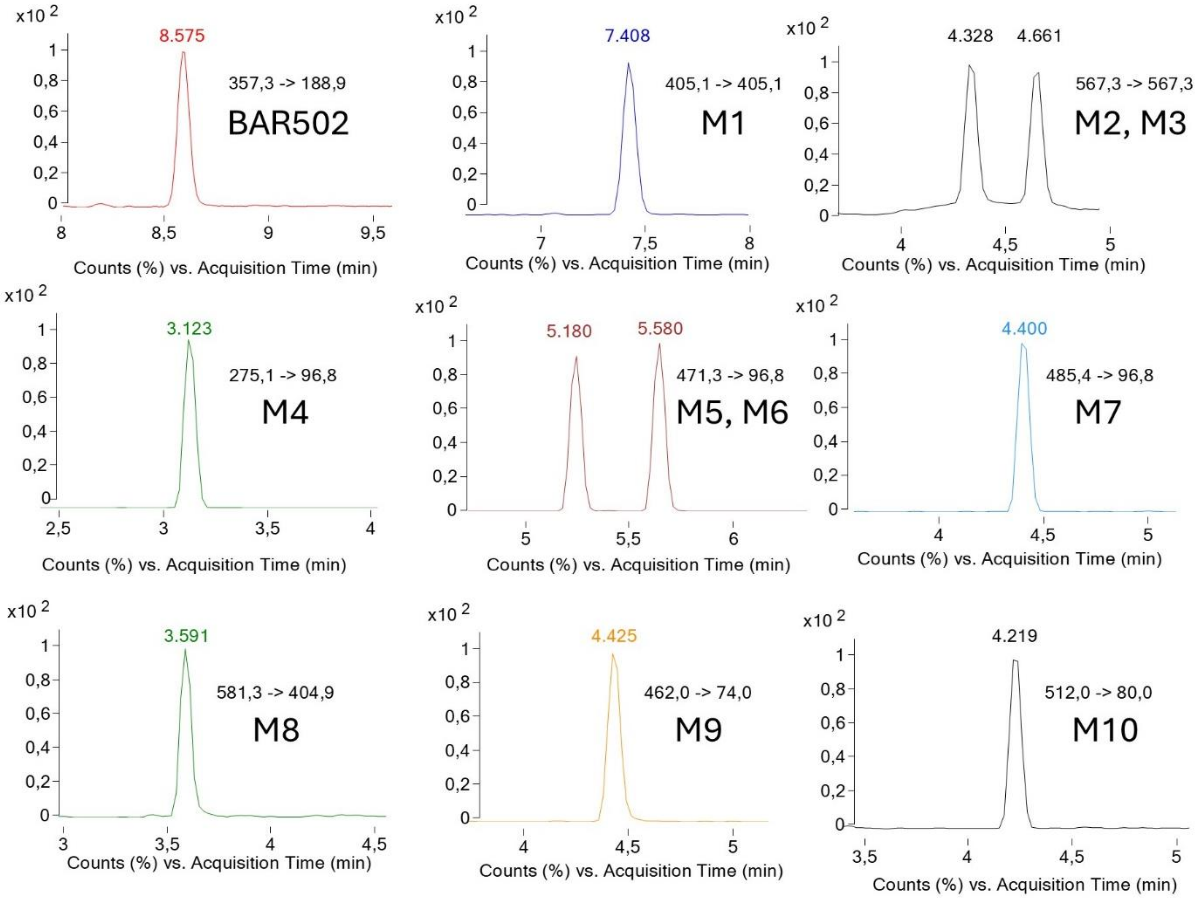


**Figure S3**. Representative chromatograms of BAR502 and its metabolite (**M1-M10**)

#### 2. Metabolite Profiling of BAR-502 in S-D Rat Plasma

This non-GLP exploratory metabolite profiling study was conducted at Eurofins Advinus Limited (Bengaluru, India), registered with the Committee for the Purpose of Control and Supervision of Experiments on Animals (CPCSEA). The protocol was approved by the Institutional Animal Ethics Committee (IAEC) and executed in accordance with CPCSEA guidelines. The study utilized 3 male Sprague-Dawley rats (8-13 weeks old, 280-350 g) surgically cannulated in the right jugular vein under Ketamine/Xylazine anesthesia, with a minimum 48-hour recovery period prior to oral dosing. Test item BAR502 was stored at ambient temperature (+15 to +25 °C). Rats received a single oral dose of 50 mg/kg BAR502 in 0.5% w/v carboxymethylcellulose sodium salt. Blood (~0.3 mL/timepoint) was collected pre-dose and at 0.5, 1, 2, 4, and 8 h post-dose into two equal aliquots: Aliquot 1 directly into ACN, and Aliquot 2 into $K_2EDTA$ tubes (20 µL of 200 mM solution/mL blood). Blood samples were immediately chilled on wet ice and centrifuged (4000 rpm, 10 min, 4 ± 2 °C) within 1 h of collection; harvested supernatants were stored below -70 °C. For bioanalysis, 50 µL of supernatant from each aliquot was diluted 1:4 with 200 µL ACN, vortexed, and centrifuged (10,000 rpm, 5 min, 4 °C) prior to LC-MS/MS injection. Autosampler and column temperatures were set to 4 °C and 40 °C, respectively. Analysis was performed on a Shimadzu Prominence HPLC coupled to an API 4000 mass spectrometer operating in full Q1 scan (m/z 50-1000) and product ion (MS/MS) modes. Formal LLOQ thresholds were not established for this qualitative screening. A 2 µM reference standard of AQ-BAR505 provided a benchmark peak area of 15,548,493 counts, against which plasma sample peak areas were monitored. BAR505 (M**1**) was cleanly detected in negative ionization mode across timepoints (peak areas: 1,206,625 to 31,595,403 counts), whereas parent BAR502 (positive mode) and other Phase I/II conjugates remained unobserved under these full-scan Q1 screening conditions.

**Table S1**. Peak Areas of Metabolite BAR505 in S-D Rat Plasma Samples

| Time | Analyte | Rat ID | Peak Area (counts) | Rat ID | Peak Area (counts) | Rat ID | Peak Area (counts) |
| --- | --- | --- | --- | --- | --- | --- | --- |
| pre-dose | BAR505 | #1 | 0 | #2 | 0 | #3 | 0 |
| 0.5 h | BAR505 | #1 | 1206625 | #2 | 1502247 | #3 | 2839543 |
| 1 h | BAR505 | #1 | 5149860 | #2 | 2920610 | #3 | 4229243 |
| 2 h | BAR505 | #1 | 11266764 | #2 | 15809701 | #3 | 8522512 |
| 4 h | BAR505 | #1 | 23390744 | #2 | 31595403 | #3 | 7933380 |
| 8 h | BAR505 | #1 | 27189086 | #2 | 21553872 | #3 | 6734469 |

### 3. Validation of analytical methods for BAR502 and BAR505 in Wistar Rats and Beagle dogs plasma.

#### 3.1 Preparation of Calibration Standards and Quality Control Samples

Biological matrix screening was performed using $K_2EDTA$ plasma obtained from healthy Wistar rats and Beagle dogs to ensure the complete absence of interfering endogenous substances at the retention times of BAR502, its primary active metabolite BAR505, and their respective internal standards. Interference-free blank plasma from both species served as the baseline matrix for constructing calibration curves, preparing quality control (QC) samples, and performing required matrix dilutions. Calibration standards and QC samples were prepared by fortification of blank plasma with working solutions of BAR502 and BAR505. Internal standard selection was maintained consistently across both species, employing BAR504 for BAR502 quantification and Diclofenac for BAR505 quantification.

#### 3.2 Liquid Chromatography Parameters and Gradient Programs for BAR502

Chromatographic separation of parent BAR502 in plasma extracts across species was performed on a Puritas C18 column (50 × 4.6 mm, 5 µm particle size) thermostated at 40.0 °C, with the autosampler maintained at 5.0 °C. The mobile phase comprised 1 mM ammonium formate in $H_2O$ (Pump A) and 100% $CH_3OH$ (Pump B).

##### 3.2.1 Wistar Rat Plasma Method (Study G20682)

Delivered at a flow rate of 0.750 mL/min with a 5 µL injection volume over a total run time of 9.0 min. The gradient schedule was programmed as follows: 50% B from 0.01 to 3.00 min; linear ramp to 90% B over 3.00-3.50 min; high-organic wash hold at 90% B over 3.50-7.50 min; step-down transition to 50% B over 7.50-8.00 min; and column re-equilibration hold at 50% B from 8.00 to 9.00 min.

##### 3.2.2 Beagle Dog Plasma Method (Study BP-G0247)

Delivered at a flow rate of 0.600 mL/min with a 10 µL injection volume. The total chromatographic run time was 10.0 min. The validated gradient elution schedule was programmed as follows: initial isocratic hold at 50% B from 0.00 to 1.50 min; linear ramp from 50% to 70% B over 1.50-2.00 min; linear ramp from 70% to 80% B over 2.00-3.00 min; intermediate hold at 80% B over 3.00-3.50 min; linear ramp from 80% to 90% B over 3.50-4.00 min; high-organic wash/elution hold at 90% B over 4.00-7.00 min; step-down transition from 90% to 50% B over 7.00-7.50 min; and column re-equilibration hold at 50% B from 7.50 to 10.00 min. Under these conditions, parent BAR502 elutes at ~6.4 min and internal standard BAR504 elutes at ~7.2 min.

#### 3.3 Liquid Chromatography Parameters and Gradient Programs for BAR505

Quantitative determination of the primary metabolite BAR505 in plasma extracts across species was executed on a Puritas C18 column (50 × 4.6 mm, 5 µm particle size) thermostated at 40.0 °C, with the autosampler maintained at 5.0 °C. The mobile phase consisted of 2 mM ammonium formate with 0.05% formic acid in $H_2O$ (Pump A) and 100% $CH_3OH$ (Pump B).

##### 3.3.1 Wistar Rat Plasma Method (Study BP-G0054)

Delivered at a flow rate of 0.750 mL/min with a 5 µL injection volume over a total run time of 9.0 min. The gradient schedule was programmed as follows: 50% B from 0.01 to 3.00 min; linear ramp to 90% B over 3.00-3.50 min; high-organic wash hold at 90% B over 3.50-7.50 min; step-down transition to 50% B over 7.50-8.00 min; and column re-equilibration hold at 50% B from 8.00 to 9.00 min. Internal standard diclofenac elutes at ~6.0 min and BAR505 elutes at ~6.7 min, likewise contained within the 90% B high-organic wash phase.

##### 3.3.2 Beagle Dog Plasma Method (Study BP-G0248)

Delivered at a flow rate of 0.600 mL/min with a 10 µL injection volume over a total run time of 10.0 min. The validated gradient elution schedule was programmed as follows: initial isocratic hold at 50% B from 0.00 to 1.50 min; linear ramp from 50% to 70% B over 1.50-2.00 min; linear ramp from 70% to 80% B over 2.00-3.00 min; intermediate hold at 80% B over 3.00-3.50 min; linear ramp from 80% to 90% B over 3.50-4.00 min; high-organic wash/elution hold at 90% B over 4.00-7.00 min; step-down transition from 90% to 50% B over 7.00-7.50 min; and column re-equilibration hold at 50% B from 7.50 to 10.00 min. Under these conditions, internal standard diclofenac elutes at ~5.0 min (5.06 min) and BAR505 elutes at ~6.0 min (6.00 min).

#### 3.4 Selectivity, Specificity, Matrix Effect, and Carryover

Method selectivity was rigorously established across six independent lots of blank plasma for both Wistar rats and Beagle dogs. Chromatographic evaluation demonstrated that endogenous interferences at the specific retention times of BAR502, BAR505, and the internal standards were well below regulatory thresholds, remaining under 20% of the peak area corresponding to the lower limit of quantification (LLOQ) and under 5% of the internal standard response. Method specificity was confirmed in the co-presence of both parent compound and metabolite in biological matrix. Assessment of matrix factors confirmed negligible matrix suppression or enhancement effects across normal and hemolyzed plasma lots. Furthermore, post-run autosampler carryover evaluations confirmed no detectable carryover following injections of upper limit of quantification (ULOQ) standards.

#### 3.5 Linearity and Assay Sensitivity

Linearity was evaluated over non-zero calibration standards fitted to weighted ($1/x^2$) linear regression models, consistently yielding coefficients of determination ($R^2$) exceeding 0.99 for both analytes in both species. In Wistar rat plasma, the validated calibration ranges were 10.0 to 5000.0 ng/mL for BAR502 with an LLOQ of 10.0 ng/mL, and 100.0 to 50000.0 ng/mL for BAR505 with an LLOQ of 100.0 ng/mL. To support toxicokinetic profiling at lower systemic exposure levels during the 6-month chronic study in Beagle dogs, high-sensitivity assays were validated for BAR502 and BAR505. These assays established calibration ranges of 1.00 to 502.13 ng/mL for BAR502 (LLOQ = 1.00 ng/mL) and 10.05 to 5025.00 ng/mL for BAR505 (LLOQ = 10.05 ng/mL), providing superior sensitivity for low-dose systemic monitoring.

##### 3.6 Precision, Accuracy, and Extraction Efficiency

Method precision (%CV) and accuracy (%bias) were systematically determined across four concentration tiers, including LLOQQC, Low QC (LQC), Medium QC (MQC), and High QC (HQC). In Wistar rat plasma, intra-run bias for BAR502 ranged from -5.33% to 10.00% with inter-run precision between 5.44% and 11.65%, while BAR505 exhibited intra-run bias between -11.67% and 11.25% with inter-run precision between 3.74% and 6.44%. In Beagle dog plasma, the high-sensitivity assay for BAR502 achieved intra-run bias between -12.87% and +6.62% and inter-run precision between 3.85% and 12.36%, whereas BAR505 demonstrated intra-run bias between -10.53% and +9.04%. Solid phase extraction (SPE) for BAR502 yielded mean overall extraction recoveries of 98.8% to 104.5% in rat plasma and 99.83% (IS recovery: 108.80%) in dog plasma. Protein precipitation for BAR505 yielded extraction recoveries of 94.7% to 97.8% in rat plasma and 99.61% (IS recovery: 95.46%) in dog plasma, establishing high extraction efficiency across matrices.

##### 3.7 Comprehensive Analyte Stability and Sample Handling Integrity

Analyte stability was comprehensively established under all relevant handling, processing, and storage conditions to ensure the absolute integrity of toxicokinetic plasma samples. Benchtop stability evaluations confirmed that BAR502 and BAR505 remained completely stable at room temperature in rat plasma for at least 4 h and 10 min and 5 h and 3 min, respectively, and in dog plasma for up to 20 h and 23 min. The analytes demonstrated robust freeze-thaw stability, enduring 5 consecutive freeze-thaw cycles in rat plasma and 7 cycles in dog plasma at both -20 °C and -70 °C without significant loss. Processed sample stability within the autosampler (5 °C) was established for up to 24 h in rat extracts and 156 h and 34 min in dog extracts, with reinjection reproducibility in dog plasma verified up to 36 h and 43 min for BAR502 and 63 h and 20 min for BAR505. In whole blood ice-bath evaluations, stability prior to plasma separation was verified for up to 1 h and 4 min for BAR502 and 1 h and 48 min for BAR505. Long-term storage stability in frozen plasma was demonstrated at -20 °C and -70 °C for up to 35 days (BAR502) and 19 days (BAR505) in rats and extended to 95 days for both analytes in dogs. Finally, 10-fold sample dilution integrity tests met all regulatory acceptance criteria (%bias and %CV < 15%), verifying that over-range toxicokinetic samples could be accurately quantified.

**Table S2**. Accuracy and Precision of BAR502 and BAR505 in Wistar Rat Plasma

| Run / Batch | Parameter | LLOQQC | LQC | MQC | HQC |
|---|---|---|---|---|---|
| **BAR502 (Nominal: LLOQ 10.0 ng/mL; LQC 30.0 ng/mL; MQC 2000 ng/mL; HQC 4000 ng/mL)** | | | | | |
| **Run 1** | Intrarun Mean (ng/mL) | 11.0 | 31.6 | 2090 | 4010 |
| | Intrarun SD | 0.69 | 1.42 | 102 | 177 |
| | Intrarun %CV | 6.25% | 4.49% | 4.88% | 4.41% |
| | Intrarun %Bias | 10.00% | 5.33% | 4.50% | 0.25% |
| | Replicates (n) | 5 | 6 | 6 | 6 |
| **Run 2** | Intrarun Mean (ng/mL) | 9.62 | 31.4 | 2020 | 4170 |
| | Intrarun SD | 1.05 | 3.37 | 173 | 284 |
| | Intrarun %CV | 10.91% | 10.73% | 8.56% | 6.81% |
| | Intrarun %Bias | -3.80% | 4.67% | 1.00% | 4.25% |
| | Replicates (n) | 6 | 6 | 5 | 5 |
| **Run 3** | Intrarun Mean (ng/mL) | 10.5 | 28.4 | 2020 | 3700 |
| | Intrarun SD | 1.42 | 1.81 | 22.6 | 57.4 |
| | Intrarun %CV | 13.52% | 6.37% | 1.12% | 1.55% |
| | Intrarun %Bias | 5.00% | -5.33% | 1.00% | -7.50% |
| | Replicates (n) | 6 | 6 | 6 | 6 |
| **Overall inter-run** | Mean Concentration (ng/mL) | 10.3 | 30.5 | 2040 | 3950 |
| | Inter-run SD | 1.20 | 2.68 | 111 | 266 |
| | Inter-run %CV | 11.65% | 8.79% | 5.44% | 6.73% |
| | Inter-run %Bias | 3.00% | 1.67% | 2.00% | -1.25% |
| | Total Replicates (n) | 17 | 18 | 17 | 17 |
| **BAR505 (Nominal: LLOQ 100 ng/mL; LQC 300 ng/mL; MQC 20000 ng/mL; HQC 40000 ng/mL)** | | | | | |
| **Run 1** | Intrarun Mean (ng/mL) | 105 | 267 | 19700 | 38800 |
| | Intrarun SD | 4.31 | 12.6 | 398 | 927 |
| | Intrarun %CV | 4.10% | 4.72% | 2.02% | 2.39% |
| | Intrarun %Bias | 5.00% | -11.00% | -1.50% | -3.00% |
| | Replicates (n) | 6 | 6 | 6 | 6 |
| **Run 2** | Intrarun Mean (ng/mL) | 105 | 265 | 20800 | 42200 |
| | Intrarun SD | 6.66 | 16.7 | 553 | 1700 |
| | Intrarun %CV | 6.34% | 6.30% | 2.66% | 4.03% |
| | Intrarun %Bias | 5.00% | -11.67% | 4.00% | 5.50% |
| | Replicates (n) | 6 | 6 | 6 | 6 |

| | | | | | |
|---|---|---|---|---|---|
| **Run 3** | Intrarun Mean (ng/mL) | 104 | 289 | 21100 | 44500 |
| | Intrarun SD | 5.03 | 8.41 | 528 | 881 |
| | Intrarun %CV | 4.84% | 2.91% | 2.50% | 1.98% |
| | Intrarun %Bias | 4.00% | -3.67% | 5.50% | 11.25% |
| | Replicates (n) | 6 | 6 | 6 | 6 |
| **Overall inter-run** | Mean Concentration (ng/mL) | 105 | 274 | 20500 | 41800 |
| | Inter-run SD | 5.13 | 16.7 | 767 | 2690 |
| | Inter-run %CV | 4.89% | 6.09% | 3.74% | 6.44% |
| | Inter-run %Bias | 5.00% | -8.67% | 2.50% | 4.50% |
| | Total Replicates (n) | 18 | 18 | 18 | 18 |

**Table S3**. Accuracy, Precision, and Validation Metrics for BAR502 and BAR505 in Beagle Dog Plasma

| Run / Batch | Parameter | LLOQQC | LQC | MQC | HQC |
|---|---|---|---|---|---|
| **BAR502 (Nominal: LLOQ 1.00 ng/mL; LQC 3.02 ng/mL; MQC 201.53 ng/mL; HQC 399.08 ng/mL)** | | | | | |
| **Run 1** | Intrarun Mean (ng/mL) | 0.88 | 3.22 | 208.06 | 407.94 |
| | Intrarun SD | 0.06 | 0.13 | 7.71 | 12.92 |
| | Intrarun %CV | 6.82% | 4.04% | 3.71% | 3.17% |
| | Intrarun %Bias | -12.87% | 6.62% | 3.24% | 2.22% |
| | Replicates (n) | 6 | 6 | 6 | 6 |
| **Run 2** | Intrarun Mean (ng/mL) | 1.02 | 2.93 | 193.19 | 369.26 |
| | Intrarun SD | 0.13 | 0.09 | 11.46 | 9.87 |
| | Intrarun %CV | 12.75% | 3.06% | 5.93% | 2.67% |
| | Intrarun %Bias | 0.99% | -2.98% | -4.14% | -7.47% |
| | Replicates (n) | 6 | 6 | 6 | 6 |
| **Run 3** | Intrarun Mean (ng/mL) | 0.95 | 3.20 | 204.21 | 406.60 |
| | Intrarun SD | 0.09 | 0.13 | 6.24 | 15.86 |
| | Intrarun %CV | 9.47% | 4.06% | 3.06% | 3.90% |
| | Intrarun %Bias | -5.94% | 5.96% | 1.33% | 1.88% |
| | Replicates (n) | 6 | 6 | 6 | 6 |
| **Overall Inter-run** | Mean Concentration (ng/mL) | 0.95 | 3.12 | 196.81 | 383.52 |
| | Inter-run SD | 0.11 | 0.19 | 11.88 | 20.09 |
| | Inter-run %CV | 11.58% | 6.29% | 6.04% | 5.24% |
| | Inter-run %Bias | -5.94% | 0.00% | -2.34% | -3.90% |

| Run / Batch | Parameter | LLOQQC | LQC | MQC | HQC |
|---|---|---|---|---|---|
| | Total Replicates (n) | 18 | 18 | 18 | 18 |
| **BAR505 (Nominal: LLOQ 10.05 ng/mL; LQC 29.97 ng/mL; MQC 1998.23 ng/mL; QC 4012.50 ng/mL)** | | | | | |
| **Run 1** | Intrarun Mean (ng/mL) | 10.10 | 29.41 | 2127.45 | 4249.75 |
| | Intrarun SD | 0.85 | 0.96 | 54.46 | 129.78 |
| | Intrarun %CV | 8.42% | 3.26% | 2.56% | 3.05% |
| | Intrarun %Bias | 0.30% | -1.87% | 6.47% | 5.91% |
| | Replicates (n) | 6 | 6 | 6 | 6 |
| **Run 2** | Intrarun Mean (ng/mL) | 9.01 | 29.66 | 2110.75 | 4343.64 |
| | Intrarun SD | 0.55 | 0.81 | 81.90 | 83.15 |
| | Intrarun %CV | 6.10% | 2.73% | 3.88% | 1.91% |
| | Intrarun %Bias | -10.53% | -1.03% | 5.63% | 8.25% |
| | Replicates (n) | 6 | 6 | 6 | 6 |
| **Run 3** | Intrarun Mean (ng/mL) | 10.98 | 31.33 | 1871.94 | 3780.98 |
| | Intrarun SD | 1.36 | 0.64 | 96.97 | 140.65 |
| | Intrarun %CV | 12.39% | 2.04% | 5.18% | 3.72% |
| | Intrarun %Bias | 9.04% | 4.54% | -6.32% | -5.77% |
| | Replicates (n) | 6 | 6 | 6 | 6 |
| **Overall Inter-run** | Mean Concentration (ng/mL) | 10.03 | 30.13 | 2036.71 | 4124.79 |
| | Inter-run SD | 1.24 | 1.16 | 141.70 | 277.27 |
| | Inter-run %CV | 12.36% | 3.85% | 6.96% | 6.72% |
| | Inter-run %Bias | -0.40% | 0.53% | 1.93% | 2.80% |
| | Total Replicates (n) | 18 | 18 | 18 | 18 |

**Table S4**. Comprehensive Cross-Species Bioanalytical, Extraction, and Stability Parameters

| Validation Parameter / Condition | BAR502 (Rat) | BAR505 (Rat) | BAR502 (Dog) | BAR505 (Dog) |
|---|---|---|---|---|
| **Biological Matrix & Anticoagulant** | Rat Plasma ($K_2EDTA$) | Rat Plasma ($K_2EDTA$) | Dog Plasma ($K_2EDTA$) | Dog Plasma ($K_2EDTA$) |
| **Internal Standard (IS)** | BAR504 | Diclofenac | BAR504 | Diclofenac |
| **Extraction Method** | Solid Phase (SPE) | Protein Precip. | Solid Phase (SPE) | Protein Precip. |
| **Validated Calibration Range** | 10.0 - 5000 ng/mL | 100 - 50000 ng/mL | 1.00 - 502.13 ng/mL | 10.05 - 5025 ng/mL |
| **Lower Limit of Quant. (LLOQ)** | 10.0 ng/mL | 100 ng/mL | 1.00 ng/mL | 10.05 ng/mL |
| **Mean Extraction Recovery (%)** | 98.8% - 104.5% | 94.7% - 97.8% | 99.83% (IS: 108.8%) | 99.61% (IS: 95.5%) |

| | | | | |
|---|---|---|---|---|
| **Intra-run Accuracy (%Bias)** | -5.33% to +10.0% | -11.67% to +11.25% | -12.87% to +6.62% | -10.53% to +9.04% |
| **Inter-run Precision (%CV)** | 5.44% to 11.65% | 3.74% to 6.44% | 3.85% to 12.36% | 3.12% to 8.92% |
| **Benchtop Stability (RT)** | ≥ 4 h 10 min | ≥ 5 h 03 min | 20 h 23 min | 20 h 23 min |
| **Freeze-Thaw Stability (-20°C/-70°C)** | 5 cycles | 5 cycles | 7 cycles | 7 cycles |
| **Autosampler Stability (5°C)** | ≥ 24 h | ≥ 24 h | 156 h 34 min | 156 h 34 min |
| **Processed Sample Stability (RT)** | Conforms | Conforms | 4 h 12 min | 7 h 11 min |
| **Reinjection Reproducibility** | Conforms | Conforms | 36 h 43 min | 63 h 20 min |
| **Whole Blood Stability (Ice Bath)** | Conforms | Conforms | 1 h 04 min | 1 h 48 min |
| **Long-Term Storage Stability** | 35 days (-20°C/-70°C) | 19 days (-20°C/-70°C) | 95 days (-20°C/-70°C) | 95 days (-20°C/-70°C) |
| **Over-range Dilution Integrity** | 10-fold (%CV < 15%) | 10-fold (%CV < 15%) | 10-fold (%CV < 15%) | 5-fold (%CV < 15%) |

*Detailed Sample Extraction Protocols and Volumes for Bioanalytical Reproducibility.

BAR505 in Beagle Dog Plasma (Study BP-G0248). Plasma sample aliquots of 20 µL were fortified with 20 µL of internal standard working solution (diclofenac) or diluent (80% $CH_3OH$ in $H_2O$). Protein precipitation was induced by adding 0.250 mL (250 µL) of 80% $CH_3OH$ in $H_2O$. Samples were vortex-mixed and centrifuged at 12,000 rpm for 5 min at 4 °C. An aliquot of the clear supernatant was transferred directly into autosampler vials for LC-MS/MS injection. BAR505 in Wistar Rat Plasma (Study BP-G0054): Plasma sample aliquots of 20 µL were fortified with 20 µL of internal standard working solution (diclofenac, 500 ng/mL) or diluent. Protein precipitation was performed by adding 1.0 mL (1000 µL) of $CH_3OH/H_2O$ (90:10 v/v). After thorough vortex-mixing and centrifugation at 12000 rpm for 5 min at 4 °C, the clear supernatant was transferred into autosampler vials.

BAR502 in Beagle Dog Plasma (Study BP-G0247). Plasma sample aliquots of 25 µL were pre-treated with 0.1 mL (100 µL) of 0.5% formic acid in $H_2O$. Samples were loaded onto pre-conditioned Oasis MCX (30 mg) solid-phase extraction cartridges, washed with 1 mL 0.5% formic acid in $H_2O$ followed by 1 mL 5% $CH_3OH$ in $H_2O$, and dried for 2 min. Analytes were eluted twice with 0.5 mL (1.0 mL total) of 2% ammonia in ACN. Eluents were evaporated to dryness at 45 °C under nitrogen, reconstituted in 200 µL of 90% $CH_3OH$ in $H_2O$, and transferred to autosampler vials. BAR502 in Wistar Rat Plasma (Study G20682): Plasma sample aliquots of 25 µL were fortified with 10 µL of internal standard working solution (BAR504, 0.3 µg/mL) or diluent (60% ACN in $H_2O$) and pre-treated with 0.1 mL (100 µL) of 0.5% formic acid in $H_2O$. Solid-phase extraction was performed on pre-conditioned Oasis MCX (30 mg) cartridges following the identical wash and elution protocol (1.0 mL total 2% ammonia in ACN). Samples were evaporated to dryness at 45 °C under nitrogen, reconstituted in 200 µL of 90% $CH_3OH$, and transferred into autosampler vial inserts.

**Table S5**. Integrated 6 months Toxicokinetic Ratios of BAR502 and BAR505 in Wistar Rats. Toxicokinetic parameters in Wistar rats were derived by non-compartmental analysis (NCA) from composite plasma concentration-time profiles (n = 3 rats/sex/dose/time point). Individual plasma samples measuring below the lower limit of quantitation (BLQ < 10.0 ng/mL for BAR502 and < 100.0 ng/mL for BAR505) were assigned a numerical value of zero for descriptive statistical processing and profile generation. At terminal time points ($T_{last}$) when plasma levels in a subset of satellite animals remained quantifiable while others fell below LLOQ (imputed as zero), the calculated group composite arithmetic mean concentration ($C_{last}$) mathematically fell below the nominal analytical LLOQ (e.g., a group average of 8.5 ng/mL derived from individual values of 25.5 ng/mL). These composite mean values incorporating zero-assigned BLQ samples were directly utilized in Phoenix WinNonlin v8.0 to compute AUC and terminal exposure metrics, ensuring rigorous mathematical continuity across sparse-sampling toxicokinetic profiles. These dimensionless, mass-based ratios were calculated by dividing metabolite $AUC_{0-24h}$ by parent $AUC_{0-24h}$, both expressed in ng*h/mL.

| Day | Sex | Dose (mg/Kg/day) | Dose Proportionality* | | | | Sex Ratio (M/F)** | | | | Accumulation Index (Day 180/Day 1)*** | | | | Metabolite / Parent Ratio (M/P)° | |
|---|---|---|---|---|---|---|---|---|---|---|---|---|---|---|---|---|
| | | | **BAR502** | | **BAR505** | | **BAR502** | | **BAR505** | | **BAR502** | | **BAR505** | | | |
| | | | **$AUC_{0-24h}$ ratio** | **$C_{max}$ ratio** | **$AUC_{0-24h}$ ratio** | **$C_{max}$ ratio** | **$AUC_{0-24h}$ ratio** | **$C_{max}$ ratio** | **$AUC_{0-24h}$ ratio** | **$C_{max}$ ratio** | **$AUC_{0-24h}$ ratio** | **$C_{max}$ ratio** | **$AUC_{0-24h}$ ratio** | **$C_{max}$ ratio** | **$AUC_{0-24h}$ ratio** | **$C_{max}$ ratio** |
| Day 1 | M | **25** | | | | | 1.43 | 1.12 | 1.14 | 1.26 | | | | | 360.72 | 148.36 |
| | | **50** | 1.69 | 1.65 | 1.47 | 1.62 | 1.30 | 1.15 | 1.21 | 1.21 | | | | | 314.94 | 146.19 |
| | | **100** | 2.83 | 2.04 | 2.78 | 3.18 | 1.43 | 1.15 | 0.80 | 1.12 | | | | | 354.06 | 231.96 |
| | F | **25** | | | | | 1.43 | 1.12 | 1.14 | 1.26 | | | | | 453.83 | 131.78 |
| | | **50** | 1.85 | 1.60 | 1.38 | 1.69 | 1.30 | 1.15 | 1.21 | 1.21 | | | | | 338.66 | 139.28 |
| | | **100** | 2.83 | 1.99 | 3.93 | 3.56 | 1.43 | 1.15 | 0.80 | 1.12 | | | | | 630.51 | 236.44 |
| Day 180 | M | **25** | | | | | 1.16 | 0.85 | 0.53 | 0.46 | 0.88 | 0.77 | 0.71 | 0.81 | 291.07 | 154.86 |
| | | **50** | 1.79 | 1.37 | 1.76 | 1.72 | 1.42 | 0.84 | 0.77 | 0.60 | 0.93 | 0.64 | 0.85 | 0.85 | 285.98 | 193.93 |
| | | **100** | 2.98 | 1.79 | 3.77 | 5.68 | 1.43 | 0.79 | 0.87 | 0.95 | 0.93 | 0.68 | 0.97 | 1.44 | 368.06 | 490.01 |
| | F | **25** | | | | | 1.16 | 0.85 | 0.53 | 0.46 | 1.09 | 1.01 | 1.52 | 2.21 | 633.70 | 286.57 |
| | | **50** | 1.46 | 1.39 | 1.22 | 1.32 | 1.42 | 0.84 | 0.77 | 0.60 | 0.86 | 0.88 | 1.34 | 1.72 | 529.05 | 271.84 |
| | | **100** | 2.40 | 1.94 | 2.31 | 2.76 | 1.43 | 0.79 | 0.87 | 0.95 | 0.93 | 0.99 | 0.90 | 1.71 | 609.48 | 407.86 |

*Dose Proportionality: exposes dose-proportionality relative to the lowest dose. Ratios reflect systemic exposure increases at 50 and 100 mg/kg/day. **Sex Ratio (M/F): calculated as Male metric/Female metric. Values > 1.00 indicate higher systemic exposure in males, whereas values < 1.00 indicate higher exposure in females. ***Accumulation Ratio (Day

180/Day 1): calculated as Day 180 metric/Day 1 metric following once-daily oral gavage for 180 consecutive days. Indicates systemic drug accumulation or induction upon repeated dosing. °Metabolite / Parent Ratio (M/P): calculated as BAR505 metric/BAR502 metric. Demonstrates extensive biotransformation of parent BAR502 into its metabolite BAR505 in Wistar rats. M, Male; F, Female

**Table S6**. Summary of Haematology and Coagulation Parameters in Wistar Rats

| Parameters | Sex | Days | G1/G1R<br>0 mg/kg/day | G2<br>25 mg/kg/day | G3<br>50 mg/kg/day | G4/G4R<br>100 mg/kg/day |
|---|---|---|---|---|---|---|
| **RBC ($10^{12}$/L)** | M | 91 | 9.02 ± 0.60 | 9.14 ± 0.56 | 9.29 ± 0.37 | 9.37 ± 0.30 |
| | | 181 | 9.61 ± 0.32 | 9.72 ± 0.35 | 9.43 ± 0.35 | 9.32 ± 0.34 |
| | | 209 | 10.16 ± 0.35 | | | 9.65 ± 0.42 |
| | F | 92 | 8.58 ± 0.34 | 8.22 ± 0.36 | 8.34 ± 0.44 | 8.11 ± 0.28 |
| | | 182 | 8.47 ± 0.36 | 8.46 ± 0.36 | 8.44 ± 0.29 | 8.44 ± 0.32 |
| | | 209 | 9.18 ± 0.61 | | | 9.02 ± 0.45 |
| **HGB (g/L)** | M | 91 | 156 ± 4 | 156 ± 7 | 156 ± 5 | 157 ± 5 |
| | | 181 | 156 ± 6 | 157 ± 6 | 154 ± 5 | 150 ± 11 |
| | | 209 | 160 ± 6 | | | 157 ± 7 |
| | F | 92 | 149 ± 7 | 145 ± 6 | 147 ± 6 | 145 ± 6 |
| | | 182 | 147 ± 7 | 147 ± 5 | 148 ± 5 | 148 ± 6 |
| | | 209 | 153 ± 7 | | | 157 ± 7 |
| **HCT (L/L)** | M | 91 | 0.470 ± 0.029 | 0.477 ± 0.028 | 0.483 ± 0.015 | 0.487 ± 0.017 |
| | | 181 | 0.487 ± 0.016 | 0.500 ± 0.017 | 0.488 ± 0.014 | 0.486 ± 0.012 |
| | | 209 | 0.516 ± 0.015 | | | 0.518 ± 0.024 |
| | F | 92 | 0.466 ± 0.016 | 0.447 ± 0.017 | 0.457 ± 0.017 | 0.448 ± 0.018 |
| | | 182 | 0.484 ± 0.020 | 0.488 ± 0.018 | 0.490 ± 0.017 | 0.487 ± 0.016 |
| | | 209 | 0.501 ± 0.018 | | | 0.511 ± 0.021 |
| **MCV (fL)** | M | 91 | 52.1 ± 1.2 | 52.2 ± 1.5 | 52.1 ± 1.3 | 52.0 ± 1.2 |
| | | 181 | 50.7 ± 1.1 | 51.5 ± 1.3 | 51.8 ± 1.4 | 52.1 ± 1.6 |
| | | 209 | 50.8 ± 1.4 | | | 53.7 ± 2.3 |
| | F | 92 | 54.4 ± 1.5 | 54.4 ± 2.0 | 54.8 ± 1.9 | 55.3 ± 2.4 |
| | | 182 | 57.2 ± 1.4 | 57.7 ± 2.0 | 58.1 ± 2.0 | 57.8 ± 2.4 |
| | | 209 | 54.7 ± 2.8 | | | 56.7 ± 2.2 |
| **MCH (pg)** | M | 91 | 17.3 ± 1.0 | 17.1 ± 0.8 | 16.9 ± 0.6 | 16.8 ± 0.4 |
| | | 181 | 16.2 ± 0.5 | 16.2 ± 0.4 | 16.3 ± 0.6 | 16.1 ± 1.2 |
| | | 209 | 15.7 ± 0.5 | | | 16.3 ± 0.7 |
| | F | 92 | 17.4 ± 0.5 | 17.7 ± 0.6 | 17.7 ± 0.7 | 17.8 ± 0.8 |
| | | 182 | 17.3 ± 0.5 | 17.4 ± 0.6 | 17.5 ± 0.6 | 17.6 ± 0.7 |
| | | 209 | 16.7 ± 0.7 | | | 17.5 ± 0.7 |
| **MCHC (g/L)** | M | 91 | 333 ± 16 | 327 ± 14 | 324 ± 7 | 323 ± 4 |
| | | 181 | 320 ± 5 | 315 ± 4 | 315 ± 5 | 308 ± 21 |
| | | 209 | 310 ± 5 | | | 304 ± 3 |
| | F | 92 | 320 ± 7 | 324 ± 3 | 322 ± 5 | 322 ± 5 |
| | | 182 | 303 ± 5 | 301 ± 4 | 302 ± 5 | 304 ± 5 |
| | | 209 | 306 ± 4 | | | 308 ± 4 |

| **Parameters** | **Sex** | **Days** | **G1/G1R<br>0 mg/kg/day** | **G2<br>25 mg/kg/day** | **G3<br>50 mg/kg/day** | **G4/G4R<br>100 mg/kg/day** |
| --- | --- | --- | --- | --- | --- | --- |
| **Retic A ($10^{12}$/L)** | M | 91 | 0.165 ± 0.029 | 0.166 ± 0.043 | 0.172 ± 0.035 | 0.154 ± 0.017 |
| | | 181 | 0.272 ± 0.046 | 0.263 ± 0.047 | 0.260 ± 0.032 | 0.255 ± 0.028 |
| | | 209 | 0.285 ± 0.028 | | | 0.307 ± 0.053 |
| | F | 92 | 0.168 ± 0.045 | 0.157 ± 0.034 | 0.178 ± 0.038 | 0.167 ± 0.026 |
| | | 182 | 0.233 ± 0.056 | 0.233 ± 0.035 | 0.214 ± 0.043 | 0.227 ± 0.043 |
| | | 209 | 0.282 ± 0.052 | | | 0.213 ± 0.039 |
| **Retic (%)** | M | 91 | 1.83 ± 0.30 | 1.84 ± 0.57 | 1.85 ± 0.37 | 1.65 ± 0.19 |
| | | 181 | 2.82 ± 0.45 | 2.71 ± 0.47 | 2.76 ± 0.32 | 2.74 ± 0.34 |
| | | 209 | 2.80 ± 0.22 | | | 3.20 ± 0.66 |
| | F | 92 | 1.97 ± 0.58 | 1.92 ± 0.44 | 2.15 ± 0.53 | 2.07 ± 0.35 |
| | | 182 | 2.76 ± 0.73 | 2.76 ± 0.46 | 2.54 ± 0.55 | 2.70 ± 0.48 |
| | | 209 | 3.08 ± 0.60 | | | 2.71 ± 0.51 |
| **RDW (%)** | M | 91 | 12.4 ± 0.5 | 11.9 ± 0.6 | 12.4 ± 0.7 | 12.1 ± 0.4 |
| | | 181 | 13.2 ± 0.4 | 13.0 ± 0.5 | 13.3 ± 0.5 | 13.0 ± 0.5 |
| | | 209 | 13.1 ± 0.6 | | | 13.0 ± 0.6 |
| | F | 92 | 11.2 ± 0.6 | 11.2 ± 0.7 | 11.2 ± 0.6 | 11.3 ± 0.6 |
| | | 182 | 11.4 ± 0.5 | 11.5 ± 0.4 | 11.4 ± 0.6 | 11.4 ± 0.5 |
| | | 209 | 12.3 ± 0.8 | | | 11.5 ± 0.5 |
| **HDW (g/L)** | M | 91 | 25.7 ± 2.4 | 24.4 ± 1.7 | 25.2 ± 1.9 | 24.3 ± 1.0 |
| | | 181 | 28.7 ± 1.1 | 27.4 ± 1.1 | 27.9 ± 1.3 | 27.9 ± 1.1 |
| | | 209 | 26.9 ± 1.6 | | | 26.7 ± 1.2 |
| | F | 92 | 20.8 ± 1.1 | 21.2 ± 1.3 | 21.4 ± 1.4 | 21.6 ± 1.4 |
| | | 182 | 21.3 ± 1.1 | 21.8 ± 1.0 | 21.9 ± 1.6 | 22.5 ± 1.5 |
| | | 209 | 24.5 ± 2.1 | | | 23.9 ± 1.8 |
| **Hyper (%)** | M | 91 | 3.6 ± 1.7 | 2.8 ± 1.1 | 3.1 ± 1.2 | 2.8 ± 0.8 |
| | | 181 | 11.1 ± 2.5 | 7.9 ± 2.1 | 7.7 ± 2.0 | 5.7 ± 1.4 |
| | | 209 | 4.3 ± 1.4 | | | 3.4 ± 0.8 |
| | F | 92 | 1.4 ± 0.5 | 1.7 ± 0.7 | 1.6 ± 0.6 | 1.6 ± 0.7 |
| | | 182 | 1.0 ± 0.5 | 0.9 ± 0.4 | 0.9 ± 0.6 | 1.3 ± 0.8 |
| | | 209 | 3.1 ± 1.4 | | | 3.5 ± 1.9 |
| **Hypo (%)** | M | 91 | 0.1 ± 0.1 | 0.2 ± 0.1 | 0.1 ± 0.1 | 0.1 ± 0.0 |
| | | 181 | 0.1 ± 0.0 | 0.1 ± 0.0 | 0.1 ± 0.0 | 0.1 ± 0.0 |
| | | 209 | 0.1 ± 0.0 | | | 0.1 ± 0.0 |
| | F | 92 | 0.1 ± 0.0 | 0.1 ± 0.0 | 0.1 ± 0.0 | 0.1 ± 0.0 |
| | | 182 | 0.1 ± 0.1 | 0.1 ± 0.0 | 0.1 ± 0.0 | 0.1 ± 0.0 |
| | | 209 | 0.1 ± 0.0 | | | 0.1 ± 0.0 |
| **Macro (%)** | M | 91 | 0.0 ± 0.0 | 0.0 ± 0.0 | 0.0 ± 0.0 | 0.0 ± 0.0 |
| | | 181 | 0.0 ± 0.0 | 0.0 ± 0.0 | 0.0 ± 0.0 | 0.0 ± 0.0 |
| | | 209 | 0.0 ± 0.0 | | | 0.0 ± 0.0 |
| | F | 92 | 0.0 ± 0.0 | 0.0 ± 0.0 | 0.0 ± 0.0 | 0.0 ± 0.0 |
| | | 182 | 0.0 ± 0.0 | 0.0 ± 0.0 | 0.0 ± 0.0 | 0.0 ± 0.0 |
| | | 209 | 0.0 ± 0.0 | | | 0.0 ± 0.0 |

| Parameters | Sex | Days | G1/G1R<br>0 mg/kg/day | G2<br>25 mg/kg/day | G3<br>50 mg/kg/day | G4/G4R<br>100 mg/kg/day |
|---|---|---|---|---|---|---|
| **Micro (%)** | M | 91 | 0.0 ± 0.0 | 0.0 ± 0.0 | 0.0 ± 0.0 | 0.0 ± 0.0 |
| | | 181 | 0.0 ± 0.0 | 0.0 ± 0.0 | 0.0 ± 0.0 | 0.0 ± 0.0 |
| | | 209 | 0.0 ± 0.0 | | | 0.0 ± 0.0 |
| | F | 92 | 0.0 ± 0.0 | 0.0 ± 0.0 | 0.0 ± 0.0 | 0.0 ± 0.0 |
| | | 182 | 0.0 ± 0.0 | 0.0 ± 0.0 | 0.0 ± 0.0 | 0.0 ± 0.0 |
| | | 209 | 0.0 ± 0.0 | | | 0.0 ± 0.0 |
| **RBC Fragments ($10^{12}$/L)** | M | 91 | 0.11 ± 0.02 | 0.11 ± 0.02 | 0.11 ± 0.02 | 0.12 ± 0.03 |
| | | 181 | 0.14 ± 0.01 | 0.15 ± 0.02 | 0.15 ± 0.01 | 0.14 ± 0.02 |
| | | 209 | 0.15 ± 0.01 | | | 0.15 ± 0.03 |
| | F | 92 | 0.12 ± 0.02 | 0.12 ± 0.02 | 0.12 ± 0.01 | 0.11 ± 0.01 |
| | | 182 | 0.13 ± 0.01 | 0.13 ± 0.02 | 0.13 ± 0.01 | 0.14 ± 0.01 |
| | | 209 | 0.15 ± 0.02 | | | 0.16 ± 0.01 |
| **RBC Ghosts ($10^{12}$/L)** | M | 91 | 0.09 ± 0.01 | 0.09 ± 0.01 | 0.08 ± 0.01 | 0.08 ± 0.01 |
| | | 181 | 0.11 ± 0.01 | 0.11 ± 0.01 | 0.10 ± 0.01 | 0.10 ± 0.01 |
| | | 209 | 0.11 ± 0.01 | | | 0.13 ± 0.02 |
| | F | 92 | 0.10 ± 0.01 | 0.09 ± 0.01 | 0.09 ± 0.01 | 0.10 ± 0.02 |
| | | 182 | 0.16 ± 0.02 | 0.16 ± 0.02 | 0.17 ± 0.02 | 0.17 ± 0.02 |
| | | 209 | 0.14 ± 0.02 | | | 0.15 ± 0.02 |
| **PLT ($10^{9}$/L)** | M | 91 | 1386 ± 127 | 1370 ± 108 | 1319 ± 152 | 1341 ± 186 |
| | | 181 | 1430 ± 94 | 1436 ± 126 | 1445 ± 94 | 1483 ± 140 |
| | | 209 | 1426 ± 100 | | | 1403 ± 140 |
| | F | 92 | 1435 ± 120 | 1369 ± 148 | 1314 ± 92 | 1299 ± 125 |
| | | 182 | 1483 ± 96 | 1591 ± 109 | 1614 ± 112 | 1667 ± 106 |
| | | 209 | 1484 ± 100 | | | 1578 ± 95 |
| **MPV (fL)** | M | 91 | 11.2 ± 0.5 | 11.2 ± 0.6 | 10.8 ± 0.5 | 10.2 ± 0.5 |
| | | 181 | 11.4 ± 0.4 | 11.7 ± 0.4 | 11.8 ± 0.4 | 11.6 ± 0.4 |
| | | 209 | 11.8 ± 0.6 | | | 12.2 ± 0.7 |
| | F | 92 | 11.1 ± 0.5 | 11.2 ± 0.7 | 10.8 ± 0.4 | 10.9 ± 0.3 |
| | | 182 | 11.8 ± 0.6 | 12.0 ± 0.4 | 12.3 ± 0.5 | 12.4 ± 0.7 |
| | | 209 | 12.1 ± 0.4 | | | 12.3 ± 0.4 |
| **WBC ($10^{9}$/L)** | M | 91 | 10.52 ± 2.41 | 10.21 ± 2.15 | 9.14 ± 1.67 | 10.61 ± 2.01 |
| | | 181 | 10.30 ± 2.18 | 9.83 ± 1.74 | 9.80 ± 1.53 | 9.33 ± 1.76 |
| | | 209 | 10.26 ± 1.38 | | | 8.86 ± 2.57 |
| | F | 92 | 5.30 ± 1.72 | 5.28 ± 1.52 | 5.67 ± 1.66 | 5.95 ± 1.26 |
| | | 182 | 5.09 ± 1.48 | 4.96 ± 1.26 | 5.23 ± 1.35 | 5.33 ± 1.18 |
| | | 209 | 6.21 ± 1.53 | | | 5.28 ± 1.47 |
| **Neut A ($10^{9}$/L)** | M | 91 | 2.81 ± 0.94 | 2.82 ± 1.46 | 2.46 ± 0.60 | 2.71 ± 0.94 |
| | | 181 | 3.04 ± 0.80 | 2.80 ± 0.61 | 2.44 ± 0.65 | 2.65 ± 0.65 |
| | | 209 | 3.10 ± 0.60 | | | 2.95 ± 0.99 |
| | F | 92 | 1.18 ± 0.50 | 1.35 ± 0.51 | 1.02 ± 0.30 | 0.95 ± 0.35 |
| | | 182 | 1.38 ± 0.53 | 1.22 ± 0.33 | 1.26 ± 0.50 | 1.13 ± 0.37 |
| | | 209 | 1.77 ± 0.45 | | | 1.40 ± 0.50 |

| Parameters | Sex | Days | G1/G1R<br>0 mg/kg/day | G2<br>25 mg/kg/day | G3<br>50 mg/kg/day | G4/G4R<br>100 mg/kg/day |
|---|---|---|---|---|---|---|
| **Lymp A ($10^9$/L)** | M | 91 | 7.10 ± 1.74 | 6.73 ± 1.34 | 6.12 ± 1.19 | 7.23 ± 1.31 |
| | | 181 | 6.60 ± 1.68 | 6.44 ± 1.25 | 6.77 ± 0.93 | 6.12 ± 1.30 |
| | | 209 | 6.56 ± 1.15 | | | 5.41 ± 1.71 |
| | F | 92 | 3.87 ± 1.32 | 3.68 ± 1.18 | 4.37 ± 1.41 | 4.74 ± 1.08 |
| | | 182 | 3.42 ± 0.99 | 3.45 ± 0.98 | 3.64 ± 0.97 | 3.90 ± 1.01 |
| | | 209 | 4.04 ± 1.16 | | | 3.51 ± 0.99 |
| **Mono A ($10^9$/L)** | M | 91 | 0.38 ± 0.12 | 0.40 ± 0.14 | 0.35 ± 0.11 | 0.41 ± 0.09 |
| | | 181 | 0.44 ± 0.11 | 0.38 ± 0.10 | 0.38 ± 0.13 | 0.36 ± 0.11 |
| | | 209 | 0.41 ± 0.11 | | | 0.35 ± 0.10 |
| | F | 92 | 0.14 ± 0.07 | 0.14 ± 0.06 | 0.16 ± 0.06 | 0.14 ± 0.05 |
| | | 182 | 0.19 ± 0.08 | 0.18 ± 0.07 | 0.22 ± 0.11 | 0.18 ± 0.05 |
| | | 209 | 0.28 ± 0.07 | | | 0.25 ± 0.10 |
| **Baso A ($10^9$/L)** | M | 91 | 0.04 ± 0.02 | 0.03 ± 0.01 | 0.03 ± 0.01 | 0.04 ± 0.01 |
| | | 181 | 0.03 ± 0.01 | 0.02 ± 0.01 | 0.02 ± 0.01 | 0.02 ± 0.01 |
| | | 209 | 0.03 ± 0.01 | | | 0.02 ± 0.01 |
| | F | 92 | 0.01 ± 0.01 | 0.01 ± 0.01 | 0.01 ± 0.01 | 0.01 ± 0.01 |
| | | 182 | 0.01 ± 0.01 | 0.01 ± 0.01 | 0.01 ± 0.01 | 0.01 ± 0.01 |
| | | 209 | 0.01 ± 0.01 | | | 0.01 ± 0.01 |
| **Eosi A ($10^9$/L)** | M | 91 | 0.11 ± 0.04 | 0.15 ± 0.06 | 0.11 ± 0.03 | 0.14 ± 0.03 |
| | | 181 | 0.11 ± 0.04 | 0.13 ± 0.04 | 0.12 ± 0.05 | 0.12 ± 0.04 |
| | | 209 | 0.10 ± 0.04 | | | 0.08 ± 0.02 |
| | F | 92 | 0.07 ± 0.02 | 0.07 ± 0.03 | 0.07 ± 0.03 | 0.06 ± 0.02 |
| | | 182 | 0.07 ± 0.03 | 0.07 ± 0.02 | 0.07 ± 0.03 | 0.06 ± 0.02 |
| | | 209 | 0.07 ± 0.02 | | | 0.08 ± 0.03 |
| **PT (seconds)** | M | 91 | 15.9 ± 0.6 | 16.1 ± 0.5 | 15.8 ± 0.8 | 15.7 ± 0.8 |
| | | 181 | 16.9 ± 0.9 | 16.7 ± 0.7 | 17.0 ± 1.6 | 17.0 ± 0.8 |
| | | 209 | 16.6 ± 0.8 | | | 16.7 ± 0.9 |
| | F | 92 | 16.2 ± 0.7 | 16.3 ± 1.0 | 16.0 ± 0.7 | 16.4 ± 0.5 |
| | | 182 | 16.8 ± 0.6 | 16.5 ± 0.6 | 16.2 ± 0.8 | 16.8 ± 0.8 |
| | | 209 | 16.6 ± 1.0 | | | 16.4 ± 0.7 |
| **APTT (seconds)** | M | 91 | 13.8 ± 2.0 | 14.2 ± 2.1 | 14.8 ± 2.0 | 13.7 ± 1.8 |
| | | 181 | 15.7 ± 1.6 | 15.7 ± 1.7 | 16.0 ± 1.4 | 16.4 ± 1.4 |
| | | 209 | 10.5 ± 2.3 | | | 10.8 ± 1.5 |
| | F | 92 | 12.3 ± 2.3 | 13.6 ± 2.1 | 13.3 ± 1.6 | 13.6 ± 1.7 |
| | | 182 | 13.5 ± 1.6 | 12.9 ± 2.1 | 14.3 ± 1.8 | 13.2 ± 1.6 |
| | | 209 | 9.9 ± 1.7 | | | 11.4 ± 2.1 |

Values are mean ± SD. Rats: n = 20 per sex per group (G1-G4) at the main assessments and n = 10 per sex for G1R and G4R at recovery (Day 209) G2 and G3 were not assessed at recovery (blank cells). Days 91 and 181: males (M); days 92 and 182: females (F); day 209: recovery. Units are given in the Parameter column. *$p < 0.05$ versus the vehicle control group.; recovery groups were compared as G1R vs G4R.

**Abbreviations**: RBC, red blood cell count; HGB, haemoglobin; HCT, haematocrit; MCV, mean corpuscular volume; MCH, mean corpuscular haemoglobin; MCHC, mean corpuscular haemoglobin concentration; Retic A, absolute reticulocyte count; RDW, red cell distribution width; HDW, haemoglobin distribution width; Hyper/Hypo, hyperchromic/hypochromic red cells; Macro/Micro, macrocytic/microcytic red cells; PLT, platelet count; MPV, mean platelet volume; WBC, white blood cell count; Neut/Lymp/Mono/Baso/Eosi A, absolute neutrophil/lymphocyte/monocyte/basophil/eosinophil counts; PT, prothrombin time; APTT, activated partial thromboplastin time.

**TABLE S7**. Summary of Clinical Chemistry Parameters in Wistar rats

| Parameters | Sex | Days | G1/G1R<br>0 mg/kg/day | G2<br>25 mg/kg/day | G3<br>50 mg/kg/day | G4/G4R<br>100 mg/kg/day |
|---|---|---|---|---|---|---|
| **Glu (mmol/L)** | M | 91 | 6.42 ± 0.68 | 6.69 ± 0.84 | 7.51* ± 0.80 | 6.93 ± 0.50 |
| | | 181 | 6.76 ± 0.77 | 6.65 ± 0.83 | 7.00 ± 0.74 | 7.01 ± 0.52 |
| | | 209 | 6.67 ± 0.74 | | | 6.25 ± 0.53 |
| | F | 92 | 6.72 ± 0.69 | 7.06 ± 0.60 | 7.92* ± 0.91 | 8.06* ± 0.79 |
| | | 182 | 7.14 ± 0.70 | 7.39 ± 0.80 | 7.25 ± 0.72 | 7.37 ± 0.56 |
| | | 209 | 6.65 ± 0.48 | | | 6.91 ± 0.78 |
| **BUN (mmol/L)** | M | 91 | 4.89 ± 0.69 | 5.05 ± 0.76 | 5.37 ± 0.77 | 5.21 ± 0.44 |
| | | 181 | 4.93 ± 0.71 | 5.12 ± 0.53 | 5.37 ± 0.81 | 5.15 ± 0.96 |
| | | 209 | 5.62 ± 0.95 | | | 4.80* ± 0.56 |
| | F | 92 | 5.46 ± 0.99 | 5.36 ± 0.65 | 5.24 ± 0.88 | 5.67 ± 1.09 |
| | | 182 | 5.32 ± 0.94 | 6.00 ± 1.12 | 5.83 ± 1.44 | 5.14 ± 1.12 |
| | | 209 | 6.39 ± 0.86 | | | 5.37* ± 0.80 |
| **Creat (µmol/L)** | M | 91 | 45 ± 4 | 42 ± 4 | 42 ± 6 | 42 ± 5 |
| | | 181 | 43 ± 4 | 43 ± 7 | 45 ± 9 | 43 ± 5 |
| | | 209 | 48 ± 7 | | | 45 ± 4 |
| | F | 92 | 55 ± 3 | 53 ± 5 | 53 ± 8 | 49* ± 5 |
| | | 182 | 53 ± 6 | 56 ± 9 | 51 ± 7 | 51 ± 7 |
| | | 209 | 57 ± 9 | | | 53 ± 5 |
| **AST (U/L)** | M | 91 | 87 ± 17 | 103 ± 82 | 85 ± 11 | 94 ± 27 |
| | | 181 | 92 ± 16 | 89 ± 13 | 88 ± 22 | 85 ± 12 |
| | | 209 | 164 ± 95 | | | 93* ± 17 |
| | F | 92 | 113 ± 57 | 95 ± 22 | 88 ± 13 | 87 ± 11 |
| | | 182 | 149 ± 57 | 102* ± 32 | 96* ± 14 | 102* ± 12 |
| | | 209 | 194 ± 117 | | | 163 ± 167 |
| **ALT (U/L)** | M | 91 | 47 ± 26 | 48 ± 32 | 40 ± 9 | 45 ± 16 |
| | | 181 | 45 ± 13 | 44 ± 14 | 42 ± 11 | 41 ± 7 |
| | | 209 | 103 ± 90 | | | 56 ± 15 |
| | F | 92 | 40 ± 15 | 35 ± 9 | 31 ± 7 | 35 ± 10 |
| | | 182 | 47 ± 19 | 38* ± 11 | 36* ± 8 | 35* ± 6 |
| | | 209 | 60 ± 22 | | | 66 ± 65 |
| **GGT (U/L)** | M | 91 | 5 ± 1 | 5 ± 1 | 5 ± 1 | 5 ± 1 |
| | | 181 | 4 ± 1 | 5 ± 1 | 5 ± 1 | 5 ± 1 |
| | | 209 | 5 ± 1 | | | 5 ± 0 |
| | F | 92 | 5 ± 1 | 5 ± 1 | 5 ± 1 | 4* ± 1 |
| | | 182 | 5 ± 1 | 5 ± 1 | 4 ± 1 | 5 ± 1 |
| | | 209 | 5 ± 1 | | | 6 ± 1 |

| **Parameters** | **Sex** | **Days** | **G1/G1R<br>0 mg/kg/day** | **G2<br>25 mg/kg/day** | **G3<br>50 mg/kg/day** | **G4/G4R<br>100 mg/kg/day** |
|---|---|---|---|---|---|---|
| **ALP (U/L)** | M | 91 | 65 ± 10 | 72 ± 18 | 80 ± 39 | 96* ± 41 |
| | | 181 | 75 ± 13 | 80 ± 16 | 82 ± 22 | 98* ± 32 |
| | | 209 | 80 ± 19 | | | 74 ± 16 |
| | F | 92 | 30 ± 6 | 31 ± 12 | 35 ± 10 | 46 ± 29 |
| | | 182 | 37 ± 8 | 38 ± 10 | 38 ± 8 | 58* ± 28 |
| | | 209 | 35 ± 11 | | | 37 ± 19 |
| **T.Bil (µmol/L)** | M | 91 | 1.89 ± 0.55 | 2.26 ± 0.66 | 2.18 ± 0.43 | 2.13 ± 0.58 |
| | | 181 | 2.41 ± 0.45 | 2.38 ± 0.57 | 2.20 ± 0.57 | 2.17 ± 0.47 |
| | | 209 | 2.99 ± 0.52 | | | 2.41* ± 0.58 |
| | F | 92 | 2.36 ± 0.65 | 2.67 ± 0.68 | 2.26 ± 0.43 | 2.67 ± 0.57 |
| | | 182 | 2.61 ± 0.81 | 2.63 ± 0.54 | 2.31 ± 0.79 | 2.52 ± 0.85 |
| | | 209 | 3.40 ± 0.92 | | | 3.52 ± 2.29 |
| **T.Chol (mmol/L)** | M | 91 | 2.03 ± 0.34 | 2.54* ± 0.62 | 2.40* ± 0.51 | 2.67* ± 0.53 |
| | | 181 | 2.25 ± 0.46 | 2.58 ± 0.56 | 2.41 ± 0.40 | 2.57 ± 0.43 |
| | | 209 | 2.69 ± 0.57 | | | 2.60 ± 0.80 |
| | F | 92 | 2.73 ± 0.47 | 2.90 ± 0.53 | 2.80 ± 0.52 | 2.91 ± 0.57 |
| | | 182 | 2.86 ± 0.51 | 3.11 ± 0.63 | 2.87 ± 0.73 | 3.21 ± 0.74 |
| | | 209 | 3.29 ± 0.77 | | | 4.09 ± 2.03 |
| **Trig (mmol/L)** | M | 91 | 1.27 ± 0.39 | 1.22 ± 0.61 | 1.05 ± 0.47 | 1.42 ± 0.66 |
| | | 181 | 1.23 ± 0.38 | 1.22 ± 0.40 | 1.34 ± 0.75 | 1.35 ± 0.59 |
| | | 209 | 1.51 ± 0.66 | | | 1.50 ± 0.70 |
| | F | 92 | 0.76 ± 0.37 | 0.64 ± 0.26 | 0.56 ± 0.20 | 0.60 ± 0.16 |
| | | 182 | 1.23 ± 0.61 | 0.89 ± 0.47 | 1.12 ± 0.67 | 0.90 ± 0.41 |
| | | 209 | 2.22 ± 0.96 | | | 1.94 ± 1.47 |
| **T.Pro (g/L)** | M | 91 | 73.3 ± 2.0 | 75.2 ± 2.8 | 75.0 ± 4.1 | 74.7 ± 2.8 |
| | | 181 | 76.3 ± 2.7 | 76.3 ± 3.1 | 75.0 ± 3.5 | 73.9* ± 2.1 |
| | | 209 | 76.1 ± 2.8 | | | 75.5 ± 3.7 |
| | F | 92 | 75.8 ± 3.6 | 78.6 ± 2.9 | 77.4 ± 3.3 | 77.3 ± 3.2 |
| | | 182 | 79.7 ± 3.5 | 81.9 ± 4.2 | 82.0 ± 3.2 | 79.6 ± 3.9 |
| | | 209 | 80.0 ± 4.9 | | | 79.3 ± 3.8 |
| **ALB (g/L)** | M | 91 | 38.2 ± 0.4 | 38.7* ± 0.6 | 38.7* ± 0.9 | 38.8* ± 0.7 |
| | | 181 | 38.9 ± 0.6 | 39.2 ± 0.8 | 38.8 ± 0.8 | 38.5 ± 0.7 |
| | | 209 | 38.2 ± 0.7 | | | 37.7 ± 0.8 |
| | F | 92 | 40.1 ± 0.8 | 40.9* ± 0.9 | 40.4 ± 1.0 | 40.7 ± 0.8 |
| | | 182 | 33.7 ± 1.1 | 34.5* ± 0.9 | 34.7* ± 0.7 | 34.5* ± 1.0 |
| | | 209 | 39.6 ± 1.3 | | | 38.7 ± 1.1 |
| **GLOB (g/L)** | M | 91 | 35.1 ± 1.8 | 36.5 ± 2.4 | 36.3 ± 3.3 | 35.8 ± 2.2 |
| | | 181 | 37.4 ± 2.3 | 37.0 ± 2.5 | 36.3 ± 2.7 | 35.4* ± 1.6 |
| | | 209 | 37.9 ± 2.4 | | | 37.8 ± 3.0 |
| | F | 92 | 35.7 ± 3.0 | 37.6 ± 2.2 | 37.0 ± 2.5 | 36.6 ± 2.6 |
| | | 182 | 46.0 ± 3.3 | 47.4 ± 3.4 | 47.3 ± 2.7 | 45.0 ± 3.3 |
| | | 209 | 40.4 ± 3.8 | | | 40.5 ± 3.3 |

| **Parameters** | **Sex** | **Days** | **G1/G1R<br>0 mg/kg/day** | **G2<br>25 mg/kg/day** | **G3<br>50 mg/kg/day** | **G4/G4R<br>100 mg/kg/day** |
|---|---|---|---|---|---|---|
| **A/G (ratio)** | M | 91 | 1.09 ± 0.05 | 1.06 ± 0.06 | 1.07 ± 0.08 | 1.09 ± 0.05 |
| | | 181 | 1.04 ± 0.06 | 1.06 ± 0.06 | 1.07 ± 0.06 | 1.09 ± 0.04 |
| | | 209 | 1.01 ± 0.06 | | | 1.00 ± 0.07 |
| | F | 92 | 1.13 ± 0.08 | 1.09 ± 0.05 | 1.09 ± 0.06 | 1.12 ± 0.07 |
| | | 182 | 0.74 ± 0.06 | 0.73 ± 0.04 | 0.74 ± 0.04 | 0.77 ± 0.05 |
| | | 209 | 0.99 ± 0.07 | | | 0.96 ± 0.07 |
| **Pi (mmol/L)** | M | 91 | 1.83 ± 0.17 | 1.93 ± 0.16 | 1.90 ± 0.19 | 1.99* ± 0.16 |
| | | 181 | 1.77 ± 0.13 | 1.81 ± 0.10 | 1.85 ± 0.15 | 1.87 ± 0.15 |
| | | 209 | 1.80 ± 0.19 | | | 1.79 ± 0.16 |
| | F | 92 | 1.45 ± 0.15 | 1.52 ± 0.20 | 1.49 ± 0.19 | 1.50 ± 0.12 |
| | | 182 | 1.46 ± 0.16 | 1.47 ± 0.21 | 1.49 ± 0.32 | 1.62* ± 0.16 |
| | | 209 | 1.49 ± 0.15 | | | 1.56 ± 0.15 |
| **Ca (mmol/L)** | M | 91 | 3.06 ± 0.09 | 2.92* ± 0.15 | 2.78* ± 0.17 | 3.09 ± 0.10 |
| | | 181 | 2.91 ± 0.17 | 2.88 ± 0.12 | 2.95 ± 0.17 | 3.05* ± 0.10 |
| | | 209 | 2.99 ± 0.07 | | | 3.07 ± 0.13 |
| | F | 92 | 2.98 ± 0.11 | 2.94 ± 0.10 | 2.80* ± 0.15 | 2.75* ± 0.15 |
| | | 182 | 3.03 ± 0.10 | 3.02 ± 0.12 | 2.94 ± 0.13 | 3.08 ± 0.11 |
| | | 209 | 3.04 ± 0.13 | | | 3.12 ± 0.12 |
| **Na (mEq/L)** | M | 91 | 142.5 ± 1.0 | 143.3 ± 1.6 | 143.2 ± 1.4 | 142.9 ± 0.9 |
| | | 181 | 146.4 ± 1.6 | 146.1 ± 1.5 | 145.6 ± 1.4 | 144.7* ± 1.4 |
| | | 209 | 146.7 ± 1.2 | | | 146.9 ± 1.2 |
| | F | 92 | 141.3 ± 1.1 | 140.7 ± 1.1 | 141.2 ± 1.0 | 140.7 ± 1.6 |
| | | 182 | 141.5 ± 2.6 | 143.7* ± 1.6 | 144.4* ± 1.9 | 142.7 ± 1.7 |
| | | 209 | 143.5 ± 1.2 | | | 142.6 ± 1.9 |
| **K (mEq/L)** | M | 91 | 3.58 ± 0.17 | 3.49 ± 0.15 | 3.53 ± 0.19 | 3.77* ± 0.27 |
| | | 181 | 3.45 ± 0.21 | 3.54 ± 0.31 | 3.61 ± 0.28 | 3.47 ± 0.18 |
| | | 209 | 3.56 ± 0.24 | | | 3.42 ± 0.16 |
| | F | 92 | 3.04 ± 0.23 | 2.90 ± 0.20 | 2.99 ± 0.22 | 3.37* ± 0.29 |
| | | 182 | 2.97 ± 0.30 | 2.91 ± 0.31 | 3.11 ± 0.40 | 3.08 ± 0.26 |
| | | 209 | 3.23 ± 0.29 | | | 3.20 ± 0.27 |
| **Cl (mEq/L)** | M | 91 | 105.1 ± 1.2 | 105.2 ± 1.6 | 105.5 ± 1.5 | 105.2 ± 1.1 |
| | | 181 | 105.1 ± 0.9 | 105.3 ± 0.9 | 105.0 ± 1.1 | 104.5 ± 1.3 |
| | | 209 | 105.9 ± 1.3 | | | 106.3 ± 1.2 |
| | F | 92 | 105.9 ± 1.5 | 104.9* ± 0.9 | 105.6 ± 1.1 | 106.2 ± 1.3 |
| | | 182 | 104.1 ± 2.2 | 103.6 ± 1.7 | 105.1 ± 1.6 | 104.4 ± 1.5 |
| | | 209 | 103.4 ± 1.2 | | | 104.0 ± 1.9 |

Values are mean ± SD. Rats: n = 20 per sex per group (G1-G4) at the main assessments and n = 10 per sex for G1R and G4R at recovery (Day 209). G2 and G3 were not assessed at recovery (blank cells). Days 91 and 181: males (M); days 92 and 182: females (F); day 209: recovery. Units are given in the Parameter column. *$p < 0.05$ versus the vehicle control group.; recovery groups were compared as G1R vs G4R.

**Abbreviations:** Glu, glucose; BUN, blood urea nitrogen; Creat, creatinine; AST, aspartate aminotransferase; ALT, alanine aminotransferase; GGT, gamma-glutamyl transferase; ALP, alkaline phosphatase; T.Bil, total bilirubin; T.Chol, total cholesterol; Trig, triglycerides; T.Pro, total protein; ALB, albumin; GLOB, globulin; A/G, albumin/globulin ratio; Pi, inorganic phosphorus; Ca, calcium; Na, sodium; K, potassium; Cl, chloride.

**TABLE S8**. Summary of Clinical Analysis of Urine in Wistar rats

| Parameters | Sex | Days | G1/G1R<br>0 mg/kg/day | G2<br>25 mg/kg/day | G3<br>50 mg/kg/day | G4/G4R<br>100 mg/kg/day |
|---|---|---|---|---|---|---|
| **Volume (mL)**[1] | M | 91 | 37.5 | 40.0 | 32.3 | 38.0 |
| | | 181 | 43.3 | 43.5 | 44.8 | 42.6 |
| | | 209 | 43.0 | | | 43.3 |
| | F | 92 | 29.3 | 25.8 | 30.6 | 30.3 |
| | | 182 | 33.5 | 35.1 | 27.0 | 31.0 |
| | | 209 | 39.8 | | | 44.5 |
| **Glucose (mmol/L)** [2] | M | 91 | 0 | 0 | 0 | 0 |
| | | 181 | 0 | 0 | 0 | 0 |
| | | 209 | 0 | | | 0 |
| | F | 92 | 0 | 0 | 0 | 0 |
| | | 182 | 0 | 0 | 0 | 0 |
| | | 209 | 0 | | | 0 |
| **Bilirubin (µmol/L)** [2] | M | 91 | 0 | 0 | 0 | 0 |
| | | 181 | 0 | 0 | 0 | 0 |
| | | 209 | 0 | | | 0 |
| | F | 92 | 0 | 0 | 0 | 0 |
| | | 182 | 0 | 0 | 0 | 0 |
| | | 209 | 0 | | | 0 |
| **Ketone Bodies (mmol/L)** [2] | M | 91 | 0 | 0 | 0 | 1 |
| | | 181 | 0 | 0 | 0 | 1 |
| | | 209 | 0 | | | 0 |
| | F | 92 | 0 | 0 | 0 | 0 |
| | | 182 | 0 | 0 | 0 | 0 |
| | | 209 | 0 | | | 0 |
| **Specific gravity**[1] | M | 91 | 1.009 | 1.009 | 1.012 | 1.009 |
| | | 181 | 1.012 | 1.008 | 1.009 | 1.009 |
| | | 209 | 1.007 | | | 1.005 |
| | F | 92 | 1.008 | 1.008 | 1.008 | 1.007 |
| | | 182 | 1.008 | 1.008 | 1.008 | 1.009 |
| | | 209 | 1.007 | | | 1.006 |
| **pH**[1] | M | 91 | 8.6 | 8.7 | 8.8 | 8.7 |
| | | 181 | 8.6 | 8.7 | 8.8 | 8.6 |
| | | 209 | 8.6 | | | 8.7 |
| | F | 92 | 8.7 | 8.5 | 8.3 | 8.5 |
| | | 182 | 8.8 | 8.7 | 8.9 | 8.8 |
| | | 209 | 8.5 | | | 8.6 |

| **Parameters** | **Sex** | **Days** | **G1/G1R<br>0 mg/kg/day** | **G2<br>25 mg/kg/day** | **G3<br>50 mg/kg/day** | **G4/G4R<br>100 mg/kg/day** |
| --- | --- | --- | --- | --- | --- | --- |
| **Proteins (g/L)** [2] | M | 91 | 0 | 2 | 8 | 3 |
| | | 181 | 1 | 3 | 4 | 7 |
| | | 209 | 2 | | | 3 |
| | F | 92 | 1 | 3 | 3 | 5 |
| | | 182 | 2 | 1 | 12 | 9 |
| | | 209 | 3 | | | 6 |
| **Urobilinogen (µmol/L)** [2,3] | M | 91 | 0 | 0 | 0 | 0 |
| | | 181 | 0 | 0 | 0 | 0 |
| | | 209 | 0 | | | 0 |
| | F | 92 | 0 | 0 | 0 | 0 |
| | | 182 | 0 | 0 | 0 | 0 |
| | | 209 | 0 | | | 0 |
| **Nitrite**[2] | M | 91 | 0 | 0 | 0 | 0 |
| | | 181 | 0 | 0 | 0 | 0 |
| | | 209 | 43.0 | | | 43.3 |
| | F | 92 | 0 | 0 | 0 | 0 |
| | | 182 | 0 | 0 | 0 | 0 |
| | | 209 | 0 | | | 0 |
| **Erythrocytes**[2] **(Ery/µL)** | M | 91 | 0 | 2 | 2 | 2 |
| | | 181 | 1 | 2 | 4 | 1 |
| | | 209 | 1 | | | 1 |
| | F | 92 | 0 | 1 | 0 | 0 |
| | | 182 | 1 | 2 | 3 | 6 |
| | | 209 | 2 | | | 2 |
| **Leukocytes**[2] **(Leu/µL)** | M | 91 | 5 | 6 | 9 | 7 |
| | | 181 | 4 | 6 | 12 | 17 |
| | | 209 | 4 | | | 7 |
| | F | 92 | 0 | 5 | 11 | 8 |
| | | 182 | 8 | 9 | 14 | 14 |
| | | 209 | 4 | | | 7 |

[1]Mean value; [2]Incidences of findings; [3]Values less than or equal to 3.2 are normal and hence not considered as positive findings/incidence. Rats: n = 20 per sex per group (G1-G4) and n = 10 per sex for G1R and G4R at recovery.

**Table S9**. Integrated 6 months Toxicokinetic Ratios of BAR502 and BAR505 in Beagle Dogs. Toxicokinetic parameters were derived by non-compartmental analysis (NCA) from serial plasma concentration-time profiles (n = 4-6 dogs/sex/dose level). Values represent mean metrics calculated from individual animal parameter values. These dimensionless, mass-based ratios were calculated by dividing metabolite $AUC_{0-24h}$ by parent $AUC_{0-24h}$, both expressed in ng*h/mL.

| Day | Sex | Dose (mg/kg/day) | n dogs | Dose Proportionality* | | | | Sex Ratio (M/F)** | | | | Accumulation Index (Day 180/Day 1)*** | | | | Metabolite / Parent Ratio (M/P)° | |
| --- | --- | --- | --- | --- | --- | --- | --- | --- | --- | --- | --- | --- | --- | --- | --- | --- | --- |
| | | | | **BAR502** | | **BAR505** | | **BAR502** | | **BAR505** | | **BAR502** | | **BAR505** | | | |
| | | | | **$AUC_{last}$ ratio** | **$C_{max}$ ratio** | **$AUC_{last}$ ratio** | **$C_{max}$ ratio** | **$AUC_{last}$ ratio** | **$C_{max}$ ratio** | **$AUC_{last}$ ratio** | **$C_{max}$ ratio** | **$AUC_{last}$ ratio** | **$C_{max}$ ratio** | **$AUC_{last}$ ratio** | **$C_{max}$ ratio** | **$AUC_{last}$ ratio** | **$C_{max}$ ratio** |
| Day 1 | M | **10** | 4 | - | - | - | - | 0.65 | 0.56 | 0.68 | 0.43 | - | - | - | - | 6.03 | 4.54 |
| | | **30** | 4 | 2.49 | 2.22 | 2.57 | 2.18 | 2.22 | 1.50 | 2.23 | 1.88 | - | - | - | - | 6.21 | 4.45 |
| | | **100** | 6 | 7.09 | 5.73 | 4.66 | 4.30 | 1.90 | 1.31 | 2.52 | 2.10 | - | - | - | - | 3.96 | 3.40 |
| | F | **10** | 4 | - | - | - | - | 0.65 | 0.56 | 0.68 | 0.43 | - | - | - | - | 5.83 | 5.88 |
| | | **30** | 4 | 0.74 | 0.82 | 0.78 | 0.50 | 2.22 | 1.50 | 2.23 | 1.88 | - | - | - | - | 6.19 | 3.55 |
| | | **100** | 6 | 2.44 | 2.44 | 1.25 | 0.88 | 1.90 | 1.31 | 2.52 | 2.10 | - | - | - | - | 2.99 | 2.11 |
| Day 180 | M | **10** | 4 | - | - | - | - | 0.90 | 0.94 | 0.60 | 0.67 | 1.19 | 1.16 | 1.57 | 1.85 | 7.95 | 7.24 |
| | | **30** | 4 | 1.73 | 1.64 | 3.99 | 3.53 | 1.14 | 1.41 | 2.12 | 2.08 | 0.83 | 0.86 | 2.44 | 2.99 | 18.29 | 15.58 |
| | | **100** | 6 | 11.24 | 10.38 | 22.63 | 16.23 | 3.09 | 2.74 | 6.76 | 4.76 | 1.89 | 2.10 | 7.63 | 6.98 | 16.00 | 11.33 |
| | F | **10** | 4 | - | - | - | - | 0.90 | 0.94 | 0.60 | 0.67 | 0.87 | 0.69 | 1.78 | 1.18 | 11.95 | 10.14 |
| | | **30** | 4 | 1.37 | 1.10 | 1.12 | 1.14 | 1.14 | 1.41 | 2.12 | 2.08 | 1.61 | 0.91 | 2.56 | 2.70 | 9.83 | 10.52 |
| | | **100** | 6 | 3.27 | 3.56 | 1.99 | 2.29 | 3.09 | 2.74 | 6.76 | 4.76 | 1.16 | 1.00 | 2.84 | 3.08 | 7.32 | 6.51 |

*Dose Proportionality: exposes dose-proportionality relative to the lowest dose (10 mg/kg/day). Ratios reflect systemic exposure increases at 30 and 100 mg/kg/day. **Sex Ratio (M/F): calculated as Male metric / Female metric. Values > 1.00 indicate higher systemic exposure in males, whereas values < 1.00 indicate higher exposure in females. ***Accumulation Ratio (Day 180/Day 1): calculated as Day 180 metric / Day 1 metric following once-daily oral gavage for 180 consecutive days. Indicates systemic drug accumulation or induction upon repeated dosing. Metabolite / Parent Ratio (M/P): calculated as BAR505 metric / BAR502 metric.

**Table S10**. Summary of Haematology and Coagulation Parameters in Beagle Dogs

| Parameters | Sex | Days | G1/G1R<br>0 mg/kg/day | G2<br>10 mg/kg/day | G3<br>30 mg/kg/day | G4/G4R100<br>mg/kg/day |
|---|---|---|---|---|---|---|
| **RBC ($10^{12}$/L)** | M | 90 | 6.81 ± 0.48 | 6.34 ± 0.32 | 6.41 ± 0.47 | 6.84 ± 0.51 |
| | | 181 | 6.42 ± 0.50 | 6.27 ± 0.32 | 6.01 ± 0.43 | 6.47 ± 0.28 |
| | | 209 | 6.73 ± 0.09[n] | | | 6.74 ± 0.30[n] |
| | F | 90 | 7.20 ± 0.74 | 6.62 ± 0.16 | 7.01 ± 0.08 | 6.74 ± 0.31 |
| | | 181 | 6.73 ± 0.56 | 6.34 ± 0.49 | 6.41 ± 0.49 | 6.77 ± 0.57 |
| | | 209 | 6.81 ± 0.64[n] | | | 6.97 ± 0.09[n] |
| **HGB (g/L)** | M | 90 | 150 ± 3 | 139 ± 7[*] | 137 ± 6[*] | 151 ± 6 |
| | | 181 | 151 ± 11 | 141 ± 8 | 136 ± 8[*] | 148 ± 5 |
| | | 209 | 163 ± 8[n] | | | 153 ± 2[n] |
| | F | 90 | 151 ± 15 | 143 ± 5 | 154 ± 6 | 152 ± 6 |
| | | 181 | 159 ± 13 | 149 ± 9 | 154 ± 9 | 158 ± 14 |
| | | 209 | 162 ± 13[n] | | | 157 ± 6[n] |
| **HCT (L/L)** | M | 90 | 0.465 ± 0.034 | 0.442 ± 0.030 | 0.441 ± 0.021 | 0.465 ± 0.025 |
| | | 181 | 0.448 ± 0.040 | 0.430 ± 0.025 | 0.419 ± 0.025 | 0.450 ± 0.015 |
| | | 209 | 0.477 ± 0.004[n] | | | 0.461 ± 0.007[n] |
| | F | 90 | 0.485 ± 0.039 | 0.454 ± 0.014 | 0.489 ± 0.014 | 0.472 ± 0.023 |
| | | 181 | 0.479 ± 0.035 | 0.445 ± 0.033 | 0.445 ± 0.043 | 0.476 ± 0.040 |
| | | 209 | 0.485 ± 0.037[n] | | | 0.476 ± 0.011[n] |
| **MCV (fL)** | M | 90 | 68.3 ± 1.8 | 69.7 ± 2.5 | 69.0 ± 2.7 | 68.2 ± 3.3 |
| | | 181 | 69.8 ± 2.4 | 68.7 ± 2.4 | 69.7 ± 2.5 | 69.7 ± 1.9 |
| | | 209 | 71.0 ± 0.4[n] | | | 68.5 ± 2.0[n] |
| | F | 90 | 67.5 ± 2.8 | 68.7 ± 2.9 | 69.7 ± 2.6 | 70.0 ± 1.9 |
| | | 181 | 71.3 ± 3.3 | 70.3 ± 2.0 | 69.3 ± 2.4 | 70.3 ± 1.8 |
| | | 209 | 71.3 ± 1.2[n] | | | 68.3 ± 0.7[n] |
| **MCH (pg)** | M | 90 | 22.2 ± 1.5 | 21.9 ± 0.8 | 21.4 ± 1.1 | 22.2 ± 2.0 |
| | | 181 | 23.5 ± 1.8 | 22.4 ± 0.7 | 22.6 ± 0.8 | 22.8 ± 0.8 |
| | | 209 | 24.2 ± 1.5[n] | | | 22.7 ± 0.7[n] |
| | F | 90 | 21.0 ± 1.2 | 21.6 ± 1.1 | 22.0 ± 0.9 | 22.7 ± 1.5 |
| | | 181 | 23.7 ± 1.4 | 23.6 ± 1.4 | 24.1 ± 0.9 | 23.3 ± 0.7 |
| | | 209 | 23.8 ± 0.2[n] | | | 22.6 ± 0.5[n] |
| **MCHC (g/L)** | M | 90 | 324 ± 22 | 313 ± 7 | 311 ± 4 | 325 ± 22 |
| | | 181 | 337 ± 21 | 326 ± 1 | 324 ± 2[*] | 327 ± 3 |
| | | 209 | 341 ± 19[n] | | | 332 ± 1[n] |
| | F | 90 | 312 ± 24 | 314 ± 3 | 316 ± 6 | 324 ± 20 |
| | | 181 | 333 ± 16 | 335 ± 11 | 348 ± 20 | 331 ± 4 |
| | | 209 | 334 ± 2[n] | | | 330 ± 4[n] |

| **Parameters** | **Sex** | **Days** | **G1/G1R<br>0 mg/kg/day** | **G2<br>10 mg/kg/day** | **G3<br>30 mg/kg/day** | **G4/G4R100<br>mg/kg/day** |
|---|---|---|---|---|---|---|
| **Retic A ($10^{12}$/L)** | M | 90 | 0.068 ± 0.037 | 0.054 ± 0.027 | 0.065 ± 0.013 | 0.062 ± 0.020 |
| | | 181 | 0.078 ± 0.032 | 0.049 ± 0.023 | 0.063 ± 0.020 | 0.062 ± 0.025 |
| | | 209 | 0.100 ± 0.019[n] | | | 0.047 ± 0.020[n] |
| | F | 90 | 0.119 ± 0.036 | 0.065 ± 0.033 | 0.088 ± 0.022 | 0.072 ± 0.034 |
| | | 181 | 0.083 ± 0.023 | 0.057 ± 0.024 | 0.075 ± 0.025 | 0.061 ± 0.016 |
| | | 209 | 0.066 ± 0.044[n] | | | 0.090 ± 0.022[n] |
| **Retic (%)** | M | 90 | 1.02 ± 0.59 | 0.84 ± 0.39 | 1.02 ± 0.24 | 0.90 ± 0.25 |
| | | 181 | 1.21 ± 0.45 | 0.77 ± 0.33 | 1.04 ± 0.32 | 0.95 ± 0.39 |
| | | 209 | 1.48 ± 0.26[n] | | | 0.69 ± 0.27[n] |
| | F | 90 | 1.66 ± 0.50 | 0.98 ± 0.48 | 1.25 ± 0.31 | 1.07 ± 0.50 |
| | | 181 | 1.24 ± 0.35 | 0.89 ± 0.29 | 1.17 ± 0.36 | 0.91 ± 0.28 |
| | | 209 | 0.95 ± 0.56[n] | | | 1.29 ± 0.30[n] |
| **RDW (%)** | M | 90 | 14.2 ± 1.0 | 13.3 ± 0.7 | 14.6 ± 0.6 | 14.3 ± 1.4 |
| | | 181 | 12.7 ± 0.4 | 12.4 ± 0.5 | 12.7 ± 0.3 | 12.7 ± 0.5 |
| | | 209 | 13.3 ± 0.2[n] | | | 13.0 ± 0.8[n] |
| | F | 90 | 16.4 ± 0.6 | 15.6 ± 1.5 | 14.8 ± 1.0* | 13.6 ± 0.5* |
| | | 181 | 13.2 ± 0.5 | 13.3 ± 0.2 | 13.3 ± 0.9 | 12.6 ± 0.3 |
| | | 209 | 13.0 ± 0.1[n] | | | 13.3 ± 0.6[n] |
| **HDW (g/L)** | M | 90 | 15.6 ± 1.2 | 15.6 ± 1.7 | 16.0 ± 0.8 | 16.5 ± 2.0 |
| | | 181 | 15.5 ± 0.8 | 14.9 ± 0.6 | 15.6 ± 0.7 | 15.4 ± 0.6 |
| | | 209 | 15.6 ± 0.5[n] | | | 15.3 ± 1.0[n] |
| | F | 90 | 19.6 ± 3.5 | 15.0 ± 1.1* | 16.9 ± 1.4 | 15.6 ± 0.8* |
| | | 181 | 15.5 ± 0.7 | 15.5 ± 0.5 | 17.0 ± 2.5 | 14.5 ± 0.3* |
| | | 209 | 14.7 ± 0.8[n] | | | 15.9 ± 0.6[n] |
| **Hyper (%)** | M | 90 | 0.0 ± 0.0 | 0.0 ± 0.0 | 0.0 ± 0.0 | 0.0 ± 0.1 |
| | | 181 | 0.0 ± 0.0 | 0.0 ± 0.0 | 0.0 ± 0.0 | 0.0 ± 0.0 |
| | | 209 | 0.0 ± 0.0[n] | | | 0.0 ± 0.0[n] |
| | F | 90 | 0.1 ± 0.1 | 0.0 ± 0.1 | 0.0 ± 0.0 | 0.0 ± 0.0 |
| | | 181 | 0.0 ± 0.0 | 0.0 ± 0.0[n] | 0.0 ± 0.0[n] | 0.0 ± 0.0[n] |
| | | 209 | 0.0 ± 0.0[n] | | | 0.0 ± 0.0[n] |
| **Hypo (%)** | M | 90 | 2.5 ± 1.5 | 4.1 ± 3.8 | 3.2 ± 0.8 | 2.9 ± 2.1 |
| | | 181 | 1.7 ± 0.7 | 1.2 ± 0.5 | 1.9 ± 0.3 | 1.4 ± 0.3 |
| | | 209 | 1.5 ± 0.1[n] | | | 0.8 ± 0.4[n] |
| | F | 90 | 5.7 ± 4.0 | 2.2 ± 1.1 | 4.0 ± 1.7 | 2.7 ± 1.2 |
| | | 181 | 1.9 ± 0.7 | 1.2 ± 0.2 | 1.7 ± 0.9 | 0.9 ± 0.4 |
| | | 209 | 0.8 ± 0.4[n] | | | 1.3 ± 0.2[n] |
| **Macro (%)** | M | 90 | 1.7 ± 0.7 | 2.0 ± 1.3 | 2.4 ± 1.5 | 1.7 ± 0.7 |
| | | 181 | 3.4 ± 4.4 | 1.2 ± 0.7 | 1.6 ± 1.0 | 1.6 ± 0.5 |
| | | 209 | 2.6 ± 0.1[n] | | | 1.3 ± 0.1[n] |
| | F | 90 | 2.7 ± 1.5 | 2.3 ± 0.9 | 2.6 ± 0.9 | 2.2 ± 0.8 |
| | | 181 | 5.5 ± 3.8 | 2.3 ± 1.1 | 1.8 ± 0.6 | 1.9 ± 0.8 |
| | | 209 | 2.5 ± 0.4[n] | | | 1.5 ± 0.6[n] |

| **Parameters** | **Sex** | **Days** | **G1/G1R<br>0 mg/kg/day** | **G2<br>10 mg/kg/day** | **G3<br>30 mg/kg/day** | **G4/G4R100<br>mg/kg/day** |
|---|---|---|---|---|---|---|
| **Micro (%)** | M | 90 | 0.8 ± 0.7 | 0.4 ± 0.2 | 0.7 ± 0.4 | 1.2 ± 1.6 |
| | | 181 | 0.2 ± 0.1 | 0.3 ± 0.1 | 0.3 ± 0.2 | 0.3 ± 0.3 |
| | | 209 | 0.2 ± 0.1[n] | | | 0.3 ± 0.1[n] |
| | F | 90 | 1.7 ± 1.0 | 1.7 ± 1.4 | 0.9 ± 0.9 | 0.4 ± 0.2[*] |
| | | 181 | 0.2 ± 0.3 | 0.3 ± 0.2 | 0.5 ± 0.5 | 0.2 ± 0.1 |
| | | 209 | 0.2 ± 0.0[n] | | | 0.3 ± 0.1[n] |
| **RBC Fragments ($10^{12}$/L)** | M | 90 | 0.02 ± 0.01 | 0.02 ± 0.00 | 0.03 ± 0.01 | 0.03 ± 0.01 |
| | | 181 | 0.02 ± 0.01 | 0.02 ± 0.01 | 0.02 ± 0.00 | 0.02 ± 0.01 |
| | | 209 | 0.03 ± 0.01[n] | | | 0.03 ± 0.01[n] |
| | F | 90 | 0.03 ± 0.01 | 0.03 ± 0.01 | 0.03 ± 0.01 | 0.02 ± 0.01 |
| | | 181 | 0.03 ± 0.01 | 0.03 ± 0.01 | 0.03 ± 0.01 | 0.02 ± 0.01 |
| | | 209 | 0.03 ± 0.00[n] | | | 0.03 ± 0.01[n] |
| **RBC Ghosts ($10^{12}$/L)** | M | 90 | 0.02 ± 0.01 | 0.02 ± 0.00 | 0.02 ± 0.01 | 0.02 ± 0.01 |
| | | 181 | 0.02 ± 0.01 | 0.01 ± 0.01 | 0.01 ± 0.01 | 0.02 ± 0.01 |
| | | 209 | 0.02 ± 0.01[n] | | | 0.01 ± 0.01[n] |
| | F | 90 | 0.02 ± 0.01 | 0.02 ± 0.01 | 0.02 ± 0.01 | 0.02 ± 0.01 |
| | | 181 | 0.03 ± 0.02 | 0.02 ± 0.01 | 0.02 ± 0.01 | 0.01 ± 0.00 |
| | | 209 | 0.02 ± 0.01[n] | | | 0.01 ± 0.01[n] |
| **PLT ($10^{9}$/L)** | M | 90 | 400 ± 50 | 357 ± 15 | 432 ± 52 | 446 ± 50 |
| | | 181 | 346 ± 86 | 317 ± 45 | 397 ± 14 | 394 ± 108 |
| | | 209 | 466 ± 89[n] | | | 449 ± 91[n] |
| | F | 90 | 519 ± 95 | 416 ± 18 | 448 ± 32 | 420 ± 127 |
| | | 181 | 460 ± 134 | 429 ± 31 | 414 ± 26 | 369 ± 56 |
| | | 209 | 511 ± 67[n] | | | 380 ± 89[n] |
| **MPV (fL)** | M | 90 | 9.1 ± 0.7 | 9.1 ± 0.8 | 9.1 ± 0.6 | 9.2 ± 0.8 |
| | | 181 | 9.3 ± 0.7 | 9.5 ± 1.0 | 9.0 ± 0.8 | 9.2 ± 1.1 |
| | | 209 | 9.7 ± 0.0[n] | | | 10.1 ± 0.6[n] |
| | F | 90 | 9.0 ± 0.7 | 8.9 ± 0.8 | 8.9 ± 0.5 | 10.0 ± 0.6 |
| | | 181 | 9.6 ± 1.0 | 9.4 ± 1.2 | 9.1 ± 0.8 | 9.8 ± 0.7 |
| | | 209 | 9.8 ± 1.3[n] | | | 10.5 ± 1.1[n] |
| **WBC ($10^{9}$/L)** | M | 90 | 9.42 ± 2.72 | 8.34 ± 3.23 | 11.34 ± 2.56 | 10.89 ± 2.03 |
| | | 181 | 9.90 ± 3.03 | 8.73 ± 3.66 | 10.69 ± 2.18 | 10.56 ± 2.34 |
| | | 209 | 11.88 ± 2.92[n] | | | 9.84 ± 2.50[n] |
| | F | 90 | 11.89 ± 1.47 | 8.82 ± 1.04[*] | 10.15 ± 1.20 | 10.13 ± 0.90 |
| | | 181 | 12.90 ± 2.62 | 9.52 ± 1.59 | 11.49 ± 2.18 | 11.30 ± 3.76 |
| | | 209 | 10.57 ± 0.45[n] | | | 9.80 ± 1.55[n] |
| **Neut A ($10^{9}$/L)** | M | 90 | 4.70 ± 1.39 | 4.54 ± 2.04 | 6.45 ± 1.49 | 5.69 ± 1.72 |
| | | 181 | 5.52 ± 1.76 | 5.15 ± 2.31 | 6.52 ± 2.22 | 5.92 ± 1.22 |
| | | 209 | 6.53 ± 2.41[n] | | | 5.72 ± 1.41[n] |
| | F | 90 | 6.53 ± 1.35 | 4.62 ± 0.78[*] | 5.32 ± 1.10 | 4.77 ± 0.81[*] |
| | | 181 | 7.81 ± 1.97 | 5.19 ± 1.13 | 6.74 ± 1.38 | 7.14 ± 3.57 |
| | | 209 | 5.65 ± 0.40[n] | | | 5.64 ± 1.78[n] |

| **Parameters** | **Sex** | **Days** | **G1/G1R<br>0 mg/kg/day** | **G2<br>10 mg/kg/day** | **G3<br>30 mg/kg/day** | **G4/G4R100<br>mg/kg/day** |
|---|---|---|---|---|---|---|
| **Lymp A ($10^9$/L)** | M | 90 | 3.67 ± 1.26 | 2.83 ± 0.95 | 3.56 ± 0.84 | 4.08 ± 0.95 |
| | | 181 | 3.26 ± 1.07 | 2.57 ± 0.91 | 2.90 ± 0.61 | 3.47 ± 1.06 |
| | | 209 | 3.88 ± 0.76[n] | | | 3.12 ± 0.76[n] |
| | F | 90 | 4.03 ± 0.59 | 3.40 ± 0.58 | 3.52 ± 1.03 | 4.31 ± 0.76 |
| | | 181 | 3.80 ± 0.42 | 3.34 ± 0.40 | 3.48 ± 1.11 | 3.02 ± 0.30 |
| | | 209 | 3.78 ± 0.30[n] | | | 3.11 ± 0.34[n] |
| **Mono A ($10^9$/L)** | M | 90 | 0.67 ± 0.22 | 0.56 ± 0.12 | 0.77 ± 0.16 | 0.55 ± 0.12 |
| | | 181 | 0.69 ± 0.22 | 0.58 ± 0.19 | 0.72 ± 0.22 | 0.59 ± 0.22 |
| | | 209 | 0.67 ± 0.13[n] | | | 0.57 ± 0.03[n] |
| | F | 90 | 0.77 ± 0.24 | 0.60 ± 0.10 | 0.65 ± 0.10 | 0.61 ± 0.09 |
| | | 181 | 0.80 ± 0.23 | 0.66 ± 0.13 | 0.63 ± 0.12 | 0.66 ± 0.17 |
| | | 209 | 0.46 ± 0.06[n] | | | 0.60 ± 0.01[n] |
| **Baso A ($10^9$/L)** | M | 90 | 0.02 ± 0.01 | 0.02 ± 0.01 | 0.02 ± 0.01 | 0.03 ± 0.01 |
| | | 181 | 0.01 ± 0.01 | 0.02 ± 0.01 | 0.02 ± 0.01 | 0.02 ± 0.01 |
| | | 209 | 0.04 ± 0.00[n] | | | 0.04 ± 0.01[n] |
| | F | 90 | 0.03 ± 0.01 | 0.01 ± 0.01* | 0.03 ± 0.01 | 0.02 ± 0.01* |
| | | 181 | 0.02 ± 0.01 | 0.02 ± 0.01 | 0.02 ± 0.03 | 0.02 ± 0.01 |
| | | 209 | 0.04 ± 0.02[n] | | | 0.03 ± 0.01[n] |
| **Eosi A ($10^9$/L)** | M | 90 | 0.32 ± 0.22 | 0.35 ± 0.18 | 0.47 ± 0.10 | 0.47 ± 0.39 |
| | | 181 | 0.34 ± 0.20 | 0.32 ± 0.25 | 0.43 ± 0.10 | 0.48 ± 0.32 |
| | | 209 | 0.70 ± 0.38[n] | | | 0.34 ± 0.27[n] |
| | F | 90 | 0.44 ± 0.20 | 0.15 ± 0.05* | 0.60 ± 0.27 | 0.38 ± 0.11 |
| | | 181 | 0.38 ± 0.21 | 0.24 ± 0.19 | 0.55 ± 0.28 | 0.37 ± 0.11 |
| | | 209 | 0.60 ± 0.37[n] | | | 0.38 ± 0.06[n] |
| **Prothrombin Time (seconds)** | M | 90 | 8.2 ± 0.3 | 7.8 ± 0.3 | 8.4 ± 0.3 | 8.5 ± 0.6 |
| | | 181 | 9.3 ± 1.4 | 9.1 ± 0.5 | 9.3 ± 0.5 | 8.4 ± 0.4 |
| | | 209 | 8.5 ± 0.0[n] | | | 8.0 ± 0.1[n] |
| | F | 90 | 8.5 ± 1.1 | 7.9 ± 0.2 | 7.7 ± 0.4 | 8.7 ± 0.5 |
| | | 181 | 9.3 ± 0.8 | 9.2 ± 0.6 | 8.3 ± 0.8 | 8.1 ± 0.3* |
| | | 209 | 9.2 ± 1.5[n] | | | 8.7 ± 0.7[n] |
| **APTT (seconds)** | M | 90 | 17.0 ± 1.4 | 18.3 ± 1.8 | 18.1 ± 1.1 | 17.7 ± 1.9 |
| | | 181 | 18.3 ± 0.9 | 16.4 ± 0.3 | 19.4 ± 1.4 | 16.7 ± 1.7 |
| | | 209 | 17.8 ± 0.0[n] | | | 18.8 ± 0.1[n] |
| | F | 90 | 16.8 ± 2.0 | 19.0 ± 2.6 | 18.2 ± 2.0 | 16.0 ± 1.2 |
| | | 181 | 18.8 ± 0.6 | 18.3 ± 0.8 | 17.7 ± 0.8 | 17.7 ± 1.5 |
| | | 209 | 16.9 ± 0.1[n] | | | 17.7 ± 0.1[n] |

Values are mean ± SD. For each sex, n = 6, 4, 4 and 6 for G1/G1R, G2, G3 and G4/G4R on days 90 and 181, respectively. On day 209, n = 2 for G1R and G4R; G2 and G3 were not assessed (dashes). Units are given in the Parameter column. *$p < 0.05$ versus the vehicle control group. No statistical analysis was performed on the recovery groups because of the limited number of animals.

[n]Inappropriate for statistics.

Day −5 pretreatment values are omitted.

**Abbreviations:** RBC, red blood cell count; HGB, haemoglobin; HCT, haematocrit; MCV, mean corpuscular volume; MCH, mean corpuscular haemoglobin; MCHC, mean corpuscular haemoglobin concentration; Retic, reticulocytes (A, absolute count); RDW, red cell distribution width; HDW, haemoglobin distribution width; Hyper/Hypo, hyperchromic/hypochromic red cells; Macro/Micro, macrocytic/microcytic red cells; PLT, platelets; MPV, mean platelet volume; WBC, white blood cells; Neut/Lymp/Mono/Baso/Eosi A, absolute neutrophil/lymphocyte/monocyte/basophil/eosinophil counts; PT, prothrombin time; APTT, activated partial thromboplastin time. G1/G1R, 0 mg/kg/day; G2, 10; G3, 30; G4/G4R, 100.

**Table S11**. Summary of Clinical Chemistry Parameters in Beagle dogs

| Parameters | Sex | Days | G1/G1R<br>0 mg/kg/day | G2<br>10 mg/kg/day | G3<br>30 mg/kg/day | G4/G4R<br>100 mg/kg/day |
|---|---|---|---|---|---|---|
| **Glu (mmol/L)** | M | 90 | 6.49 ± 0.33 | 6.46 ± 0.18 | 6.52 ± 0.46 | 6.61 ± 0.40 |
| | | 181 | 5.51 ± 0.26 | 5.43 ± 0.12 | 5.71 ± 0.20 | 5.94 ± 0.18[*] |
| | | 209 | 6.43 ± 0.17[n] | | | 5.96 ± 0.42[n] |
| | F | 90 | 6.13 ± 0.38 | 6.57 ± 0.79 | 7.10 ± 0.67 | 6.52 ± 0.33 |
| | | 181 | 5.24 ± 0.51 | 5.63 ± 0.62 | 5.96 ± 0.69 | 5.83 ± 0.49 |
| | | 209 | 6.01 ± 0.21[n] | | | 6.51 ± 0.66[n] |
| **BUN (mmol/L)** | M | 90 | 4.47 ± 0.50 | 4.88 ± 1.14 | 4.33 ± 0.45 | 5.05 ± 1.17 |
| | | 181 | 4.30 ± 0.92 | 4.48 ± 1.07 | 3.49 ± 0.55 | 3.93 ± 0.77 |
| | | 209 | 3.59 ± 0.80[n] | | | 4.16 ± 0.08[n] |
| | F | 90 | 4.77 ± 1.28 | 4.49 ± 1.86 | 4.98 ± 1.11 | 5.07 ± 1.20 |
| | | 181 | 3.74 ± 0.75 | 3.65 ± 0.85 | 4.88 ± 1.44 | 3.64 ± 0.93 |
| | | 209 | 4.96 ± 1.31[n] | | | 4.05 ± 1.45[n] |
| **Creat (μmol/L)** | M | 90 | 61 ± 8 | 61 ± 7 | 54 ± 5 | 60 ± 7 |
| | | 181 | 53 ± 5 | 52 ± 2 | 46 ± 2 | 54 ± 7 |
| | | 209 | 68 ± 7[n] | | | 67 ± 9[n] |
| | F | 90 | 49 ± 9 | 49 ± 6 | 57 ± 12 | 56 ± 8 |
| | | 181 | 46 ± 11 | 44 ± 3 | 55 ± 7 | 51 ± 9 |
| | | 209 | 67 ± 12[n] | | | 61 ± 13[n] |
| **AST (U/L)** | M | 90 | 35 ± 7 | 33 ± 3 | 35 ± 3 | 36 ± 6 |
| | | 181 | 33 ± 4 | 36 ± 2 | 33 ± 8 | 29 ± 4 |
| | | 209 | 34 ± 4[n] | | | 30 ± 3[n] |
| | F | 90 | 34 ± 8 | 29 ± 3 | 34 ± 6 | 32 ± 7 |
| | | 181 | 33 ± 4 | 33 ± 5 | 37 ± 5 | 29 ± 5 |
| | | 209 | 29 ± 4[n] | | | 36 ± 5[n] |
| **ALT (U/L)** | M | 90 | 44 ± 12 | 42 ± 9 | 32 ± 4 | 37 ± 6 |
| | | 181 | 39 ± 8 | 43 ± 7 | 78 ± 100 | 35 ± 4 |
| | | 209 | 47 ± 6[n] | | | 33 ± 4[n] |
| | F | 90 | 45 ± 33 | 37 ± 9 | 38 ± 9 | 39 ± 4 |
| | | 181 | 47 ± 16 | 33 ± 4 | 40 ± 7 | 38 ± 7 |
| | | 209 | 30 ± 6[n] | | | 48 ± 12[n] |
| **GGT (U/L)** | M | 90 | 2 ± 1 | 3 ± 1 | 2 ± 1 | 2 ± 1 |
| | | 181 | 3 ± 1 | 4 ± 1 | 3 ± 1 | 3 ± 1 |
| | | 209 | 4 ± 1[n] | | | 3 ± 0[n] |
| | F | 90 | 1 ± 1 | 2 ± 1 | 1 ± 1 | 1 ± 1 |
| | | 181 | 3 ± 1 | 3 ± 1 | 3 ± 0 | 3 ± 1 |
| | | 209 | 2 ± 0[n] | | | 3 ± 1[n] |

| **Parameters** | **Sex** | **Days** | **G1/G1R<br>0 mg/kg/day** | **G2<br>10 mg/kg/day** | **G3<br>30 mg/kg/day** | **G4/G4R<br>100 mg/kg/day** |
|---|---|---|---|---|---|---|
| **ALP (U/L)** | M | 90 | 126 ± 10 | 198 ± 52 | 149 ± 111 | 130 ± 31 |
| | | 181 | 138 ± 36 | 155 ± 35 | 114 ± 98 | 107 ± 30 |
| | | 209 | 119 ± 24[n] | | | 133 ± 40[n] |
| | F | 90 | 124 ± 23 | 147 ± 30 | 164 ± 77 | 153 ± 26 |
| | | 181 | 98 ± 32 | 143 ± 34 | 148 ± 70 | 166 ± 36 |
| | | 209 | 112 ± 4[n] | | | 203 ± 8[n] |
| **LDH (U/L)** | M | 90 | 222 ± 90 | 159 ± 75 | 224 ± 62 | 188 ± 50 |
| | | 181 | 180 ± 68 | 181 ± 51 | 172 ± 29 | 138 ± 37 |
| | | 209 | 192 ± 21[n] | | | 104 ± 3[n] |
| | F | 90 | 177 ± 41 | 145 ± 36 | 174 ± 30 | 148 ± 27 |
| | | 181 | 132 ± 29 | 192 ± 22 | 208 ± 60[*] | 145 ± 39 |
| | | 209 | 109 ± 8[n] | | | 111 ± 38[n] |
| **T.Bil (µmol/L)** | M | 90 | 2.77 ± 0.44 | 2.98 ± 0.33 | 2.56 ± 0.12 | 3.23 ± 0.31 |
| | | 181 | 2.47 ± 0.79 | 2.92 ± 0.51 | 2.47 ± 0.46 | 3.08 ± 0.29 |
| | | 209 | 2.70 ± 0.10[n] | | | 3.29 ± 0.06[n] |
| | F | 90 | 2.82 ± 0.26 | 3.46 ± 0.76 | 2.45 ± 0.58 | 2.62 ± 0.64 |
| | | 181 | 2.60 ± 0.36 | 2.96 ± 0.47 | 2.49 ± 0.19 | 2.86 ± 0.32 |
| | | 209 | 3.14 ± 0.26[n] | | | 3.76 ± 0.43[n] |
| **T.Chol (mmol/L)** | M | 90 | 5.92 ± 0.75 | 7.81 ± 1.26[*] | 5.32 ± 0.19 | 6.37 ± 0.58 |
| | | 181 | 7.61 ± 1.79 | 8.00 ± 1.28 | 5.90 ± 0.43 | 6.59 ± 0.67 |
| | | 209 | 5.51 ± 0.01[n] | | | 6.78 ± 1.24[n] |
| | F | 90 | 5.75 ± 1.30 | 6.24 ± 1.07 | 5.11 ± 0.61 | 5.49 ± 0.44 |
| | | 181 | 5.58 ± 0.34 | 6.87 ± 1.21[*] | 5.11 ± 0.43 | 6.03 ± 0.43 |
| | | 209 | 6.12 ± 1.85[n] | | | 6.48 ± 0.23[n] |
| **Trig (mmol/L)** | M | 90 | 0.41 ± 0.10 | 0.54 ± 0.04 | 0.42 ± 0.05 | 0.34 ± 0.10 |
| | | 181 | 0.51 ± 0.06 | 0.55 ± 0.02 | 0.38 ± 0.07[*] | 0.48 ± 0.05 |
| | | 209 | 0.39 ± 0.03[n] | | | 0.42 ± 0.10[n] |
| | F | 90 | 0.53 ± 0.23 | 0.46 ± 0.12 | 0.47 ± 0.08 | 0.41 ± 0.08 |
| | | 181 | 0.55 ± 0.10 | 0.78 ± 0.43 | 0.50 ± 0.07 | 0.52 ± 0.05 |
| | | 209 | 0.41 ± 0.07[n] | | | 0.50 ± 0.16[n] |
| **T.Pro (g/L)** | M | 90 | 59.8 ± 1.1 | 59.8 ± 3.5 | 56.2 ± 2.2 | 60.9 ± 2.4 |
| | | 181 | 58.1 ± 2.9 | 57.9 ± 3.6 | 54.0 ± 2.6 | 57.3 ± 2.6 |
| | | 209 | 60.3 ± 0.2[n] | | | 60.4 ± 1.4[n] |
| | F | 90 | 55.3 ± 3.8 | 60.4 ± 2.6[*] | 58.7 ± 0.9 | 60.3 ± 2.3[*] |
| | | 181 | 56.2 ± 3.2 | 61.4 ± 1.4[*] | 55.4 ± 1.4 | 58.2 ± 1.3 |
| | | 209 | 61.2 ± 2.4[n] | | | 63.9 ± 0.3[n] |
| **ALB (g/L)** | M | 90 | 30.0 ± 0.8 | 29.2 ± 1.7 | 27.2 ± 1.1 | 29.2 ± 2.0 |
| | | 181 | 28.5 ± 2.0 | 27.6 ± 1.6 | 25.5 ± 0.9 | 27.2 ± 1.6 |
| | | 209 | 30.2 ± 0.4[n] | | | 28.9 ± 0.1[n] |
| | F | 90 | 27.2 ± 3.2 | 30.9 ± 0.9[*] | 30.3 ± 1.0 | 30.7 ± 1.5[*] |
| | | 181 | 27.5 ± 1.9 | 30.3 ± 1.6 | 28.4 ± 1.0 | 29.5 ± 1.6 |
| | | 209 | 31.4 ± 1.2[n] | | | 32.3 ± 2.9[n] |

| **Parameters** | **Sex** | **Days** | **G1/G1R<br>0 mg/kg/day** | **G2<br>10 mg/kg/day** | **G3<br>30 mg/kg/day** | **G4/G4R<br>100 mg/kg/day** |
|---|---|---|---|---|---|---|
| **GLOB (g/L)** | M | 90 | 29.8 ± 0.7 | 30.7 ± 1.9 | 29.0 ± 2.6 | 31.7 ± 1.2 |
| | | 181 | 29.6 ± 2.4 | 30.4 ± 2.5 | 28.5 ± 2.2 | 30.1 ± 1.4 |
| | | 209 | 30.1 ± 0.2[n] | | | 31.6 ± 1.3[n] |
| | F | 90 | 28.1 ± 2.5 | 29.5 ± 2.6 | 28.5 ± 1.0 | 29.6 ± 2.2 |
| | | 181 | 28.7 ± 3.4 | 31.1 ± 1.9 | 27.1 ± 1.0 | 28.8 ± 2.0 |
| | | 209 | 29.9 ± 3.6[n] | | | 31.7 ± 3.2[n] |
| **A/G (ratio)** | M | 90 | 1.01 ± 0.03 | 0.95 ± 0.02 | 0.94 ± 0.12 | 0.92 ± 0.07 |
| | | 181 | 0.97 ± 0.11 | 0.91 ± 0.07 | 0.90 ± 0.07 | 0.90 ± 0.05 |
| | | 209 | 1.01 ± 0.02[n] | | | 0.92 ± 0.04[n] |
| | F | 90 | 0.97 ± 0.15 | 1.05 ± 0.09 | 1.06 ± 0.07 | 1.04 ± 0.09 |
| | | 181 | 0.97 ± 0.16 | 0.98 ± 0.10 | 1.05 ± 0.06 | 1.03 ± 0.12 |
| | | 209 | 1.06 ± 0.17[n] | | | 1.03 ± 0.20[n] |
| **Pi (mmol/L)** | M | 90 | 2.10 ± 0.14 | 2.01 ± 0.26 | 1.89 ± 0.31 | 2.09 ± 0.28 |
| | | 181 | 1.54 ± 0.07 | 1.48 ± 0.04 | 1.52 ± 0.16 | 1.57 ± 0.19 |
| | | 209 | 1.30 ± 0.03[n] | | | 1.30 ± 0.04[n] |
| | F | 90 | 2.16 ± 0.30 | 2.04 ± 0.19 | 2.33 ± 0.22 | 2.09 ± 0.24 |
| | | 181 | 1.49 ± 0.15 | 1.46 ± 0.10 | 1.53 ± 0.12 | 1.44 ± 0.19 |
| | | 209 | 1.59 ± 0.13[n] | | | 1.16 ± 0.14[n] |
| **Ca (mmol/L)** | M | 90 | 2.71 ± 0.10 | 2.70 ± 0.08 | 2.68 ± 0.03 | 2.78 ± 0.06 |
| | | 181 | 2.55 ± 0.08 | 2.53 ± 0.09 | 2.48 ± 0.08 | 2.57 ± 0.08 |
| | | 209 | 2.59 ± 0.05[n] | | | 2.66 ± 0.04[n] |
| | F | 90 | 2.66 ± 0.10 | 2.74 ± 0.05 | 2.74 ± 0.05 | 2.73 ± 0.07 |
| | | 181 | 2.54 ± 0.04 | 2.63 ± 0.04[*] | 2.53 ± 0.05 | 2.55 ± 0.04 |
| | | 209 | 2.66 ± 0.02[n] | | | 2.66 ± 0.00[n] |
| **Na (mEq/L)** | M | 90 | 145.5 ± 0.7 | 146.5 ± 0.4 | 146.4 ± 1.3 | 146.2 ± 1.6 |
| | | 181 | 147.1 ± 1.6 | 147.2 ± 1.7 | 147.4 ± 1.1 | 147.7 ± 0.2 |
| | | 209 | 144.6 ± 0.8[n] | | | 145.3 ± 0.4[n] |
| | F | 90 | 145.5 ± 1.1 | 145.6 ± 0.3 | 145.5 ± 0.8 | 145.9 ± 0.5 |
| | | 181 | 146.1 ± 1.0 | 146.7 ± 1.1 | 146.8 ± 1.2 | 147.0 ± 1.0 |
| | | 209 | 145.8 ± 0.2[n] | | | 144.6 ± 0.6[n] |
| **K (mEq/L)** | M | 90 | 4.08 ± 0.18 | 4.10 ± 0.08 | 4.08 ± 0.12 | 4.06 ± 0.18 |
| | | 181 | 3.92 ± 0.25 | 3.88 ± 0.15 | 4.19 ± 0.18 | 3.94 ± 0.08 |
| | | 209 | 4.10 ± 0.02[n] | | | 4.42 ± 0.06[n] |
| | F | 90 | 4.11 ± 0.15 | 4.04 ± 0.34 | 3.93 ± 0.36 | 4.07 ± 0.09 |
| | | 181 | 4.21 ± 0.27 | 3.91 ± 0.39 | 4.06 ± 0.20 | 3.95 ± 0.24 |
| | | 209 | 4.23 ± 0.08[n] | | | 3.64 ± 0.08[n] |
| **Cl (mEq/L)** | M | 90 | 112.4 ± 1.5 | 112.3 ± 0.4 | 112.5 ± 1.5 | 112.6 ± 2.1 |
| | | 181 | 108.8 ± 1.4 | 108.4 ± 1.5 | 109.3 ± 1.6 | 110.0 ± 1.6 |
| | | 209 | 112.5 ± 0.2[n] | | | 113.1 ± 0.8[n] |
| | F | 90 | 111.4 ± 1.3 | 111.3 ± 0.9 | 111.6 ± 1.2 | 111.3 ± 1.4 |
| | | 181 | 107.3 ± 1.7 | 106.9 ± 1.6 | 108.1 ± 1.4 | 108.1 ± 0.7 |
| | | 209 | 114.1 ± 0.8[n] | | | 112.0 ± 1.2[n] |

Values are mean ± SD. For each sex, n = 6, 4, 4 and 6 for G1/G1R, G2, G3 and G4/G4R on days 90 and 181, respectively. On day 209, n = 2 for G1R and G4R; G2 and G3 were not assessed (dashes). Units are given in the Parameter column. *$p < 0.05$ versus the vehicle control group.. No statistical analysis was performed on the recovery groups because of the limited number of animals. [n]Inappropriate for statistics. Day -5 pretreatment values are omitted.

**Abbreviations:** Glu, glucose; BUN, blood urea nitrogen; Creat, creatinine; AST, aspartate aminotransferase; ALT, alanine aminotransferase; GGT, gamma-glutamyl transferase; ALP, alkaline phosphatase; T.Bil, total bilirubin; T.Chol, total cholesterol; Trig, triglycerides; T.Pro, total protein; ALB, albumin; GLOB, globulin; A/G, albumin/globulin ratio; Pi, inorganic phosphorus; Ca, calcium; Na, sodium; K, potassium; Cl, chloride.

**Table S12**. Summary of Clinical Analysis of Urine in Beagle dogs

| Parameters | Sex | Days | G1/G1R<br>0 mg/kg/day | G2<br>10 mg/kg/day | G3<br>30 mg/kg/day | G4/G4R<br>100 mg/kg/day |
|---|---|---|---|---|---|---|
| **Volume (mL)** | M | 90 | 2.1 | 2.2 | 2.1 | 2.1 |
| | | 181 | 2.0 | 2.0 | 2.0 | 2.0 |
| | | 209 | 2.0 | | | 2.0 |
| | F | 90 | 2.1 | 2.1 | 2.1 | 2.1 |
| | | 182 | 2.0 | 2.0 | 2.0 | 2.0 |
| | | 209 | 2.0 | | | 2.0 |
| **Glucose (mmol/L)** | M | 90 | 0 | 0 | 0 | 0 |
| | | 181 | 0 | 0 | 0 | 0 |
| | | 209 | 0 | | | 0 |
| | F | 90 | 0 | 0 | 0 | 0 |
| | | 182 | 0 | 0 | 0 | 0 |
| | | 209 | 0 | | | 0 |
| **Bilirubin (μmol/L)** | M | 90 | 0 | 0 | 0 | 0 |
| | | 181 | 0 | 0 | 0 | 0 |
| | | 209 | 0 | | | 0 |
| | F | 90 | 0 | 0 | 0 | 0 |
| | | 182 | 0 | 0 | 0 | 0 |
| | | 209 | 0 | | | 0 |
| **Ketone Bodies (mmol/L)** | M | 90 | 0 | 0 | 0 | 0 |
| | | 181 | 0 | 0 | 0 | 0 |
| | | 209 | 0 | | | 0 |
| | F | 90 | 0 | 0 | 0 | 0 |
| | | 182 | 0 | 0 | 0 | 0 |
| | | 209 | 0 | | | 0 |
| **Specific gravity** | M | 90 | 1.028 | 1.020 | 1.023 | 1.017 |
| | | 181 | 1.025 | 1.028 | 1.024 | 1.024 |
| | | 209 | 1.020 | | | 1.023 |
| | F | 90 | 1.016 | 1.015 | 1.021 | 1.008 |
| | | 182 | 1.027 | 1.021 | 1.029 | 1.025 |
| | | 209 | 1.023 | | | 1.015 |

| **Parameters** | **Sex** | **Days** | **G1/G1R<br>0 mg/kg/day** | **G2<br>10 mg/kg/day** | **G3<br>30 mg/kg/day** | **G4/G4R<br>100 mg/kg/day** |
| --- | --- | --- | --- | --- | --- | --- |
| **pH** | M | 90 | 6.0 | 6.4 | 6.0 | 5.8 |
| | | 181 | 6.0 | 6.3 | 6.1 | 6.1 |
| | | 209 | 7.0 | | | 7 |
| | F | 90 | 6.3 | 6.3 | 6.0 | 6.1 |
| | | 182 | 5.7 | 7.3 | 5.8 | 6.7 |
| | | 209 | 6.3 | | | 8.5 |
| **Proteins (g/L)** | M | 90 | 0 | 2 | 1 | 0 |
| | | 181 | 0 | 2 | 0 | 0 |
| | | 209 | 0 | | | 0 |
| | F | 90 | 1 | 0 | 0 | 0 |
| | | 182 | 0 | 1 | 0 | 0 |
| | | 209 | 0 | | | 0 |
| **Urobilinogen (µmol/L)** | M | 90 | 0 | 0 | 0 | 0 |
| | | 181 | 0 | 0 | 0 | 0 |
| | | 209 | 0 | | | 0 |
| | F | 90 | 0 | 0 | 0 | 0 |
| | | 182 | 0 | 0 | 0 | 0 |
| | | 209 | 0 | | | 0 |
| **Nitrite** | M | 90 | 0 | 0 | 0 | 0 |
| | | 181 | 0 | 0 | 0 | 0 |
| | | 209 | 0 | | | 0 |
| | F | 90 | 0 | 0 | 0 | 0 |
| | | 182 | 0 | 0 | 0 | 0 |
| | | 209 | 0 | | | 0 |
| **Erythrocytes (Ery/µL)** | M | 90 | 0 | 0 | 0 | 0 |
| | | 181 | 0 | 0 | 0 | 0 |
| | | 209 | 0 | | | 0 |
| | F | 90 | 0 | 0 | 0 | 0 |
| | | 182 | 0 | 0 | 0 | 0 |
| | | 209 | 0 | | | 0 |
| **Leukocytes (Leu/µL)** | M | 90 | 2 | 4 | 2 | 4 |
| | | 181 | 0 | 0 | 0 | 0 |
| | | 209 | 0 | | | 0 |
| | F | 90 | 6 | 3 | 4 | 6 |
| | | 182 | 0 | 0 | 0 | 0 |
| | | 209 | 0 | | | 0 |

Volume, specific gravity and pH are mean values. Other parameters are incidences of findings, expressed as numbers of dogs. Urobilinogen values $\leq 3.2$ were considered normal and were not counted as positive findings. On day 90, n = 6, 4, 4 and 6 per sex in G1/G1R, G2, G3 and G4/G4R, respectively. On day 181, M, n = 3, 4, 4 and 4 in G1/G1R, G2, G3 and G4/G4R respectively. On day 182, F, n = 3, 4, 4 and 3 in G1/G1R, G2, G3 and G4/G4R, respectively. On day 209, n = 2 per sex in G1R and G4R. Day -5 pretreatment values are omitted.

**Table S13**. Body weight and Body weight gain in male (M) and female (F) Wistar rats.

| Parameter | Group (mg/kg/day) | Compared with group | Significant decrease/increase on days* | | | |
|---|---|---|---|---|---|---|
| | | | **M** | | **F** | |
| | | | **decrease** | **increase** | **decrease** | **increase** |
| **Body weights (days)** | G4R (100) | G1R (0) | | | | 50, 120, 127, 134 |
| **Body weight gain (weekly interval, days)** | G3 (50) | G1 (0) | | 71-78 | | |
| | G2 (25) and G4 (100) | G1 (0) | | 120-127 | | |
| | G2 (25) and G4 (100) | G1 (0) | 148-155 | | | |
| | G4R (100) | G1R (0) | 50-57, 113-120, 134-141, 141-148, 162-169 | | | |
| | G4R (100) | G1R (0) | | 176-180 | | |
| | G3 (50) | G1 (0) | | | 155-162 | |
| | G4 (100) | G1 (0) | | | 36-43, 162-169 | |
| | G4R (100) | G1R (0) | | | | 36-43 |
| | G4R (100) | G1R (0) | | | 187-194 | |

Group size: n = 20 per sex for G1-G4; n = 10 per sex for G1R-G4R. Doses in mg/kg/day (in parentheses). These few statistically significant changes observed in body weights and body weight gains were inconsistent (lower/higher) without dose-correlation and therefore considered to be incidental without toxicological significance. *$p < 0.05$ versus the vehicle control group.

**Table S14**. Food consumption (g/animal/day) of male (M) and female (F) Wistar rats treated orally with BAR502 for 180 days followed by a 28-day recovery period.

| | M | | | | | | F | | | | | |
| --- | --- | --- | --- | --- | --- | --- | --- | --- | --- | --- | --- | --- |
| | **Groups** | | | | | | **Groups** | | | | | |
| **Interval (days)** | **G1 (0)** | **G2 (25)** | **G3 (50)** | **G4 (100)** | **G1R (0)** | **G4R (100)** | **G1 (0)** | **G2 (25)** | **G3 (50)** | **G4 (100)** | **G1R (0)** | **G4R (100)** |
| 1 – 8 | 28.53 ± 1.79 | 30.21* ± 1.23 | 29.69 ± 1.31 | 31.20* ± 1.67 | 29.98 ± 1.44 | 31.06 ± 1.09 | 19.91 ± 1.43 | 20.30 ± 1.44 | 20.20 ± 1.20 | 20.74 ± 0.58 | 19.66 ± 1.11 | 20.85* ± 0.81 |
| 8 – 15 | 30.15 ± 0.91 | 30.96 ± 1.16 | 30.38 ± 1.37 | 31.89* ± 1.47 | 31.19 ± 1.70 | 31.67 ± 1.33 | 20.97 ± 1.57 | 20.39 ± 0.99 | 21.04 ± 0.97 | 21.47 ± 1.09 | 20.59 ± 0.34 | 21.77* ± 1.06 |
| 15 – 22 | 28.51 ± 0.58 | 29.36* ± 1.08 | 29.31* ± 0.96 | 29.50* ± 0.76 | 29.95 ± 1.68 | 29.41 ± 0.95 | 19.79 ± 0.95 | 19.79 ± 0.50 | 19.80 ± 0.74 | 20.41* ± 0.27 | 19.66 ± 0.67 | 20.50* ± 0.47 |
| 22 – 29 | 29.38 ± 1.24 | 30.48* ± 1.16 | 30.31* ± 0.91 | 30.99* ± 1.13 | 30.65 ± 0.51 | 30.92 ± 0.85 | 20.61 ± 1.01 | 21.34* ± 0.54 | 20.88 ± 0.83 | 21.05 ± 0.85 | 20.66 ± 0.69 | 21.12 ± 1.10 |
| 29 – 36 | 30.16 ± 1.51 | 30.90 ± 1.13 | 30.77 ± 1.36 | 31.85* ± 1.10 | 31.63 ± 0.57 | 31.80 ± 1.57 | 20.99 ± 1.54 | 21.83 ± 1.31 | 22.04* ± 1.15 | 22.14* ± 0.85 | 21.35 ± 1.53 | 22.42* ± 1.39 |
| 36 – 43 | 29.88 ± 1.22 | 30.47 ± 1.10 | 30.19 ± 1.31 | 31.32* ± 1.11 | 30.63 ± 1.54 | 31.84 ± 1.00 | 20.99 ± 1.17 | 21.37 ± 1.14 | 21.09 ± 0.92 | 21.58 ± 0.99 | 20.98 ± 1.47 | 22.15 ± 0.49 |
| 43 – 50 | 29.84 ± 1.24 | 30.63* ± 1.08 | 29.87 ± 1.19 | 31.34* ± 1.02 | 31.06 ± 1.56 | 30.92 ± 1.31 | 20.77 ± 1.16 | 21.02 ± 0.95 | 21.31 ± 1.02 | 21.54* ± 1.19 | 20.88 ± 1.79 | 21.55 ± 1.26 |
| 50 – 57 | 29.84 ± 1.03 | 30.24 ± 1.47 | 30.27 ± 0.79 | 30.43 ± 1.17 | 30.03 ± 1.34 | 30.36 ± 0.81 | 20.45 ± 1.20 | 20.81 ± 1.11 | 21.04 ± 1.35 | 21.34 ± 0.86 | 21.05 ± 1.13 | 21.35 ± 0.78 |
| 57 – 64 | 30.39 ± 1.11 | 31.48* ± 1.36 | 31.24* ± 1.54 | 31.36 ± 1.21 | 32.44 ± 1.39 | 31.48* ± 0.65 | 21.80 ± 0.95 | 21.68 ± 0.79 | 21.86 ± 0.87 | 22.42 ± 0.58 | 21.65 ± 0.97 | 22.37 ± 0.66 |
| 64 – 71 | 30.98 ± 1.10 | 31.06 ± 1.35 | 31.10 ± 1.55 | 31.15 ± 1.89 | 32.49 ± 0.49 | 31.96 ± 0.84 | 21.79 ± 1.51 | 21.05 ± 1.33 | 22.20 ± 1.60 | 21.72 ± 1.16 | 21.14 ± 1.21 | 22.53* ± 1.35 |
| 71 – 78 | 30.63 ± 1.57 | 31.01 ± 1.91 | 30.69 ± 2.35 | 30.26 ± 3.73 | 32.72 ± 1.15 | 31.14 ± 1.82 | 22.50 ± 1.53 | 22.45 ± 1.35 | 22.97 ± 1.84 | 21.83 ± 1.67 | 23.37 ± 2.85 | 23.80 ± 1.86 |
| 78 – 85 | 28.91 ± 0.97 | 29.82 ± 1.34 | 30.21* ± 1.01 | 30.08* ± 1.17 | 30.44 ± 1.04 | 30.84 ± 1.33 | 20.80 ± 1.41 | 20.77 ± 1.43 | 20.99 ± 1.19 | 20.39 ± 1.41 | 20.53 ± 2.23 | 21.67 ± 1.31 |
| 85 – 90 | 29.32 ± 1.32 | 29.79 ± 1.00 | 30.00 ± 0.81 | 30.26 ± 1.17 | 30.49 ± 0.91 | 30.27 ± 0.77 | | | | | | |
| 85 – 91 | | | | | | | 21.04 ± 1.61 | 20.22 ± 1.63 | 20.69 ± 0.96 | 20.62 ± 0.91 | 20.37 ± 0.81 | 21.46* ± 0.78 |
| 90 – 99 | 27.85 ± 0.65 | 28.20 ± 0.56 | 27.99 ± 0.53 | 28.92* ± 1.21 | 31.20 ± 0.91 | 31.48 ± 1.67 | | | | | | |
| 91 – 99 | | | | | | | 20.27 ± 1.47 | 20.29 ± 1.36 | 20.72 ± 1.02 | 20.57 ± 0.99 | 21.59 ± 1.57 | 21.56 ± 0.46 |
| 99 – 106 | 29.97 ± 0.97 | 30.85 ± 1.15 | 30.22 ± 0.84 | 30.09 ± 1.33 | 31.22 ± 0.77 | 31.17 ± 0.70 | 21.22 ± 0.77 | 21.22 ± 0.62 | 20.99 ± 0.44 | 20.72 ± 0.78 | 21.07 ± 0.92 | 20.65 ± 0.74 |
| 106 – 113 | 30.11 ± 0.96 | 31.05 ± 1.54 | 30.74 ± 1.08 | 30.89 ± 1.22 | 30.91 ± 0.85 | 30.89 ± 1.33 | 21.77 ± 1.20 | 21.69 ± 1.11 | 21.74 ± 1.14 | 20.99 ± 1.14 | 21.90 ± 1.99 | 24.22* ± 2.44 |
| 113 – 120 | 31.02 ± 2.18 | 31.45 ± 1.23 | 31.37 ± 1.71 | 31.97 ± 1.78 | 32.93 ± 0.98 | 31.97 ± 1.29 | 22.32 ± 1.11 | 21.68 ± 1.54 | 22.12 ± 1.06 | 21.35 ± 1.93 | 20.86 ± 1.47 | 23.35* ± 0.72 |
| 120 – 127 | 31.37 ± 1.06 | 32.68* ± 1.02 | 31.95* ± 1.69 | 32.46* ± 1.18 | 31.89 ± 1.03 | 32.87* ± 0.94 | 21.96 ± 0.83 | 22.50 ± 1.38 | 22.56* ± 0.83 | 22.73* ± 1.16 | 22.28 ± 0.87 | 23.70* ± 1.15 |
| 127 – 134 | 31.07 ± 1.61 | 32.24 ± 0.75 | 32.28* ± 1.83 | 32.56* ± 1.15 | 33.08 ± 1.23 | 32.54 ± 0.86 | 22.40 ± 1.13 | 22.47 ± 1.62 | 22.44 ± 0.92 | 22.66 ± 1.02 | 21.57 ± 1.03 | 23.93* ± 1.95 |
| 134 – 141 | 30.45 ± 1.68 | 31.93* ± 0.98 | 30.93 ± 1.37 | 32.40* ± 1.50 | 32.58 ± 0.95 | 31.69 ± 0.51 | 22.58 ± 1.46 | 22.24 ± 1.84 | 22.10 ± 0.83 | 22.72 ± 1.27 | 21.85 ± 2.02 | 23.11 ± 0.35 |
| 141 – 148 | 29.91 ± 1.57 | 31.95* ± 1.26 | 31.28* ± 1.47 | 31.51* ± 1.12 | 32.86 ± 1.37 | 30.38* ± 1.59 | 21.93 ± 1.15 | 22.43 ± 1.17 | 22.36 ± 1.16 | 23.26* ± 1.21 | 21.75 ± 0.75 | 22.62* ± 0.70 |
| 148 – 155 | 30.98 ± 1.68 | 32.37* ± 0.87 | 31.81 ± 1.19 | 32.09* ± 1.47 | 32.46 ± 0.58 | 32.25 ± 1.59 | 22.33 ± 1.26 | 22.78 ± 1.05 | 22.58 ± 0.81 | 22.06 ± 1.56 | 22.18 ± 1.08 | 22.13 ± 1.55 |
| 155 – 162 | 30.89 ± 1.98 | 32.75* ± 1.20 | 31.85 ± 2.01 | 32.66* ± 2.30 | 32.48 ± 1.18 | 32.87 ± 2.59 | 21.37 ± 1.99 | 21.51 ± 1.40 | 21.60 ± 1.53 | 21.87 ± 2.34 | 22.28 ± 2.29 | 22.71 ± 2.41 |
| 162 – 169 | 31.05 ± 2.06 | 32.93* ± 1.35 | 32.36 ± 2.69 | 32.95* ± 2.31 | 32.59 ± 1.45 | 31.38 ± 1.53 | 24.22 ± 1.66 | 23.74 ± 1.60 | 24.96 ± 2.17 | 22.48* ± 1.92 | 24.53 ± 3.36 | 26.26 ± 3.64 |
| 169 – 176 | 31.49 ± 1.61 | 33.23* ± 0.90 | 32.24 ± 1.79 | 32.39 ± 1.46 | 33.28 ± 1.17 | 32.82 ± 0.82 | 23.05 ± 1.85 | 22.96 ± 1.04 | 22.20 ± 1.40 | 22.68 ± 1.57 | 23.26 ± 0.57 | 23.97* ± 1.16 |
| 176 – 180 | 31.52 ± 1.47 | 33.87* ± 2.12 | 33.34* ± 2.31 | 33.81* ± 1.73 | 34.73 ± 1.31 | 33.11* ± 1.29 | 22.75 ± 1.52 | 23.98* ± 1.05 | 23.27 ± 0.95 | 23.13 ± 1.59 | 23.93 ± 1.88 | 23.34 ± 1.98 |
| 180 – 187 | | | | | 33.69 ± 0.41 | 33.90 ± 0.62 | | | | | 24.28 ± 0.63 | 25.78 ± 4.10 |
| 187 – 194 | | | | | 35.38 ± 1.41 | 34.32 ± 2.49 | | | | | 25.53 ± 1.92 | 24.77 ± 1.70 |
| 194 – 201 | | | | | 33.39 ± 1.92 | 33.54 ± 1.32 | | | | | 24.05 ± 2.47 | 25.55 ± 1.76 |
| 201 – 208 | | | | | 34.32 ± 1.16 | 33.73 ± 2.88 | | | | | 24.18 ± 1.80 | 25.71* ± 1.02 |

Values are mean ± SD (rats per group: 20 for G1–G4; 10 for G1R and G4R). Doses in mg/kg/day (in parentheses). *$p < 0.05$ versus the vehicle control group. Recovery groups were compared G4R vs G1R. Food consumption was measured cage-wise in the main and recovery groups; not measured in the TK satellite groups. Intervals around Month 3 differ between sexes (M 85-90 and 90-99; F 85-91 and 91-99) because of the different weighing days.

**Table S15.** Electrocardiogram parameters in male (M) and female (F) Beagle dogs treated orally with BAR502 for 180 days followed by a 28-day recovery period

| | | M | | | | F | | | |
| --- | --- | --- | --- | --- | --- | --- | --- | --- | --- |
| **Parameter** | **Day(s) relative to start date** | **G1/G1R (0)** | **G2 (10)** | **G3 (30)** | **G4/G4R (100)** | **G1/G1R (0)** | **G2 (10)** | **G3 (30)** | **G4/G4R (100)** |
| **Heart rate (beats/min)** | -9 / -9 | 144 ± 18 | 134 ± 18 | 142 ± 19 | 140 ± 15 | 156 ± 17 | 154 ± 9 | 143 ± 13 | 147 ± 7 |
| | 2 / 3 | 139 ± 15 | 137 ± 9 | 126 ± 25 | 144 ± 11 | 135 ± 14 | 140 ± 11 | 141 ± 12 | 153 ± 19 |
| | 89 / 90 | 121 ± 27 | 119 ± 8 | 115 ± 18 | 128 ± 15 | 121 ± 24 | 114 ± 24 | 125 ± 16 | 134 ± 10 |
| | 175 / 176 | 125 ± 28 | 126 ± 20 | 102 ± 12 | 126 ± 11 | 115 ± 23 | 128 ± 18 | 134 ± 13 | 136 ± 12 |
| | 208 / 208 | 140 ± 6[a] | - | - | 129 ± 3[a] | 138 ± 27 [a] | - | - | 147 ± 0[a] |
| **RR interval (seconds)** | -9 / -9 | 0.43 ± 0.07 | 0.46 ± 0.07 | 0.43 ± 0.06 | 0.44 ± 0.05 | 0.39 ± 0.05 | 0.39 ± 0.03 | 0.43 ± 0.04 | 0.41 ± 0.02 |
| | 2 / 3 | 0.45 ± 0.06 | 0.44 ± 0.03 | 0.50 ± 0.12 | 0.42 ± 0.03 | 0.45 ± 0.06 | 0.44 ± 0.04 | 0.44 ± 0.04 | 0.41 ± 0.08 |
| | 89 / 90 | 0.54 ± 0.17 | 0.53 ± 0.05 | 0.55 ± 0.12 | 0.49 ± 0.06 | 0.53 ± 0.12 | 0.56 ± 0.15 | 0.50 ± 0.07 | 0.46 ± 0.04 |
| | 175 / 176 | 0.52 ± 0.15 | 0.50 ± 0.09 | 0.61 ± 0.08 | 0.49 ± 0.04 | 0.55 ± 0.15 | 0.49 ± 0.08 | 0.46 ± 0.05 | 0.45 ± 0.04 |
| | 208 / 208 | 0.44 ± 0.02[a] | - | - | 0.49 ± 0.02 [a] | 0.45 ± 0.09 [a] | - | - | 0.42 ± 0.00[a] |
| **QT interval (seconds)** | -9 / -9 | 0.248 ± 0.037 | 0.260 ± 0.040 | 0.237 ± 0.033 | 0.250 ± 0.026 | 0.219 ± 0.023 | 0.221 ± 0.024 | 0.225 ± 0.014 | 0.248 ± 0.025 |
| | 2 / 3 | 0.237 ± 0.034 | 0.253 ± 0.042 | 0.265 ± 0.037 | 0.242 ± 0.038 | 0.264 ± 0.031 | 0.246 ± 0.020 | 0.231 ± 0.035 | 0.215* ± 0.026 |
| | 89 / 90 | 0.264 ± 0.035 | 0.270 ± 0.033 | 0.250 ± 0.026 | 0.264 ± 0.037 | 0.273 ± 0.037 | 0.265 ± 0.024 | 0.260 ± 0.028 | 0.248 ± 0.019 |
| | 175 / 176 | 0.273 ± 0.031 | 0.259 ± 0.038 | 0.307 ± 0.032 | 0.282 ± 0.014 | 0.267 ± 0.026 | 0.252 ± 0.036 | 0.245 ± 0.022 | 0.229 ± 0.020 |
| | 208 / 208 | 0.231n ± 0.010 | - | - | 0.248n ± 0.004 | 0.236n ± 0.003 | - | - | 0.222n ± 0.012 |
| **QTc, Fridericia (seconds)** | -9 / -9 | 0.299 ± 0.032 | 0.308 ± 0.035 | 0.287 ± 0.032 | 0.299 ± 0.024 | 0.272 ± 0.022 | 0.274 ± 0.022 | 0.276 ± 0.011 | 0.299 ± 0.026 |
| | 2 / 3 | 0.286 ± 0.032 | 0.302 ± 0.040 | 0.310 ± 0.029 | 0.293 ± 0.035 | 0.312 ± 0.034 | 0.295 ± 0.020 | 0.281 ± 0.034 | 0.267 ± 0.021 |
| | 89 / 90 | 0.306 ± 0.031 | 0.313 ± 0.031 | 0.290 ± 0.029 | 0.309 ± 0.033 | 0.315 ± 0.029 | 0.304 ± 0.015 | 0.305 ± 0.025 | 0.296 ± 0.019 |
| | 175 / 176 | 0.316 ± 0.022 | 0.304 ± 0.032 | 0.342 ± 0.030 | 0.328 ± 0.014 | 0.307 ± 0.021 | 0.298 ± 0.033 | 0.293 ± 0.018 | 0.278 ± 0.018 |
| **QTc, Fridericia (seconds)** | 208 / 208 | 0.281 ± 0.008 | - | - | 0.295 ± 0.004 | 0.285 ± 0.005 | - | - | 0.273 ± 0.012 |

Values are mean ± SD. Group size: n = 4 per sex for G2 and G3; n = 6 per sex for the control and 100 mg/kg/day groups during treatment (main plus recovery animals) and n = 2 per sex at Day 208. Doses are in mg/kg/day. ECGs were recorded 1-2 h after dosing (Lead I, II or III); QTc was calculated with Fridericia's formula. [a]Inappropriate for statistics. - = not applicable (no recovery group at this dose). *$p < 0.05$ versus the vehicle control group,

**Table S16**. Body weight and food consumption in male (M) and female (F) Beagle dogs.

| **Parameter** | **Group (mg/kg/day)** | **Significant decrease/increase on days*** | | | |
| --- | --- | --- | --- | --- | --- |
| | | **M** | | **F** | |
| | | **decrease** | **increase** | **decrease** | **increase** |
| **Food consumption (day)**** | G2 (10) | | | 26, 42, 73, 94, 1 | 112, 152 |
| | G3 (30) | 1, 109, 151 | | 9, 14, 16, 18, 23, 25, 26, 41, 42, 43, 72, 73 | |
| | G4/G4R (100) | 1 | 56, 88 | 1, 26, 41, 42, 43, 59, 73, 85, 106, 107 | |
| **Body weight gain (weekly interval, days)***** | G2 (10) | 169-176 | | - | |
| | G3 (30) | 85-92, 92-99, 120-127, 169-176 | | 120-127, 148-155 | |
| | G4/G4R (100) | 99-106, 120-127, 169-176 | | 120-127, 148-155 | |

*$p < 0.05$ versus the vehicle control group. **These decrease/increase in food consumption are considered as incidental and not test item-related finding as they were no associated decrease in body weights; the food consumption was comparable to control group during the recovery period. ***The statistically significant decrease in the body weight gain observed were considered as incidental changes as it was only on single occasion.

**Table S17.** Terminal fasting body weight and kidney and liver weights in male and female Wistar rats treated orally with BAR502 for 180 days (Days 181/182) and in the recovery groups (Day 209).

| | **M** | | | | | | **F** | | | | | |
|---|---|---|---|---|---|---|---|---|---|---|---|---|
| **Parameter** | **G1 (0)** | **G2 (25)** | **G3 (50)** | **G4 (100)** | **G1R (0)** | **G4R (100)** | **G1 (0)** | **G2 (25)** | **G3 (50)** | **G4 (100)** | **G1R (0)** | **G4R (100)** |
| **Terminal body weight (g)** | 614.9 ± 59.0 | 610.1 ± 48.3 | 612.4 ± 55.9 | 624.6 ± 62.1 | 655.9 ± 90.8 | 597.7 ± 48.6 | 346.8 ± 38.8 | 345.2 ± 35.3 | 339.6 ± 28.7 | 337.5 ± 34.8 | 343.5 ± 41.4 | 366.7 ± 35.0 |
| **Kidneys (g)** | 3.28 ± 0.23 | 3.33 ± 0.18 | 3.35 ± 0.27 | 3.27 ± 0.27 | 3.65 ± 0.22 | 3.57 ± 0.29 | 1.96 ± 0.22 | 2.07 ± 0.18 | 2.09 ± 0.14 | 2.06 ± 0.15 | 1.99 ± 0.19 | 2.38 ± 0.22 |
| **Kidneys (% of body weight)** | 0.536 ± 0.045 | 0.549 ± 0.041 | 0.548 ± 0.041 | 0.527 ± 0.040 | 0.563 ± 0.055 | 0.599 ± 0.038 | 0.566 ± 0.042 | 0.601 ± 0.050 | 0.618 ± 0.052 | 0.615 ± 0.046 | 0.582 ± 0.060 | 0.654 ± 0.075 |
| **Liver (g)** | 14.82 ± 1.54 | 15.38 ± 1.87 | 15.62 ± 2.09 | 16.34 ± 1.90 | 16.30 ± 2.60 | 16.38 ± 2.16 | 9.19 ± 1.15 | 9.57 ± 1.25 | 10.09 ± 1.35 | 10.54 ± 1.73 | 9.73 ± 0.94 | 11.13 ± 2.28 |
| **Liver (% of body weight)** | 2.41 ± 0.16 | 2.52 ± 0.20 | 2.55 ± 0.25 | 2.63 ± 0.30 | 2.48 ± 0.16 | 2.74 ± 0.21 | 2.66 ± 0.30 | 2.77 ± 0.22 | 2.98 ± 0.45 | 3.13 ± 0.45 | 2.85 ± 0.26 | 3.02 ± 0.47 |
| **No. of rats** | 20 | 20 | 20 | 20 | 10 | 10 | 20 | 20 | 20 | 20 | 10 | 10 |

Values are mean ± SD. Doses in mg/kg/day (in parentheses). G1R and G4R are the vehicle control and 100 mg/kg/day groups after a 28-day treatment-free recovery. Relative weights are expressed as percentage of terminal fasting body weight. Means and SD were calculated from the individual animal data of study G20684; statistical comparisons are described in the main text (higher absolute and relative liver weight in females at ≥ 50 mg/kg/day, and higher kidney weight in G4R females).

**Table S18.** Terminal fasting body weight and kidney and liver weights in male and female Beagle dogs treated orally with BAR502 for 180 days (Days 181/182) and in the recovery groups (Day 209).

| Parameter | M | | | | | | F | | | | | |
|---|---|---|---|---|---|---|---|---|---|---|---|---|
| | **G1 (0)** | **G2 (10)** | **G3 (30)** | **G4 (100)** | **G1R (0)** | **G4R (100)** | **G1 (0)** | **G2 (10)** | **G3 (30)** | **G4 (100)** | **G1R (0)** | **G4R (100)** |
| **Terminal body weight (kg)** | 11.073 ± 1.890 | 11.378 ± 1.923 | 10.265 ± 0.730 | 10.434 ± 0.474 | 12.955 ± 0.255 | 11.840 ± 1.732 | 8.721 ± 1.094 | 9.669 ± 1.281 | 8.923 ± 1.582 | 9.243 ± 1.110 | 10.898 ± 3.058 | 10.428 ± 0.484 |
| **Kidneys (g)** | 41.297 ± 6.049 | 48.658 ± 5.658 | 46.136 ± 4.122 | 45.319 ± 4.478 | 47.210 ± 0.329 | 44.028 ± 1.929 | 36.251 ± 3.316 | 41.782 ± 7.052 | 34.705 ± 0.737 | 36.439 ± 3.049 | 35.732 ± 3.234 | 37.962 ± 4.472 |
| **Kidneys (% of body weight)** | 0.374 ± 0.018 | 0.432* ± 0.046 | 0.449* ± 0.011 | 0.435* ± 0.047 | 0.364 ± 0.005 | 0.375 ± 0.039 | 0.422 ± 0.080 | 0.431 ± 0.017 | 0.399 ± 0.077 | 0.396 ± 0.028 | 0.337 ± 0.065 | 0.363 ± 0.026 |
| **Liver with gall bladder (g)** | 370.527 ± 50.925 | 389.179 ± 26.599 | 399.144 ± 39.612 | 369.329 ± 15.759 | 364.136 ± 27.509 | 383.468 ± 40.154 | 331.408 ± 59.593 | 364.026 ± 60.456 | 322.017 ± 36.720 | 304.953 ± 31.927 | 294.611 ± 34.640 | 323.845 ± 56.877 |
| **Liver with gall bladder (% of body weight)** | 3.411 ± 0.658 | 3.485 ± 0.579 | 3.883 ± 0.131 | 3.542 ± 0.129 | 2.809 ± 0.157 | 3.249 ± 0.136 | 3.835 ± 0.824 | 3.757 ± 0.263 | 3.657 ± 0.409 | 3.309 ± 0.185 | 2.768 ± 0.459 | 3.096 ± 0.402 |
| **No. of dogs** | 4 | 4 | 4 | 4 | 2 | 2 | 4 | 4 | 4 | 4 | 2 | 2 |

Values are mean ± SD. Doses in mg/kg/day (in parentheses). G1R and G4R are the vehicle control and 100 mg/kg/day recovery groups (Day 209; $n = 2$ per sex, not tested statistically). Relative weights are expressed as percentage of terminal fasting body weight. *$p < 0.05$ versus the vehicle control group. Higher relative kidney weight in treated males was considered not toxicologically significant, as it was not associated with any microscopic change. Data from study G20685.

#### Methodological Notes

• **Wistar Rats (Study No. G20684)**: Doses of 0 (Vehicle Control), 25 (Low), 50 (Mid), and 100 (High) mg/kg/day BAR502 administered once daily by oral gavage (10 mL/kg volume). Recovery groups (Control & High dose) were observed for 28 days post-treatment.

• **Beagle Dogs (Study No. G20685)**: Doses of 0 (Vehicle Control), 10 (Low), 30 (Mid), and 100 (High) mg/kg/day BAR502 administered once daily by oral gavage (5 mL/kg volume). Recovery groups (Control & High dose) were observed for 28 days post-treatment
